# When Does a Structural Switch Become Memory? Kinetic Assessment of Molecular Hysteresis and a Proposal for Bidirectional Measurements to Test Biological Function

**DOI:** 10.64898/2026.12.06.771781

**Authors:** Mitsuru Sano

**Author notes:** Correspondence: Mitsuru Sano.

## Abstract

Molecular hysteresis can reveal a structural response to a previous input, but when does that response serve as memory? Equilibrium measurements and one-way time courses can miss differences between two histories at the same present input. We propose bidirectional measurements that track both conformation and function. For a sweep, Λ compares the time spent crossing a response width with the structural relaxation time. A separate holding interval tests whether the resulting population difference survives until readout. In cytochrome c, four experimental sweep intervals gave a mean threshold ratio of 0.419 ± 0.065. At a positive peak-prominence criterion (P > 0), four-mutant simulations gave 0.711 ± 0.129 and a single-rate scan in the triple mutant gave 0.571 ± 0.016 (search tolerance 0.002). The discrepancy limits quantitative prediction. In the KaiABC model, a pure delay can mimic a fold-switching loop. TauD illustrates how pulse history affects an electrochemical readout, and Hsp33 suggests a test linking structural relaxation to chaperone activity. We propose testing whether selectively changing structural retention alters function. The available cases motivate this test but leave physiological memory unproven.

## 1. When does a difference between forward and reverse responses matter?

Hysteresis is a phenomenon in which the response to the same input value differs between the forward and reverse paths by which that value is reached. Establishing its existence therefore requires changing the input in both directions and comparing the responses under identical conditions. In biomolecular studies, equilibrium values and unidirectional responses are often the principal focus; forward–reverse differences may consequently be treated as incomplete equilibration or measurement problems. This is reasonable when the objective is to determine an equilibrium quantity, but when kinetic history dependence is the question, the difference itself becomes the object of investigation. For TauD, a direction-dependent difference in half-wave potentials has been reported in bidirectional measurements incorporating a reference potential. For Hsp33, the relationship between slow conformational responses and chaperone function has been investigated, but the corresponding cyclic forward–reverse loop has not yet been measured. This article discusses, in order, (i) the conditions under which conformational transitions and input timescales compete, (ii) observables of history-dependent differences, (iii) the extent of support provided by published experiments and models, and (iv) the bidirectional measurements required to test biological function. We use functional memory to mean that two preparation histories leave distinguishable structural populations at the same present input for a specified interval, and that this difference affects a subsequent functional readout. A loop is a reason to test these conditions. It does not establish them on its own.

### 1.1 Dynamic hysteresis and structural relaxation

The conformational state of a molecule changes in response to an externally applied input. Because conformational transitions require finite time, however, a molecule does not necessarily move immediately to its new equilibrium state when the input changes. This delay can result in different conformational states at the same present input depending on the preceding input history. We regard this history dependence as a fundamental characteristic of molecular hysteresis. In the square schemes principally considered here, an input-dependent chemical state (for example, a redox, protonation, or ligand-binding state) is coupled to discrete conformational states that interconvert comparatively slowly. A change in the former alters the relative stability of the latter; this is the starting point for considering conformational selection and history dependence. The external input X may itself be continuous, as in electrode potential or pH. The square scheme cannot, however, be applied unchanged to a system for which there is no experimental or mechanistic basis for introducing an independent, slowly relaxing conformational degree of freedom. Let p be the occupancy of conformation B in a reversible A ⇌ B system at input X. The following forms of the kinetic equation are equivalent.

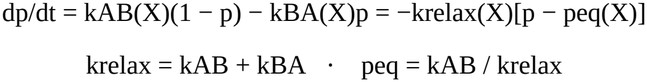

This representation separates thermodynamic and kinetic factors. The equilibrium occupancy peq(X) describes the equilibrium conformational distribution under the input, whereas krelax(X) describes the rate of approach to that distribution. The two can vary independently. In TauD, replacing Asp101 with Gln alters the relationship between chemical titration and pulse measurements [30]. Section 5.1(iv) compares the two protocols. Neither directional potential difference directly measures a conformational rate.

### 1.2 Stability reversal in a conformational-selection mechanism

Finite relaxation can produce dynamic hysteresis whenever equilibrium occupancy varies with the input, even if the same conformation remains preferred throughout. Section 6 gives a single-relaxation example without bistability. The more specific mechanism considered here involves a change in the preferred conformation. Consider a molecule with conformational states A and B under external input X. The symbol X is used to avoid confusion with entropy and because S is used below for a phosphorylation state of KaiC. Define the standard Gibbs free-energy difference at input X as

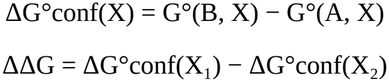

Opposite preferences at the two endpoints require ΔG°conf(X₁) ΔG°conf(X₂) < 0. A nonzero ΔΔG alone does not guarantee reversal. For example, even if ΔΔG/RT = 10, if the endpoint values of ΔG°conf are +15RT and +5RT, the same conformation is stable at both endpoints. The sign condition, not the magnitude of ΔΔG, determines reversal. We maintain this distinction throughout and do not treat reversal as established where it has not been verified. For a redox square scheme (Figure 1), choose X₁ as the reduced state and X₂ as the oxidized state. With standard reduction potentials for A and B, cycle closure gives ΔΔG = nF(E° A − E°B). The difference in standard redox potentials for the conformations can therefore quantify the change in relative stability caused by the input. In the original dinuclear ruthenium complex, the OS conformation is more stable by 36 kJ/mol in the trivalent state and SO is more stable by 55 kJ/mol in the divalent state; the sign reverses, yielding |ΔΔG| = 91 kJ/mol [1,2]. Reversal of the stability ordering favors different conformations at the two endpoints. Yet even when stability reverses, little conspicuous history dependence remains if conformational conversion tracks the input sufficiently rapidly. Conversely, if conversion is extremely slow, the conformational state remains almost fixed during input variation. Whether history dependence is observed in that case also depends on the waveform and reference conditions (Section 2.1). Thermodynamic conformational selection must therefore be distinguished from kinetic competition between timescales.

**Figure 1.**
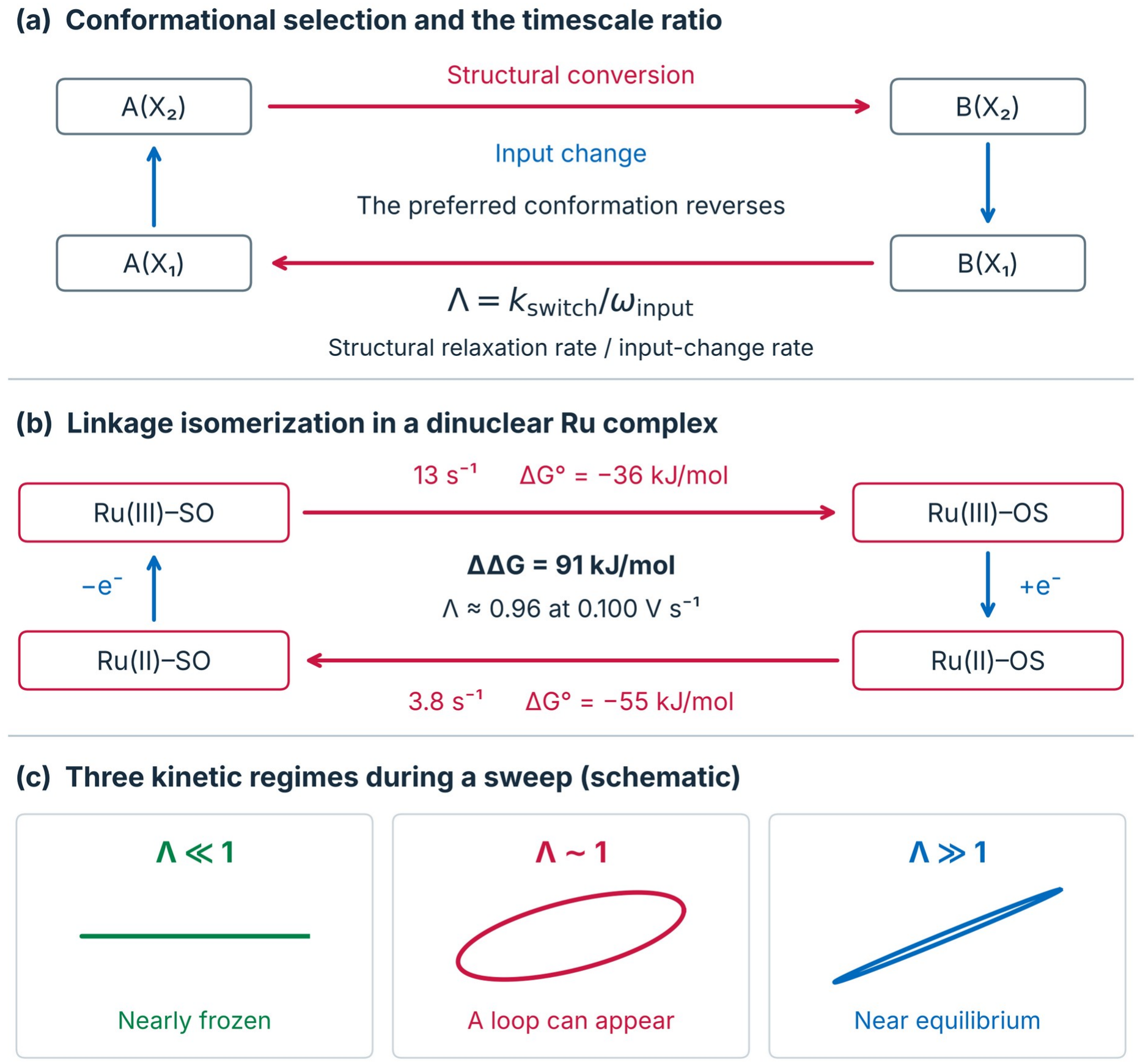
Conformational selection under a changing input. In (a) and (b) the four arrows trace one complete cycle: a blue arrow changes the input, the red arrow that follows shows the favored direction of structural conversion at the new input, and the second blue arrow reverses the input. (a) Conformations A and B at inputs X₂ and X₁. (b) Dominant paths for A = SO and B = OS, with X₂ oxidized and X₁ reduced [1,2]. ΔG° refers to each arrow as drawn. The stability shift is 91 kJ/mol. (c) Schematic response (vertical) versus input (horizontal). Λ near unity is neither necessary nor sufficient for hysteresis. The specified triangular sweep reaches its largest area at Λ ≈ 0.26 (Section 6.4).

**Figure 2.**
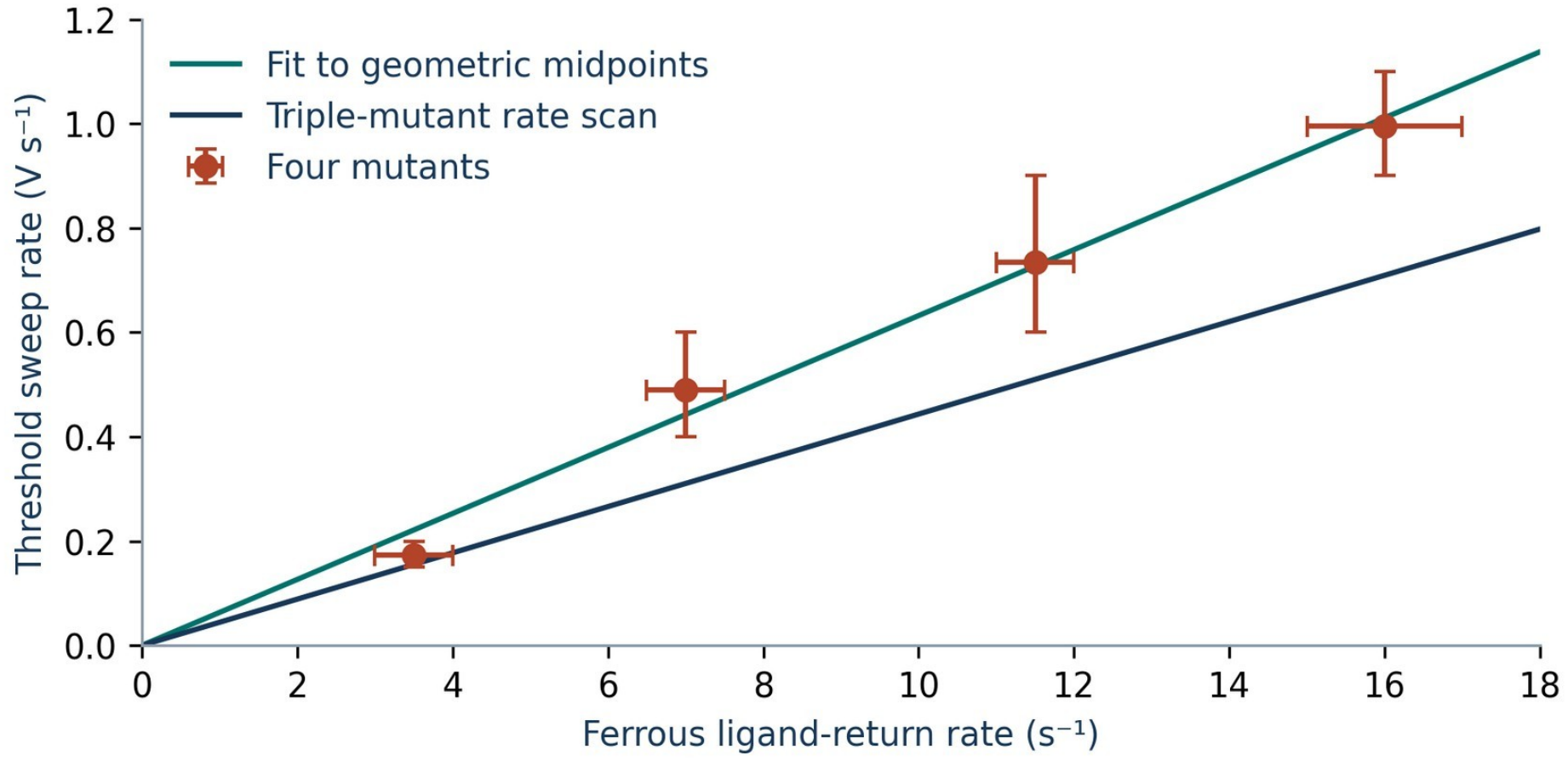
Ligand-return rates and sweep thresholds. Vertical bars show the reported sweep brackets and horizontal bars show rate uncertainties. Geometric midpoints give an origin-constrained slope of 0.0632 V and centered R² = 0.9867. The second line is the triple-mutant rate-scan relation, 1.75 k bII RT/F.

### 1.3 Earlier work and open questions

The idea that slow conformational transitions regulate molecular function has a long history in enzymology. In 1970, Frieden termed enzymes that respond slowly to changes in ligand concentration “hysteretic enzymes” and discussed their slowness relative to the timescales of catalysis and metabolic pathways [22]. In 1972, Ainslie, Shill, and Neet analyzed kinetically the conditions under which slow enzyme conformational transitions generate apparent cooperativity [23]. These studies established the importance of rates relative to other processes rather than absolute conformational rates. In enzyme systems coupling substrate binding, conformational conversion, and catalysis, however, several rate constants control cooperativity, and a single rate ratio generally cannot describe the behavior. The model of Ainslie and colleagues contains 16 rate constants and requires both binding and isomerization steps to be in steady state for cooperativity. Their examination of multiple combinations of rate constants also showed dependence on changes in particular rates [23]. Such multistep reactions therefore illustrate the limits of a description based on a single ratio. History dependence arising from slow relaxation must also be conceptually distinguished from molecular hysteresis accompanied by input-induced reversal of conformational stability. The former can produce transient history dependence through delayed equilibration; the latter additionally involves a change in the conformation selected by the input. A closed loop between periodic input and output alone is insufficient to distinguish the two, because simple relaxation delay can also produce phase lag and a loop. Demonstrating memory in molecular structure requires separate measurement of history-dependent conformational states at identical inputs and of their effects on functional output. In electrochemistry, Nicholson and Shain showed in 1964 how to form dimensionless ratios between potential sweep rate and chemical reaction rate [6]. Their work provides a foundation for quantifying kinetic competition under swept inputs. Extending the idea to biomolecules driven by inputs other than electrode potential requires a characteristic timescale for each input. In my 2001 review [5], I identified input-induced reversal of conformational stability and slow conformational conversion as important for molecular hysteresis, and proposed potential, pH, ion concentration, and light as external perturbations. The final section of that review predicted molecular hysteresis in metalloproteins, particularly cytochrome c coupling redox state to conformational change, and possibly in enzyme modifications such as phosphorylation. Cytochrome c and KaiB considered here correspond to these predictions. TauD and Hsp33 in Section 5 are also relevant as systems coupling redox state to conformational response. Nevertheless, Hsp33 has not been shown to exhibit a hysteresis loop under periodic input and is distinguished from demonstrated cases. In 2001, no quantitative criterion had been given for what slow conversion is slow relative to, or for the relative rate at which history dependence becomes pronounced. The present work defines timescales for specific input protocols and compares molecular systems under a common question. We therefore ask which timescales compete, what each measurement resolves and how an observed difference can be tested for functional consequences.

### 1.4 The cyanobacterial clock as a test system

We select the cyanobacterial circadian clock as a biological test system for two reasons. First, it relates to enzyme modifications such as phosphorylation predicted in 2001 and permits quantitative comparison of conformational and input timescales using the KaiC phosphorylation cycle. The phosphorylation state of KaiC changes with a period of approximately 24 hours and is treated here as a model input variable for KaiB. It is not, however, an independently imposed external input. When KaiB changes its fold and sequesters KaiA, the rate of KaiC phosphorylation changes; KaiABC is therefore a closed feedback system. The Λ defined in Section 2.1 must in this case be interpreted as an effective rate ratio depending on the dynamics of the entire system, evaluated with the oscillation period determined by KaiABC feedback. We return to the question of independence in Section 4. Second, temperature compensation is an unresolved question directly relevant to the framework. Circadian periods change little with temperature, yet a unified molecular explanation remains unresolved [20]. The CI ATPase activity of KaiC has been shown to determine the period and to be temperature compensated, but why ATPase activity is compensated remains unexplained [21]. The contribution of KaiB has only recently begun to be suggested. A 2025 review includes a section on a potential role for KaiB in the overall mechanism of temperature compensation, but advances only a possibility based on cold denaturation [20], not an established mechanism.

## 2. Operational definitions and computational methods

We analyzed published measurements and kinetic models. No new experiments were performed.

### 2.1 Input protocols and observables

Throughout the numerical analyses, R is the gas constant, F is the Faraday constant, T is absolute temperature in thermodynamic expressions and a period in temporal ratios, E is electrode potential, and v is the potential sweep rate. The KaiC phosphorylation states are denoted U (unphosphorylated), T (Thr432-phosphorylated), D (doubly phosphorylated), and S (Ser431-phosphorylated), with concentrations CU, CT, CD, and CS.

#### Continuous sweeps

For a characteristic response width Xc > 0 and local sweep rate v = |dX/dt| > 0, define Λsweep(X) = krelax(X)Xc/v. This definition does not apply during intervals when the input is held constant. For triangular sweeps, the amplitude, turning points, sweep direction, and convergence to periodic steady state must be specified. Λsweep ≈ 1 indicates competing timescales; it is neither necessary nor sufficient for hysteresis and is not a general condition for maximum loop area. For a one-electron potential sweep, Xc = RT/F. For a one-proton pH response, Xc = 1/ln 10 ≈ 0.4343 pH units. For the Ru example in Figure 1, the representative rate is 3.8 s⁻¹ on the Ru(II) branch. At 294 K and 0.100 V s⁻¹ this gives Λ ≈ 0.96. The 13 s⁻¹ conversion occurs on the Ru(III) branch. Adding the two rates would mix different oxidation states. In Figure 1, Λ = k switch/ωinput. For a continuous sweep, ωinput ≡ |dX/dt|/Xc. With kswitch equal to the local relaxation rate, Λ is then Λsweep.

#### Externally periodic inputs

With angular frequency ω = 2π/Tinput, define Λperiodic = krelax/ω. Waveform, amplitude, and observation phase are also required. Numerical values of Λsweep and Λperiodic should not be directly compared. The period of the autonomous KaiABC oscillator is a self-consistently generated internal timescale, not an imposed input period.

#### Pulse inputs

Distinguish the holding time ta at applied state Xa from the holding time tr at reference state Xr. Define Θa = krelax(Xa)ta and Θr = krelax(Xr)tr. Different rate constants must be used if relaxation differs between applied and reference states. For TauD, Θa ≈ 0.27 is estimated from the experimental conditions; Θr cannot be assigned an experimental value because the reference holding time is not established in the original report.

#### Initialization

Independent preparation of the equilibrium reference distribution before each Xa measurement differs from a continuous pulse train that carries the previous terminal state into the next reference interval. For the latter, convergence to a periodic steady state must be assessed. Setting tr = ta does not by itself guarantee reinitialization at reference equilibrium in the short-pulse limit.

#### Observables

Terminal occupancy p(ta), the full-pulse average ta⁻¹∫p(t)dt, an average over the final fraction f of a pulse, and measured current or absorbance are distinct observables. Their relationship to the state occupancy must be specified by an observation model. The integrated difference between two pulse sequences, the half-wave-potential difference ΔE1/2, and the area enclosed by a continuous forward–reverse sweep are not interchangeable. The normalization, integration range, sign convention, and reference sequence must be reported. We distinguish three levels of evidence: measured responses, model reproductions calibrated to measured responses, and predictions from models. A history-dependent signal does not alone identify an independent intramolecular isomerization mechanism or establish physiological memory.

### 2.2 Cyclic voltammetry of cytochrome c

The square scheme couples diffusion and electron transfer to ligand exchange. Ferric conformational rates were 8.4 ± 1.9 s⁻¹ for K79G, 4.1 ± 0.4 s⁻¹ for T78V/K79G and 2.0 ± 0.1 s⁻¹ for T49V/K79G [3,4].

The corresponding forward rate in the triple mutant was at least 300 s⁻¹. The slower ferrous return from Lys to Met80 ligation supplies the representative rate kbII (3.5–16 s⁻¹).

#### Numerical method

A one-dimensional explicit finite-difference method was used, with diffusion followed by analytical relaxation of homogeneous reactions at each time step. Butler–Volmer boundary conditions with transfer coefficient α = 0.5 were imposed at the electrode. The diffusion domain was 6√(D ttot), and the stability condition DΔt/Δx² < 0.5 was checked. Potential was swept from +0.45 to −0.35 V for two cycles. For T49V/T78V/K79G, Figure S10B of Reik et al. [4] supplied EH = +200 mV, EL = −140 mV, kbIII = 0.113 s⁻¹, kbII = 16 s⁻¹, k⁰ = 0.025 cm s⁻¹ and D = 8.0 × 10⁻⁷ cm² s⁻¹. At 135 µM protein and 294 K, RT = 2.444 kJ mol⁻¹ and RT/F = 25.33 mV. Other mutant parameters came from [3,4].

#### Grid convergence

The reference calculation used 600 spatial points and 60,000 time steps. Increasing the temporal resolution eightfold and the spatial resolution threefold from the coarsest grid changed Λth by 0.6%. Calculations reported here generally used 600–800 spatial points and 60,000–120,000 time steps.

#### Threshold and peak detection

The threshold sweep rate vth was defined as the lowest sweep rate at which an anodic peak near EL was detected on the return scan of the second cycle. Peaks were identified using scipy.signal.find_peaks in the window EL − 0.12 V to EL + 0.14 V, without smoothing or minimum peak-spacing constraints. The maximum peak prominence was normalized by the maximum absolute cathodic current over the entire sweep, defining P. A logarithmic bisection search over 0.02–60 V s⁻¹ with 12–14 iterations determined the lowest sweep rate exceeding the specified detection criterion.

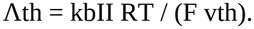

P is a normalized peak prominence. Its cutoff determines which features count as peaks. The separate parameter tol controls termination of the numerical search for the threshold. For each experimental bracket [vlow, vhigh], we estimate vth by its geometric midpoint. We fit vth = a kbII through the origin, using the centered total sum of squares for R². This choice tests proportionality within the assumed scheme.

### 2.3 Potential separation and threshold sensitivity

To separate kinetic scaling from thermodynamic effects, the redox-potential separation was varied while other parameters were held fixed. The corresponding free-energy difference was calculated as the energy scale nFΔE for n = 1. These values describe the separation of two electrochemically observed redox couples. They must not automatically be interpreted as an independently measured Met/Lys conformational free-energy difference, particularly because the high-potential species in the triple mutant was assigned an H₂O ligand [4]. The sensitivity of the peak-detection threshold to thermodynamic parameters and to the chosen prominence criterion was evaluated independently. Agreement with the observed thresholds was not assumed to validate the full reaction mechanism.

### 2.4 KaiABC model with KaiB fold switching

#### Model structure

The KaiC phosphorylation cycle was represented by U → T → D → S → U, following the model framework of Rust et al. [7]. A fold-switching module for KaiB was added. The principal new variables are x, q, and Bfs: x is the fraction of S-state KaiC bound to KaiB before the sequestering step; q is the corresponding sequestering state; and Bfs is the free fs-KaiB concentration. The ground-state (gs) and fold-switched (fs) forms interconvert with separate rates in free and KaiC-bound conditions.

KaiB fold switching, temperature-dependent exchange, KaiB–KaiC disassembly and period modulation by KidA motivate the kinetic comparisons [8–12]. The free-protein kinetics draw on work with Rhodobacter sphaeroides KaiB [8]. Applying these rates to a cyanobacterial clock is a modeling assumption. We use CS as a concentration so that the bound and free pools have the same units. The bypass term describes direct binding of free fs-KaiB.

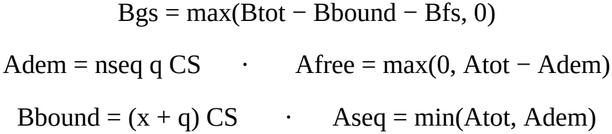

The available fraction is u = max(1 − x − q, 0). The bypass flux is b = fbyp kon Bfs u. Changes in the S-state population contribute an effective dilution rate δ = (k US CU + kDS CD)/max(CS, 10⁻⁶). Superscripts F and B designate free and bound KaiB. The product b C_S gives the rate of direct binding per unit volume.

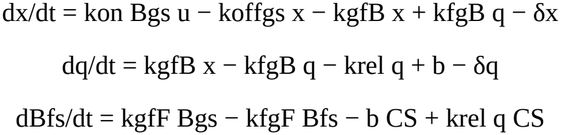

When KaiC leaves the S state, the model returns its bound KaiB to the free gs pool. This is a simplifying assumption. While the lower bound on Bgs is inactive, conservation follows from its algebraic definition. The reported mass-balance error of 4.4 × 10⁻¹⁶ µM checks numerical precision. Bound KaiB accounted for 7–18% of total KaiB. Compared with an undepleted reservoir at the same parameters, the period, phase lag, loop area and Q₁₀ differed by approximately 1.2%, 1.5%, 0.3% and 2.4%, respectively. These two comparisons predate the one-cycle evaluation convention of Section 2.5 and have not been recomputed under it.

The parameter nseq scales the model demand for KaiA per S-state KaiC unit bearing fs-KaiB. It is an effective coefficient in a monomer approximation. We denote this demand by Adem and reserve Aseq for the amount limited by the available KaiA pool. The minimum in the definition of Aseq is a bookkeeping identity, Atot −

Afree, with no change to the kinetic equations. When demand exceeds supply, free KaiA remains zero even if demand rises further. This distinction matters for interpreting the phase lag. At the Table 1 baseline, the saturation fractions at 25, 30 and 35 °C are 59.3%, 58.5% and 57.5% of one complete cycle, respectively (Table S1). At 30 °C the minimum of Atot − Adem before truncation is −1.038 µM, corresponding to a peak demand of approximately 1.74 times the total pool. The lower bound on free gs-KaiB remained inactive in the reported runs. The bounds on the two pools therefore play different roles.

**Table 1.** KaiABC model parameters and outputs.

| **Parameter** | **Value** | **Status** |
|---|---|---|
| fbyp | 1.30 | Calibrated bypass weight |
| Atot | 1.4008 µM | Calibrated total KaiA |
| nseq | 8 | Calibrated effective sequestration coefficient |
| Free KaiB relaxation | 2.24 h<sup>−1</sup> | Adopted 30 °C rate sum, informed by [8] |
| Bound KaiB relaxation | 0.240 h<sup>−1</sup> | Assumed |
| Tmodel | 24.00 h | Calibrated model period |
| Q10 | 0.9986 | Model output at calibrated point |

### 2.5 Period, phase lag and area

We integrated the KaiABC equations for 800 h with LSODA (relative tolerance 10 ⁻⁹, absolute tolerance 10⁻¹¹), recording every 0.01 h. We measured the period between the final two peaks of total KaiC phosphorylation, refining peak times by local quadratic interpolation. The temperature response is Q₁₀ = T(25 °C)/T(35 °C). We resampled one complete peak-to-peak interval on 20,000 equal subintervals and interpolated threshold crossings to measure the fraction with Adem ≥ Atot. A fixed 100 h window includes a partial cycle and weights some phases more heavily than others. The lag τ is the peak time of demand minus that of bound KaiB, wrapped to within half a cycle. Saturation can produce a plateau in Aseq, so its peak need not be unique. Let X be bound KaiB scaled to [0, 1] over this cycle. We generated a pure-delay control by shifting X periodically by τ and mapping it linearly onto the minimum and maximum of the explicit demand. The instantaneous control uses zero shift. Both are readouts of the same binding trajectory and do not feed back into the oscillator. For each demand D we also evaluated min(Atot, D). We scaled each output separately to [0, 1] after applying any cap and computed | ∮ Y dX| by trapezoidal integration, where Y is that scaled output.

### 2.6 Scope of comparisons across systems

We examine nine molecule–environment combinations. Figure 3 separates ratios with explicit calculation inputs from estimates whose component rates or durations are incomplete. For a chosen duration T, using kT or kT/(2π) changes the numerical ratio by 2π. The convention is part of the comparison.

**Table 2.** Protocol-specific kinetic indices.

| **Protocol** | **Index** | **Required information** |
|---|---|---|
| Continuous sweep | Λ = krelax Xc/v | Range, direction, rate, observable |
| Externally periodic input | krelax/ω | Waveform, amplitude, frequency, periodic steady state |
| Reference pulse | Θa = ka ta, Θr = kr tr | Both holds, preparation and integration window |
| Autonomous KaiABC | Self-consistent Λsc | Internal feedback and bound-state assumptions |

**Figure 3.**
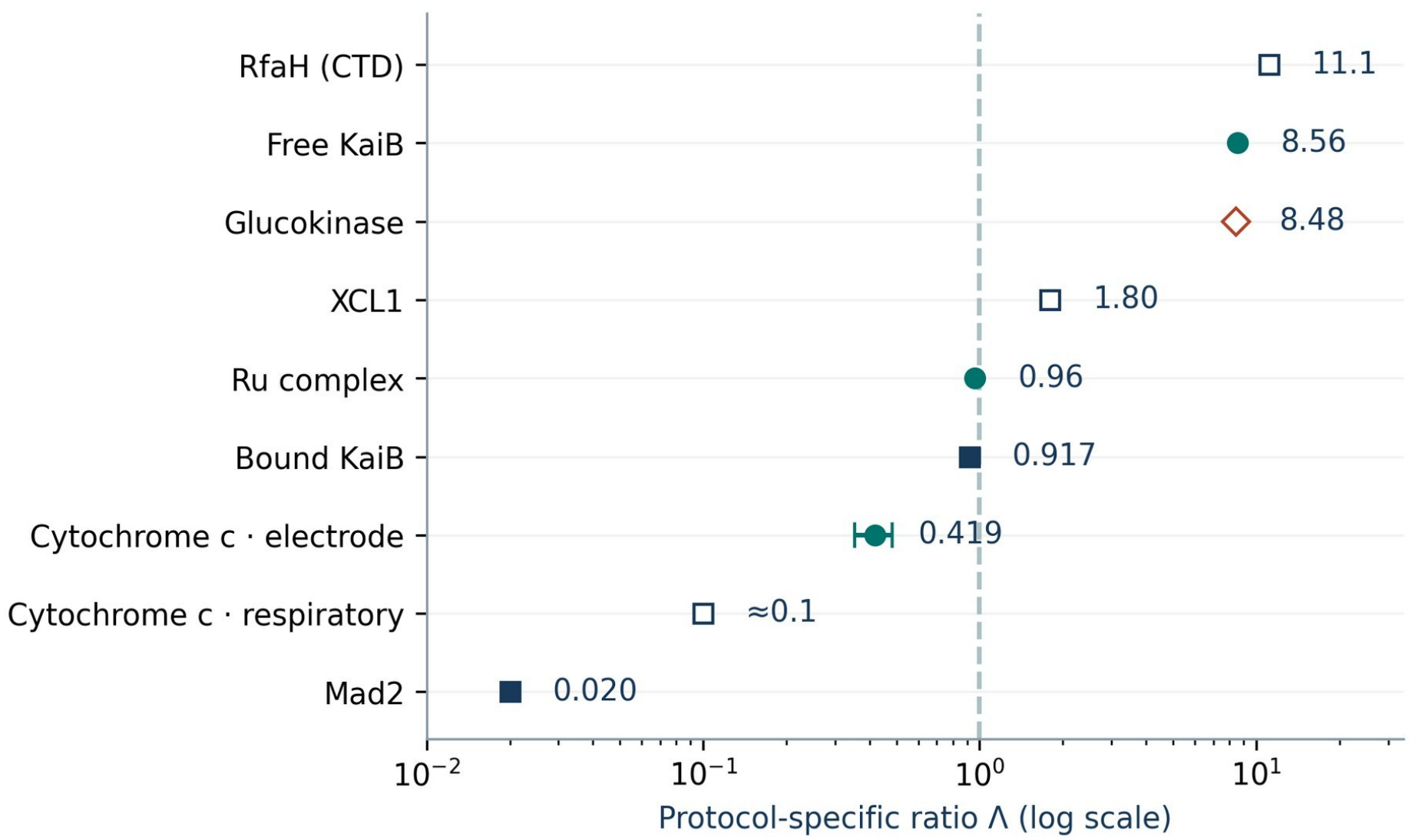
Exploratory comparison of nine timescale ratios. Circles denote sweep or free-exchange estimates, squares involve an assumed rate or timescale, and the diamond uses catalytic turnover. Open symbols reproduce approximate positions from the earlier comparison without independent reconstruction of their component inputs. The dashed line at Λ = 1 marks equal nominal timescales, not a threshold. The horizontal bar is the between-mutant SD. Comparable uncertainty limits are unavailable for the other points. Only the Ru and electrode cytochrome c entries represent bidirectional sweep observations here. Symbol shapes do not encode this distinction.

For thermodynamic comparison, ΔΔG = ΔG°conf(X₁) − ΔG°conf(X₂) was used, with RT at the relevant temperature. A pH-driven equilibrium shift can be represented by 2.303RTΔpKa where appropriate. Such conversions require both endpoints and their sign: a large ΔΔG does not establish a reversal of preferred conformation.

## 3. Sweep thresholds and comparisons across systems

### 3.1 Rate dependence in cytochrome c

When only the dominant ferrous-state conformational rate kbII was varied from 2 to 64 s⁻¹ in the triple-mutant model, the threshold sweep rate was approximately proportional to that rate:

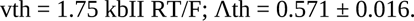

The rate scan used P > 0, 600 spatial points and 60,000 time steps. Tightening the search tolerance from 0.04 to 0.002 changed the summary from 0.571 ± 0.015 to 0.571 ± 0.016. The relative dispersion in the latter scan was 2.8%. This is a within-model sensitivity result. It does not establish a common threshold across mutants.

Here kbII represents the dominant ferrous return step. The general two-state relaxation rate is the sum of b both rates at a fixed input. Table 3 uses RT/F = 25.33 mV at 294 K. Taking all upper or all lower sweep limits gives means of 0.358 or 0.493, respectively. This sensitivity range is distinct from a confidence interval. For cytochrome c, the mean Λth derived from four experimental threshold intervals was 0.419 ± 0.065. Simulating the four mutants with P > 0 gave 0.711 ± 0.129. Varying one rate in the triple mutant with P > 0 and search tolerance tol = 0.002 gave 0.571 ± 0.016. The experimental SD measures between-mutant dispersion. The four brackets constrain the fit but do not establish exact proportionality. Raising the prominence cutoff to 0.005 and 0.01 yielded approximate ratios of 0.461 and 0.393, respectively. The experimental detection rule has no independently established numerical equivalent.

**Table 3.** Reported sweep intervals and derived cytochrome c thresholds [3,4].

| **Mutant** | **kbII (s<sup>−1</sup>)** | **Bracket (V/s)** | **vth (V/s)** | **Λth** |
|---|---|---|---|---|
| K79G | 3.5 ± 0.5 | 0.15–0.20 | 0.173 | 0.512 |
| T49V/K79G | 7.0 ± 0.5 | 0.40–0.60 | 0.490 | 0.362 |
| T78V/K79G | 11.5 ± 0.5 | 0.60–0.90 | 0.735 | 0.396 |
| T49V/T78V/K79G | 16 ± 1 | 0.90–1.10 | 0.995 | 0.407 |

### 3.2 Thermodynamic dependence and comparison with mutant data

The scan fixed EH at +200 mV and kbII at 16 s⁻¹ and varied only EL. The two peaks were unresolved at the tested separations at or below 0.150 V and at or above 0.660 V. The threshold is undefined there. The apparent leveling near Λth = 0.75 is specific to the detection rule.

The potential pairs in mV versus SHE [4] are 262/−145, 197/−141, 275/−140 and 252/−137, respectively. The Lys-ligated potential for K79G was measured at pH 10, whereas the comparison values refer to pH 7.4. The triple-mutant Met potential of +252 mV was calculated. The 389 mV estimate is therefore distinct from the 340 mV separation used in the reference simulation. All four interpolated values exceed the experimental estimates. The mean signed residual is −0.234 and its sample SD is 0.052, compared with a between-mutant SD of 0.065. Using the displayed scan and geometric midpoints gives Pearson r ≈ 0.63 and Spearman ρ = 0.40. With four interval-based estimates, these descriptive associations do not establish quantitative agreement. The energy scale FΔE = 32.8 kJ mol⁻¹ associated with ΔE = 340 mV (13.4RT at 294 K) describes two electrochemically observed redox couples. Reik et al. [4] assign the high-potential species to an H₂O ligand; Met-ligated ferric species were not observed in the triple mutant. It would therefore be incorrect to call this value the measured Met/Lys conformational free-energy difference. In Mad2, a closed/open equilibrium population ratio [14] of approximately 8:1 at 30°C gives an equilibrium free-energy difference of about 5.2 kJ mol⁻¹, but this is not an input-induced ΔΔG. Stability reversal has not been demonstrated for Mad2, and bound-KaiB thermodynamic parameters contain model assumptions. The model systematically overestimates the experimental mean at P > 0. Relative to the interval-based mean, the triple-mutant rate scan is about 36% higher and the four-mutant simulation about 70% higher. Only the latter compares the same four variants. The experimental slope of 0.0632 V exceeds the rate-scan slope of 0.0443 V by about 43%. The four negative residuals in Table 4b indicate a directional discrepancy. They do not identify its cause. Candidate explanations include the detection rule, the pH difference for the K79G potential and the ligand assignment in the triple mutant. The sensitivity to the prominence cutoff in Section 3.1 precludes attributing the bias uniquely to missing reaction steps.

**Table 4a.** Potential-separation scan in the triple-mutant model at 294 K.

| **ΔE (V)** | **FΔE (kJ/mol)** | **FΔE/RT** | **vth (V/s)** | **Λth** |
|---|---|---|---|---|
| 0.220 | 21.2 | 8.67 | 1.724 | 0.235 |
| 0.280 | 27.0 | 11.05 | 0.952 | 0.426 |
| 0.340 | 32.8 | 13.42 | 0.696 | 0.582 |
| 0.400 | 38.6 | 15.79 | 0.595 | 0.681 |
| 0.480 | 46.3 | 18.94 | 0.559 | 0.725 |
| 0.560 | 54.0 | 22.09 | 0.542 | 0.748 |

**Table 4b.** Linear interpolation in Table 4a and comparison with Table 3.

| **Mutant** | **ΔE (mV)** | **Interpolated** | **Observed estimate** | **Obs. − interp.** |
|---|---|---|---|---|
| K79G | 407 | 0.685 | 0.512 | −0.173 |
| T49V/K79G | 338 | 0.577 | 0.362 | −0.215 |
| T78V/K79G | 415 | 0.689 | 0.396 | −0.293 |
| T49V/T78V/K79G | 389 | 0.663 | 0.407 | −0.256 |

### 3.3 Allocation of free-energy differences

Even when the input reverses the relative stability of conformations, the magnitude of ΔΔG does not specify how strongly each endpoint selects a conformation. Endpoint signs and magnitudes of ΔG°conf must be examined separately. A 10RT change can represent endpoint values (+9RT, −1RT) or (+5RT, −5RT), which select the two conformations to very different extents. For an isolated two-state free KaiB pool, the equilibrium fs fraction is kgfF/(kgfF + kfgF). The 30 °C model rates give 0.189/2.241 = 0.0843, or 8.4%. At 20 °C the reported exchange rates of 0.09 and 0.36 h⁻¹ [8] give 0.09/0.45 = 20%. The latter calculation uses the same rates as the experiment and provides no independent validation. The temperature dependence of the conformational landscape [8,10] makes the 20 °C value unsuitable as a check on the 30 °C prediction. Neither fraction determines the bound-state equilibrium or the instantaneous free fraction in the oscillating system.

### 3.4 Nine comparisons across molecular environments

The nine examples pose different questions. Electrode sweeps impose a rate. The clock generates its own period. A comparison with catalytic turnover places structural relaxation on a catalytic timescale. The proximity of two points therefore does not imply a common mechanism or threshold.

#### Calculation basis for **Figure 3**

| **System** | **Rate and comparison scale** | **Basis and limitations** |
|---|---|---|
| Free KaiB | 2.24 h<sup>−1</sup> × 24 h / (2π) ≈ 8.56 | 30 °C model input [8], reference period fixed |
| Ru complex | 3.8 s<sup>−1</sup> × 0.02533 V / (0.100 V s<sup>−1</sup>) ≈ 0.96 | Representative Ru(II) rate [1,2], 294 K |
| Bound KaiB | 0.240 h<sup>−1</sup> × 24 h / (2π) ≈ 0.92 | Assumed rate at 30 °C, Table 1 |
| Cytochrome c | Mean of kbII RT/(F vth) = 0.419 ± 0.065 | Four mutants [3,4], Table 3, mixed pH |
| Mad2 | 3.52 × 10<sup>−5</sup> s<sup>−1</sup> × 3600 s / (2π) ≈ 0.020 | 30 °C rates [14], illustrative 1 h duration |
| RfaH CTD | krelax τ ≈ 11.1 | Illustrative response time |
| XCL1 | krelax τ ≈ 1.80 | Illustrative response time |
| Glucokinase | krelax/kcat ≈ 8.48 | Catalytic reference, no substrate waveform |
| Respiratory cytochrome c | krelax/ωeff ≈ 0.1 | Estimated local redox timescale |

The last four entries are illustrative estimates carried over from the earlier nine-system comparison. The individual rate and time inputs and their uncertainties are incomplete. We exclude these points from quantitative inference. The two cytochrome c entries illustrate why the operating environment matters. They cannot isolate the effect of changing input speed alone.

## 4. Model predictions for the KaiABC oscillator

### 4.1 Free and KaiC-bound KaiB

Using the same 24 h reference, the adopted free rate of 2.24 h⁻¹ gives Λref = 8.56. The assumed bound rate of 0.240 h⁻¹ gives 0.917. This approximately ninefold decrease is conditional on the model. Slow, temperature-compensated dissociation of the KaiB–KaiC complex [9] concerns a different elementary process and cannot determine the reverse fold-switching rate. The bound ratio is close to the Ru sweep estimate, despite the different definitions of input rate.

### 4.2 Calibration and perturbations

We adjusted fbyp, Atot and nseq to 1.30, 1.4008 µM and 8, respectively. Both the 24.00 h period at 30 °C and temperature compensation over 25–35 °C (Q₁₀ = 0.9986) were calibration targets. Two subsequent perturbations were compared qualitatively with published observations without further tuning. KidA stabilizes fold-switched KaiB and shortens the period [11]. To mimic an equilibrium shift, we reduced only the reverse rate of free KaiB, kfgF, to one third of its reference value. The modeled period fell from 24.00 to 15.5 h. A fold-locked KaiB variant disrupts oscillations in vitro [12]. In the model, a tenfold acceleration also eliminated oscillations. Accelerating both directions does not lock a fold, so this comparison concerns the outcome alone. For each sensitivity test we solved T(30 °C) = 24 h for Atot using a bracketed root search on an oscillatory branch. We then held that value fixed at 25 and 35 °C. At nseq = 8, Q₁₀ decreased from 1.0579 to 0.9522 as fbyp increased from 1.00 to 1.60 (Figure 4a, Table S2). At fbyp = 1.30, all five coefficients nseq = 6–10 gave 24 h periods after adjusting Atot from 1.1718 to 1.6119 µM. For nseq = 6, periods of 23.75 and 24.17 h at 1.16 and 1.18 µM bracketed the target. At this coefficient the oscillatory branch ends near 1.72 µM (scan6.csv), so the fit lies well inside a branch that is itself narrower than at larger nseq. Across the five fits, Q₁₀ ranged from 0.9912 to 1.0061 (Figure 4b, Table S3). Period and near-compensation thus constrain nseq weakly over this range. This practical ambiguity does not establish structural nonidentifiability. Saturation offers a possible explanation. At fixed q and CS, free KaiA has zero local sensitivity to nseq while demand strictly exceeds supply. Changing nseq can still move the boundaries of that interval and alter the orbit. Measuring the time course of free KaiA, particularly the onset and release of saturation, would test the explanation.

**Figure 4.**
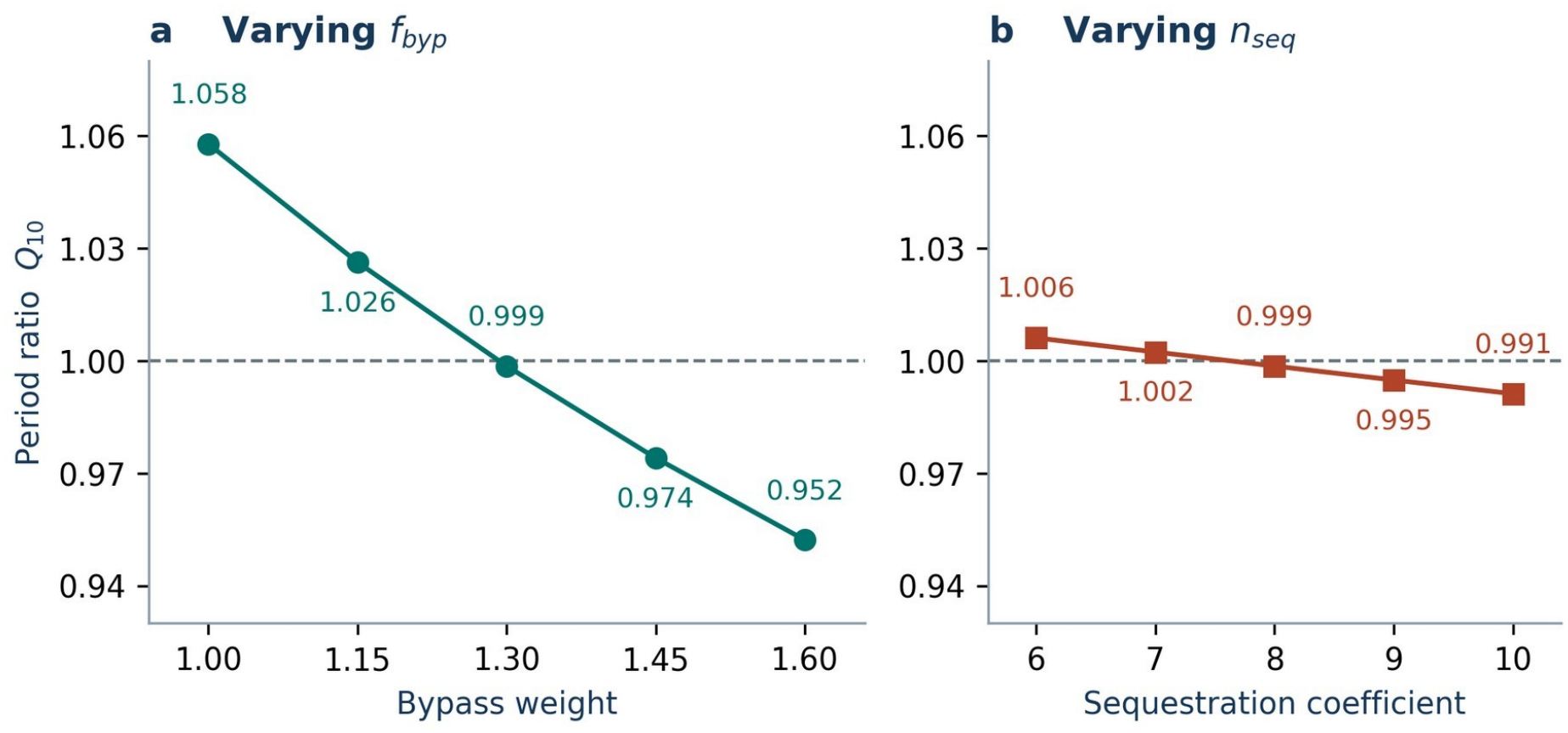
Sensitivity of temperature compensation after readjusting total KaiA to target a 24 h period at 30 °C. (a) Bypass weight at nseq = 8. (b) Effective sequestration coefficient at fbyp = 1.30. Points show the one-cycle results after recalibration in Tables S2 and S3. Lines connect tested settings. The dashed reference is Q₁₀ = 1. The two panels use the same vertical scale.

### 4.3 Rate variation and feedback

For a fixed reference period Tref define Λref = krelax Tref/(2π). For a sustained autonomous oscillation use Λsc = krelax Tmodel/(2π), where Tmodel is evaluated separately at each parameter value. The latter index is undefined when oscillations cease. In an 80-fold scan of conformational rates, Λsc ranged from 0.217 to 1.963, a factor of about 9.05 rather than 80, because the period also shortened. Normalized loop areas ranged from 0.379 to 0.426 and showed no clear monotonic association with Λsc. A single correlation coefficient over this scan depends on the spacing of the sampled multipliers and is therefore not reported. The values in this paragraph predate the one-cycle evaluation convention of Section 2.5 and have not been recomputed under it. Oscillations were lost between multipliers of 8.00 and 8.10, beyond which Λsc could not be defined (kaib/lambda_selfconsistent.py).

### 4.4 Phase lag and mechanism

At 30 °C, KaiAdemand peaked 1.995 h after bound KaiB, about 30° of a 24 h cycle. The normalized loop areas for the explicit switch and the matched delay were 0.4125 and 0.4378 for demand and 0.3267 and 0.3459 for sequestration, respectively (Table S4 and Figure S1). The instantaneous control gave zero to numerical precision. Relative to the corresponding delay area, the explicit area was 5.8% smaller before capping and 5.6% smaller after capping. Applying the same supply limit to both readouts therefore did not increase the separation in loop area. The explicit and delayed demands reached or exceeded the available pool for 58.5% and 51.3% of the cycle, respectively. The difference of 7.1 percentage points (before rounding) depends on matching the demand extrema. An experiment could measure the fraction of a cycle with free KaiA below a prespecified detection limit. Both predictions would then need to be recomputed at that limit. The duration is a candidate observable, not a demonstrated signature of fold switching.

### 4.5 Initial conditions and a prospective rate test

The model analysis reported no persistent phase difference after changing the initial free KaiB distribution. The free relaxation time of 1/2.24 ≈ 0.45 h provides a timescale for the population transient. Phase retention of an autonomous oscillator must be assessed separately. A CypA-like perturbation multiplies both directions of free and bound exchange by 2.5, preserving each intrinsic equilibrium ratio. This differs from changing only the free reverse rate. Under this four-rate assumption the predicted period is 15.7 h and Q₁₀ is 1.14. Acceleration in isolated KaiB [8] does not establish the same response in the bound complex.

## 5. Measured responses and proposed bidirectional tests

### 5.1 TauD and its direction-dependent electrochemical response

John et al. [26] measured direction-dependent redox responses in TauD. We distinguish their experimental observations and mechanistic controls from subsequent four-state calculations.

#### (i) Molecular system

Taurine/2-oxoglutarate dioxygenase (TauD) is a non-heme iron enzyme from Escherichia coli. Here 2OG denotes 2-oxoglutarate (α-ketoglutarate). His99, Asp101 and His255 coordinate the iron center. John et al. [26] studied its redox transitions by normal-pulse spectrovoltammetry (NPSV) with FTIR detection. Conditions were 10.0 °C, 25 mM Tris in D₂O at pD 8.5, 0.5 M KCl and 40-mV potential increments.

#### (ii) Input protocol: alternating pulses, not a continuous sweep

The applied potential was not swept continuously. Instead, a fixed reference potential E r alternated with successive applied potentials Ea,i: Er → Ea,1 → Er → Ea,2 → Er → Ea,3 →.... For reduction, Er = +0.5 V and the applied potential decreased in 40-mV steps; for oxidation, Er = −0.6 V and the applied potential increased in 40-mV steps. The standard applied-pulse duration was 300 s, and the FTIR signal was integrated over the final 120 s. The reference potentials favor oxidized and reduced populations, respectively. Rapid establishment of an electron-transfer state, however, does not establish that the conformational distribution has equilibrated. Slow conformational conversion can carry information from a preceding applied pulse into the next pulse. The direction-dependent signal must therefore be considered in relation to reference-state selection, relaxation during the applied pulse and possible carryover between pulses.

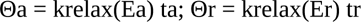

These two dimensionless holding times are distinct from the continuous-sweep index Λ.

#### (iii) Observed hysteresis

**Table 5.** TauD half-wave potentials and maximum directional separation [26].

| **Sample** | **Reduction (mV)** | **Oxidation 1 (mV)** | **Oxidation 2 (mV)** | **Maximum difference (mV)** |
|---|---|---|---|---|
| Fe–TauD | −154 ± 22 | −153 ± 20 | +187 ± 19 | 341 |
| 2OG–Fe–TauD | −127 ± 21 | — | +171 ± 17 | 298 |
| Taurine–2OG–Fe–TauD | −124 ± 16 | −134 ± 48 | +174 ± 48 | 298 |

The original study distinguishes oxidation phases 1 and 2 and reports the maximum observed hysteresis. For Fe–TauD, phase 1 is nearly identical to the reduction value, although the molecular assignments of the phases are not established. The comparison here uses the 298-mV maximum for 2OG–Fe–TauD, whose oxidation response was reported as a single phase. Chemical titration over approximately one hour produced a difference as large as 468 mV in wild-type protein, but that value cannot be directly equated with NPSV hysteresis because the observation windows differ.

#### (iv) Assignment to intramolecular rearrangement

An oxidation–reduction discrepancy may arise from intramolecular change, slow electrode electron transfer, diffusion, mediator kinetics or instrumental response. The original investigators tested these alternatives. In a comparison using the same cell but a mediator mixture without FCN [26], myoglobin reached a half-wave potential of approximately −155 mV within 10 s and remained nearly unchanged to 1,000 s, whereas TauD continued to change. A mediator-limited model (model I) yielded a maximum difference of 213 mV, below the observed 298 mV. Varying ferricyanide (FCN) over 0.1– 2.5 mM favored an intramolecular-isomerization model (model II). Zinc substitution and comparisons with related enzymes provided further controls [26,30]. The ligand variant D101Q illustrates the importance of the readout. Chemical titrations gave separations of up to 497 mV for D101Q and 468 mV for wild-type 2OG–Fe–TauD, whereas the NPSV separation was smaller for D101Q than for wild type [30]. The two protocols sample different stages of redox-linked reorganization. The assignment was therefore not based on the magnitude of the potential difference alone. It relied on explicit competing kinetic mechanisms, their quantitative bounds, mediator dependence and experimental controls.

#### (v) Rate and equilibrium constants

For the calculations below we specify the population ratios explicitly. The reduced-state ratio is denoted Krd to distinguish it from the reported K₂ in [26].

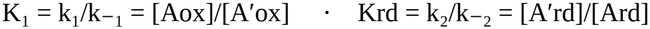

The chemical oxidation experiment constrains the slow rate scale near 9 × 10⁻⁴ s⁻¹ independently of the pulse duration [26]. The model takes k₁ ≈ k₂ at this scale and K₁ = 100. The equal forward rates and reverse rates derived from equilibrium constraints should be distinguished from independently resolved rate measurements.

#### (vi) Timescale comparison

For the stated assignments, K₁ Krd = exp[F(E°A′ − E°A)/(RT)]. At 283.15 K and a separation of 0.310 V, K₁ = 100 implies Krd ≈ 3.29 × 10³. Using F = 96,485.33 C mol⁻¹ and R = 8.31446 J mol⁻¹ K⁻¹ gives the conditional rates below.

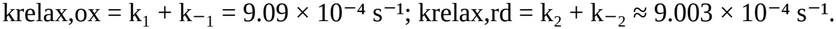

For a 300-s pulse, Θox ≈ 0.273 and Θrd ≈ 0.270, summarized as Θ ≈ 0.27. A single exponential relaxation would reduce its initial deviation by 1 − exp(−0.273) ≈ 24% over this interval. This is only a reference for one relaxation mode: a four-state redox/conformation model has multiple modes, and its occupancies need not all decay by 24%. Similar oxidized- and reduced-state rates also do not establish a potential-independent effective relaxation rate.

#### (vii) Four-state calculation and untested predictions

To calculate an apparent half-wave-potential difference, the model propagated four-state populations under alternating reference and applied potentials, using matrix exponentials for the constant-coefficient kinetic equations during each hold. The simulated observable was the oxidized population averaged over the specified final FTIR integration window. Electron transfer through FCN was represented by a pseudo-first-order rate of 690 s⁻¹; this approximation does not encompass every electron-transfer pathway in the original multiple-mediator system. The original FTIR difference spectrum subtracts the mean of the preceding and following reference spectra from the applied spectrum [26, Eq. 1]. The population average used here is a proxy. Its equivalence to the measured difference depends on the reference response and the mapping from populations to absorbance. For K₁ = 100 and 300-s applied and reference holds, the calculated difference was 297.0 mV, compared with the reported 298 mV. The conformer-specific standard potentials, E 1/2(A) = −130 mV and E1/2(A′) = +180 mV, were parameters inferred by the original authors to account for the observed hysteresis. Consequently, the close agreement is a consistency check, not an independent validation of the molecular mechanism. The 310 mV separation of the two assigned potentials corresponds to F × 0.310 V ≈ 29.9 kJ mol ⁻¹ for one electron. This model energy scale differs from the measured directional separation of 298 mV. It provides neither an independent conformational free energy nor an activation barrier.

**Table 6.**
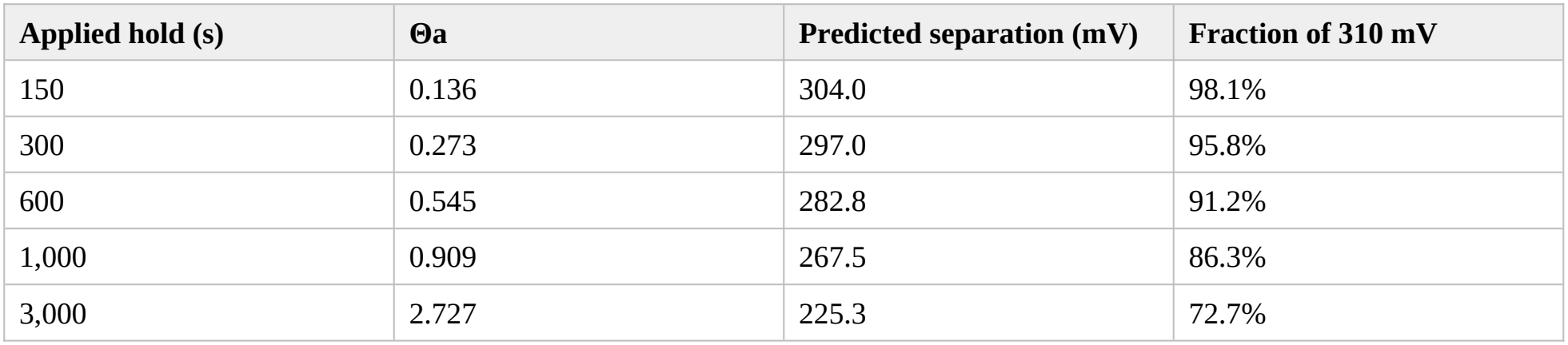
Four-state predictions for TauD at different applied holds (300 s reference hold assumed at the baseline)

| **Applied hold (s)** | **Θa** | **Predicted separation (mV)** | **Fraction of 310 mV** |
|---|---|---|---|
| 150 | 0.136 | 304.0 | 98.1% |
| 300 | 0.273 | 297.0 | 95.8% |
| 600 | 0.545 | 282.8 | 91.2% |
| 1,000 | 0.909 | 267.5 | 86.3% |
| 3,000 | 2.727 | 225.3 | 72.7% |

The displayed Θa uses the oxidized-state relaxation rate of 9.09 × 10⁻⁴ s⁻¹. The geometric mean of the two rates (9.046 × 10⁻⁴ s⁻¹) gives slightly different values.

#### (viii) Reference holding and carryover

We could not establish the reference holding time tr from the published protocol. With Θa ≈ 0.2714 fixed for a 300-s applied pulse, scanning Θr from 0.01 to 10 changed the calculated half-wave-potential difference from 295.145 to 300.586 mV (range 5.44 mV). Including the limiting cases t r → 0 and tr → infinity gave 295.047– 300.586 mV (range 5.54 mV). These calculations do not determine the experimental tr. For an illustrative single mode, exp(−0.273) ≈ 0.761 means that about 76% of the initial deviation from equilibrium would remain after a 300-s reference hold. This is not a measured memory-retention fraction for the entire four-state system. In the four-state calculation, finite reference holding versus full re-equilibration before every pulse changed ΔE1/2 by about 3.6 mV. Changing the FTIR integration window to the entire 300-s applied pulse also changed ΔE1/2 by about 3.6 mV, but this is a separate comparison; equality of these numerical differences does not make the mechanisms identical.

#### (ix) The rate ratio belongs to a molecule–input pair

For the representative structural rate of approximately 9 × 10⁻⁴ s⁻¹, a 300-s NPSV hold gives krelax ta ≈ 0.27, whereas a representative catalytic turnover time of approximately 1 s gives krelax τcat ≈ 9 × 10⁻⁴. Structural rearrangement may thus matter over the measurement interval while remaining slow on the timescale of one catalytic turnover. The latter statement is an inference from timescales, not a measurement of conformer populations during catalysis. Catalytic turnover and an externally imposed electrochemical pulse are not equivalent inputs or points on a single experimentally established phase diagram.

#### (x) Physiological hypothesis and limitations

The original authors proposed that slow rearrangement could protect TauD against self-oxidation, potentially in circumstances involving high-valent intermediates in the absence of taurine. The present calculations do not establish that physiological function. In addition, (1) the conformer-specific potentials were selected to explain the observed potential difference; (2) K₁ = 100 was adopted in light of k₁/k₋₁ ≈ 90, so agreement is not an independent rate validation; (3) pulse-duration dependence has not been measured; (4) a mediator-limited competitor has not been calculated under precisely the same varied-pulse protocol; and (5) the potential dependence of the effective conformational rate is insufficiently constrained. The assumed 690 s⁻¹ electron-transfer rate represents FCN in a pseudo-first-order approximation. Detailed balance constrains the reverse rate. John et al. [26] derived K₂ = 9.6 × 10⁻⁶ from cycle closure. Its correspondence to Krd under the present state labels remains uncertain. A sensitivity scan of Krd from 30 to 10⁴ gave separations of 294.9–297.6 mV at 300 s. Some points violate K₁ ≥ 100, and the result need not extend to other observation windows.

### 5.2 Hsp33, slow structural responses and function

#### **(i)** Molecular system and three levels of response

Hsp33 is an Escherichia coli redox-regulated chaperone. In its reduced inactive state, four cysteines coordinate zinc and the C-terminal region is folded. Oxidation promotes disulfide formation, zinc release, C-terminal unfolding and chaperone activation. Interpretation requires separating (1) the external oxidizing or reducing input, (2) the chemical state of thiols, disulfides and zinc, and (3) the structural and functional response, including folding, oligomerization and client binding. Published time courses compare the second and third levels; they do not directly establish a closed forward/reverse loop between the first and third levels.

#### **(ii)** Two timescales resolved under the same conditions

Hoffmann and colleagues [27] examined reduction of oxidized Hsp33 dimers using 40 mM HEPES– KOH, 20 mM KCl, pH 8, 5 mM DTT, 3 µM Hsp33 dimer and 20 °C. Thiol reduction, followed by AMS trapping and SDS– PAGE, proceeded at approximately 0.018 s⁻¹ (half-time about 0.6 min). Fluorescence anisotropy revealed much slower dimer dissociation at 5.2 × 10⁻⁴ s⁻¹ (half-time exceeding 22 min). The approximately 35-fold difference separates two internal molecular processes. It is not a measured ratio of an external input-change rate to a structural relaxation rate.

#### **(iii)** Structural rates and mechanistic qualifications

The reported dimer-dissociation rates were 5.2 × 10⁻⁴ s⁻¹ at 3 µM, 4.7 × 10⁻⁴ s⁻¹ at 15 µM, and 5.6 × 10⁻⁴ s⁻¹ for Oregon Green–labeled Hsp33. Their mean is (5.2 ± 0.5) × 10⁻⁴ s⁻¹, where the uncertainty is the between-condition standard deviation calculated here, not an independently reported experimental error. Concentration insensitivity is consistent with an intramolecular bottleneck but does not prove one. Graumann and colleagues [28] reported oxidative domain unfolding with a half-time of 15 ± 0.3 min, corresponding approximately to 7.7 × 10⁻⁴ s⁻¹. This need not represent the reverse of the same elementary step as dimer dissociation. In the reduction experiment, dissociation was described as effectively irreversible and rate limiting. Replacing it by a single reversible relaxation rate is therefore an explicit exploratory assumption, not an experimentally established two-state scheme.

#### **(iv)** Relation to stress protection and client transfer

Hsp33 can be activated during oxidative stress, including exposure to hypochlorous acid, while restoration of its inactive state requires reduction and refolding. Oxidative damage can arise rapidly, whereas recovery may take tens of minutes to approximately one hour depending on the assay and conditions. Activated Hsp33 binds unfolded client proteins and suppresses aggregation. DnaK/DnaJ/GrpE subsequently participate in ATP-dependent client refolding. Client transfer can be a prerequisite for dissociation and inactivation, creating a functional reason for structural recovery to lag chemical reduction. Substrate bovine serum albumin (BSA) at 3, 8 and 16 µM slowed Hsp33 dimer dissociation, while 16 µM BSA did not affect thiol reduction. Thus client binding selectively modulated the structural response rather than the measured chemical reduction step. This is an experimentally grounded link between a slow structural process and chaperone function, but it is not itself a bidirectional hysteresis measurement.

#### **(v)** Unmeasured loop and exploratory prediction

A closed loop comparing structural or functional responses under forward and reverse redox inputs has not been reported under matched conditions. To identify a possible experimental timescale, approximate the structural response by a single effective relaxation k = 5.2 × 10⁻⁴ s⁻¹. For a sinusoidal input in the linear-response limit, the maximum loop area occurs when the angular frequency equals k, giving T = 2π/k ≈ 3.36 h (half-period approximately 101 min). The normalized sinusoidal area is 2r/(1 + r²), where r = ω/k. The predicted maximum applies to the stated linear approximation. A triangular drive can shift the maximum as its amplitude and response curve change.

**Table 7.** Predicted sinusoidal response of Hsp33 at k = 5.2 × 10⁻⁴ s⁻¹.

| **Period (h)** | **Half-period (min)** | **ω/k** | **Area relative to maximum** |
|---|---|---|---|
| 0.5 | 15 | 6.71 | 0.29 |
| 1 | 30 | 3.36 | 0.55 |
| 2 | 60 | 1.68 | 0.88 |
| 3.36 | 101 | 1.00 | 1.00 |
| 6 | 180 | 0.56 | 0.85 |
| 14 | 420 | 0.24 | 0.45 |
| 24 | 720 | 0.14 | 0.27 |

A direct test should apply controlled oxidation and reduction in both directions at the same temperature, record chemical state, structure and chaperone activity in parallel, and vary input amplitude and period. The interpretation must also account for differences among oxidants (for example, hydrogen peroxide versus hypochlorous acid), assay temperatures (20, 25 or 37 °C in different studies), irreversible or multistep transitions, substrate dependence and the possibility that domain unfolding and dimer dissociation are not inverse elementary reactions. roGFP2-based recovery data [29] use a different observable and cannot be substituted for a matched structural reverse trajectory. The 35-fold internal-timescale separation and functional association do not, by themselves, establish molecular memory.

### 5.3 What TauD and Hsp33 tell us

TauD provides an experimentally observed history-dependent electrochemical response and a mechanistic assignment supported by competing kinetic models and controls; its physiological role remains hypothetical. Hsp33 provides a slow structural response linked to biological function, but a matched bidirectional structural or functional loop has not been measured. These are different stages of evidence and call for different experiments. TauD particularly invites tests of holding time, integration window and alternative kinetic models. Hsp33 invites simultaneous bidirectional measurements of chemical, structural and functional outputs.

### 5.4 Questions easily overlooked in existing studies

#### Why history dependence may be overlooked

The same dataset can answer different scientific questions. If the aim is an equilibrium redox potential, disagreement between oxidation and reduction is properly treated as a sign that equilibrium may not have been reached. A nonequilibrium result is not an equilibrium thermodynamic quantity. If the aim is history dependence, however, the same discrepancy may be the phenomenon to investigate. Rejecting it as an equilibrium measurement and testing it as a kinetic response are logically distinct decisions. Disagreement is not necessarily molecular. Electrode kinetics, diffusion, mediator reactions and instrument response can produce apparent hysteresis. Even myoglobin without mediator exhibited pulse-width dependence because of slow direct electron transfer. Thus rate dependence alone does not identify intramolecular rearrangement. The dimensionless indices in this paper are useful only after the relevant physical processes have been assigned; they cannot replace mechanism discrimination. The TauD study is important because it explicitly compared two kinetic models, varied mediator concentration by a factor of 25, calculated an upper bound for mediator-limited hysteresis, measured myoglobin controls, examined metal substitution, prepared four mutants and tested a homologous enzyme. Reproducing an observation with an intramolecular model does not uniquely establish that model if an alternative can reproduce it as well. Quantitative exclusion of competing mechanisms is essential.

#### What can be tested with existing data?

**Test 1:** Reexamine discrepant forward and reverse measurements. First ask whether the discrepancy can be explained without an internal conformational transition. Calculate the maximum amplitude permitted by an instrumental or mediator-limited model; vary mediator concentration over a feasible range; compare a control lacking the proposed transition; inspect profile shape and apparent Nernst electron number; and test whether competing models reproduce the input-rate and holding-time dependence. A successful conformational-model fit is not sufficient when a competing model also fits.

**Test 2:** Determine structural relaxation independently of the input timescale. If k is simply assigned from the pulse duration, for example k = ln(2)/t, the resulting ratio becomes an identity and cannot test a hypothesis. Independent kinetic information is a prerequisite for interpreting Λ or Θ.

**Test 3:** Verify the actual input waveform, measurement integration and auxiliary parameters. TauD NPSV alternates a fixed reference potential and applied potentials; it is not a staircase sweep. FTIR is averaged over the last 120 s rather than read at the pulse endpoint. This distinction can shift predicted potentials by tens of millivolts for long holds. An arbitrarily assumed electron-transfer rate can also alter the short-pulse predictions. Check (a) waveform, (b) observable and integration method, and (c) independently measured auxiliary parameters against the original methods.

### Comparison of evidence and limits of inference

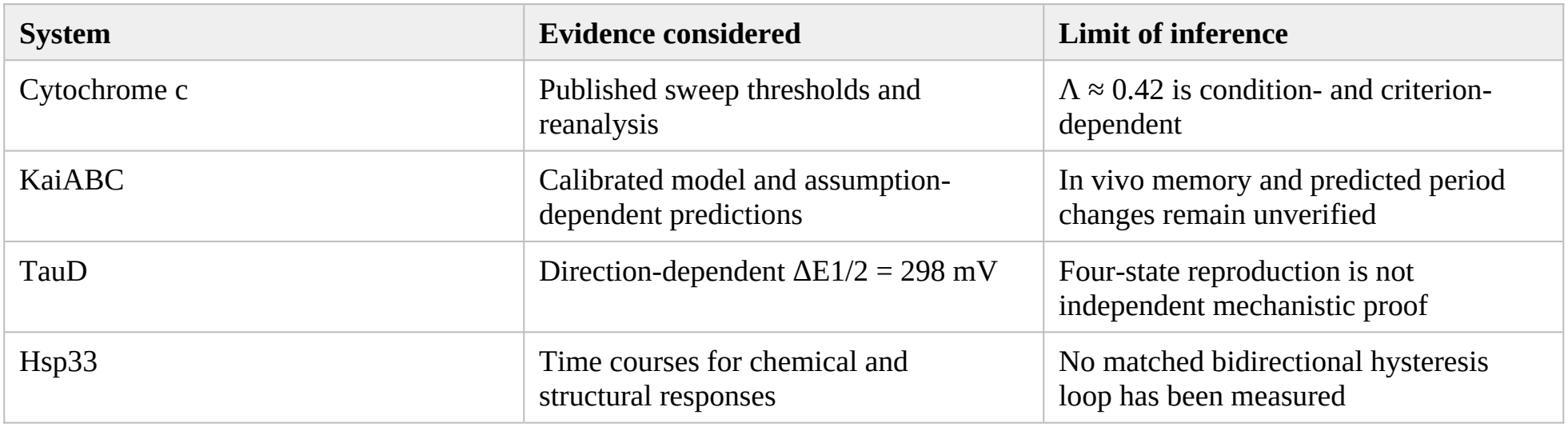

## 6. How should different input waveforms be compared?

### 6.1 Common specification and scope of comparison

The numerical examples in this section use a single relaxation rate krelax = k (constant), Xc = 1 and X₀ = 0. They are not the electrochemical reaction–diffusion model for cytochrome c, the self-oscillating KaiABC model or the four-state TauD model. Their purpose is to isolate the effects of waveform, initialization and observation window on an otherwise identical reversible kinetic system. For a continuous triangular sweep, X runs repeatedly from −6 Xc to +6 Xc and back, and the difference between ascending and descending p(X) is evaluated in the periodic steady state. The index is Λsweep = k Xc/v, with fixed reversal points and integration interval. For a comparison of two pulse sequences, each applied value Xa is independently prepared from one of two reference equilibrium states at Xr = ±6 Xc. Applied duration ta, reference duration tr, Θa, Θr and the observation-window fraction f must all be specified. Independent initialization is an additional assumption; it does not follow from setting tr = ta. Conclusions for independently prepared pulses cannot automatically be transferred to a continuous pulse train with carryover between pulses. The pulse-series difference below is the integral over Xa of the difference between two reference-prepared series. It excludes the return-to-reference trajectory and is neither the geometric triangular-sweep area nor the TauD half-wave-potential difference.

### 6.2 Model and numerical conditions

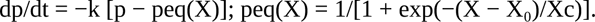

This is a reversible single-relaxation system without bistability; any history dependence results from kinetic lag alone. Triangular sweeps use X between −6 Xc and +6 Xc, periodic steady-state convergence to 10⁻¹³, and Λsweep = k Xc/v. Pulse comparisons use independently initialized reference equilibria at ±6 Xc, scan Xa over the same range, and define Θa = k ta and Θr = k tr. Observables are the pulse endpoint or the mean over the final fraction f (with f = 1 for the full-pulse average). For the sweep we use A = |∮ p dX|. For pulses we use D = ∫ | y₊(Xa) − y₋(Xa)| dXa over the applied range, where y denotes the chosen readout after preparation at either reference. To compare shapes, scale A by its maximum over sweep rates and D by its short-pulse limit D(0). The two denominators and the two observables differ.

### 6.3 Observation windows determine long-time attenuation

Both preparations relax toward the same equilibrium at a given applied input. Subtraction cancels this equilibrium term. For constant k the initial difference is independent of the applied value. Thus D(0) = 12 Xc | peq(+6 Xc) − peq(−6 Xc)|. Averaging the residual difference over the last fraction f gives

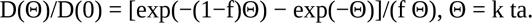

For f = 1, this becomes [1 − exp(−Θ)]/Θ, approaching 1/Θ algebraically. For an endpoint measurement f → 0, it becomes exp(−Θ), which decays exponentially. For fixed 0 < f < 1, the asymptotic factor is exp[−(1−f)Θ]/(f Θ). Thus the long-time decay law is governed by the observation window, not by the input waveform alone.

The full-pulse average decays approximately as 1/Θ, with a ratio of 9.81 over the decade shown in Table 8. This is algebraic rather than exponential. For TauD, the original FTIR measurement averages the final fixed 120 s. As ta changes, f = 120/ta changes, so a single fixed-f asymptotic rule is not applicable over the entire duration series.

**Table 8.** Pulse-series difference D(Θ)/D(0) calculated from the attenuation factor.

| **Readout** | **Θ = 3.98** | **Θ = 39.8** |
|---|---|---|
| Endpoint | 0.01869 | 5.19 × 10<sup>−18</sup> |
| Entire pulse | 0.24656 | 0.02513 |
| Final 40% | 0.04593 | 2.67 × 10<sup>−12</sup> |

**Table 9.** Fraction sampled by a fixed final 120 s window.

| **Applied pulse ta** | **f = 120/ta** | **Window interpretation** |
|---|---|---|
| 120 s | 1.00 | Full-pulse average |
| 300 s | 0.40 | Final 40% average |
| 3,000 s | 0.04 | Final 4% average |

These results concern an integrated difference between two pulse-prepared occupancy curves. They must not be applied directly to the half-wave-potential difference ΔE 1/2, which is a different observable and can exhibit different time dependence in the TauD four-state model.

### 6.4 Fast inputs under different preparation conditions

At Λsweep = 0.001 the periodic triangular sweep gives A/Amax ≈ 0.008. At Θa = 0.001, D/D(0) is 0.9990 for endpoint sampling, 0.9995 for the full pulse and 0.9992 for its final 40%. Each value approaches unity because the two independently prepared states have little time to converge. A pulse train starting from a common state can behave differently.

For the sweep, the initial occupancy on each branch is inherited from the preceding branch. Rapid traversal leaves little difference between the two branches. In the pulse experiment, the initial difference is imposed anew at each applied value. For the specified amplitude, the sweep protocol has a maximum at Λ ≈ 0.26. The pulse protocol in this paper decreases monotonically for all three observables. However, the position Λ = 0.26 depends on the sweep amplitude (±6 Xc) and the definition of Xc; it is not a universal constant. The maximum of the area at ω = krelax for a sinusoidal input in the linear-response regime and the maximum at Λ = 0.26 for a finite-amplitude triangular sweep do not represent identical numerical conditions. Both illustrate nonmonotonic responses to continuous inputs, but their numerical values must not be equated.

### 6.5 What a preparation effect establishes

Two distinct initial states can produce different short-pulse readouts even when the applied input scarcely changes either state. This measures retention of the preparation and does not show that the test pulse wrote a new state. Ordinary kinetic lag suffices to retain a preparation difference. Bistability, slow isomerization and physiological function each require additional evidence. Avoid overinterpretation of continuous sweeps as well. Irreversible sample changes, instrumental response delays, and mass transport can also produce signals that depend on sweep direction. The correct statement is that an extremely rapid input does not, by itself, generate a large loop under continuous sweeping. The different limits may assist in distinguishing mechanisms, but their values alone do not necessarily distinguish conformational isomerization uniquely from other relaxation processes. Several controls have already been carried out for TauD: a computational comparison with a mediator-limited model, a myoglobin control, mutant series, metal substitution, and dependence on mediator concentration. Measuring pulse-width dependence therefore supplements rather than replaces the existing controls. Its purpose is to discriminate further among competing kinetic models under matched conditions. For TauD, vary both the applied and reference holds, specify the FTIR integration window (Section 6.3), and compare conformational and mediator-limited models using identical waveforms and readouts. The full comparison across holding times remains an experimental and computational test.

## 7. Structural conversion and biological function

The aim of this paper is not simply to increase the number of molecules reported to show hysteresis. It is to provide a common perspective for distinguishing and investigating the origins and functions of history dependence in a testable manner.

### 7.1 Threshold scaling in cytochrome c

The sweep threshold tracks the ferrous return rate reasonably well within the tested series (Section 3.1). Its absolute value is biased under the most permissive detection rule (Section 3.2). A model can therefore capture approximate proportionality without predicting the position of the threshold.

### 7.2 Dependence on the input

The electrode threshold for cytochrome c gives a mean ratio near 0.42. The earlier respiratory estimate of approximately 0.1 rests on a different input convention. A local redox time course is needed to test that estimate. Similarly, Λ = 8.56 for free KaiB, whereas its model-based value in the KaiC-bound state is 0.92. Intermolecular interactions may therefore substantially change the relationship between the structural conversion rate and the functional timescale. The rate for the bound state, however, involves assumptions. Nor should Λ ≪ 1 be interpreted as the absence of memory. If structural conversion is extremely slow, a previous state may persist for a long time. The issue is whether that state can be rewritten by the input.

### 7.3 Writing and retention

Writing, retention and readout must be tested separately. A fast writing response helps only if the input selects distinguishable populations. A retained state can contribute to function only if it changes a downstream response. If a single relaxation rate operates throughout a sweep and the return, large Λ favors rapid equilibration on both branches and leaves little time for retention. Small Λ can preserve a prior state but makes it difficult to write a new state within that sweep. If writing and retention are mediated by the same structural conversion process and occur on comparable input timescales, the region in which Λ is of order unity becomes important. Actual conditions also depend on the input waveform, observation time, and barriers between states. If catalysts or intermolecular interactions can switch the structural conversion rate, however, the two requirements can be met separately: conversion can be fast during writing and slow during retention. In this case a single Λ ≈ 1 is not necessary.

### 7.4 Structural selection and kinetic lag

Reversal is required only when switching the preferred conformation defines the proposed mechanism. Finite relaxation can also generate dynamic hysteresis without reversal. In either case, a detectable signal requires an input-dependent distribution and an observable that distinguishes the states. The dimensionless quantity ΔΔG/RT describes the extent to which the input changes the relative stability of the two structures. Nevertheless, ΔΔG ≠ 0 does not imply reversal of the preferred structure if the free-energy differences have the same sign at both input values. Even when ΔΔG/RT is identical, the distribution of the free-energy differences can differ. For example, (+9RT, −1RT) and (+5RT, −5RT) have the same change in magnitude but different strengths of structural selection. A test of functional conformational selection must establish the stability ordering, resolve the kinetic lag and link the resulting state distribution to a biological output at matched inputs.

### 7.5 Feedback and the choice of timescale

For the autonomous KaiABC oscillator, the self-consistent measure defined in Section 4 is used:

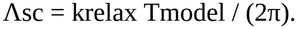

Tmodel is the period generated by the model under each parameter condition and must be distinguished from the period of an external input. In the 80-fold scan of structural conversion rates described in Section 4, Λsc ranged from 0.217 to 1.963. It was not held constant: its range spans approximately ninefold, and the period is undefined under conditions where oscillations disappear. In the same scan, the loop area ranged from 0.379 to 0.426, but no clear correlation with Λsc was found. There is therefore no basis for attributing attenuation of changes in the timescale ratio and the small variation in loop area to the same mechanism. A proposed cyclophilin A (CypA) perturbation could change the oscillation period as well as the conversion rate. Both quantities must therefore be measured.

The usefulness and limitations of Λ thus depend more on whether the input is independent than on the molecular species. This distinction should be made explicit when comparing molecules responding to potential, light, pH, substrate concentration, phosphorylation state, and other inputs.

### 7.6 KaiB and Mad2

KaiB and Mad2 offer contrasting examples of the relationship between structural conversion and biological function. Spontaneous conversion of Mad2 is slower than the functional timescale. Mad2 is a fold-switching protein that interconverts between an open (O) and a closed (C) conformation. For the R133A variant at 30 °C, the reported spontaneous rate from O to C is 3.0 × 10⁻⁵ s⁻¹, and the reverse rate is 5.2 × 10⁻⁶ s⁻¹ [14]. Therefore,

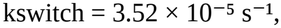

corresponding to a relaxation time of approximately 7.9 h. Taking a representative checkpoint response time of 1 h and using the angular-frequency normalization 2π/T gives Λ = 0.020. If the response time is taken as 10 min, Λ is approximately 0.0034. The numerical value depends on the selected representative timescale, but spontaneous structural conversion is slower than the functional timescale in either case. Molecular mechanisms that compensate for this slowness are known. Mad1 promotes conversion from O to C [14], and acceleration by the MIM motif of Cdc20 has also been reported [15]. TRIP13 and p31comet, by contrast, participate in recycling C-Mad2 to the O state [16,17]. The fitted forward-to-reverse rate ratio for R133A is about 5.8 [14]. The 8:1 value in Section 3.2 is a population estimate. A kinetic fit and a population estimate have different sources of uncertainty. In an exact reversible two-state model under identical conditions the two ratios must agree. The available values do not resolve the discrepancy, so we use the rates for the timescale and the population ratio only for the energy estimate. Cells lacking TRIP13 exhibit impaired supply of O-Mad2 and compromised checkpoint function [18,19]. This demonstrates the physiological importance of mechanisms regulating structural-state recycling. These factors do not necessarily act solely by changing the forward and reverse rate constants of a simple two-state reaction; they may also affect binding partners and reaction pathways. Furthermore, acceleration rates measured in vitro are insufficient by themselves to account quantitatively for the cellular response time [14].

#### KaiB tetramerization

The present framework also suggests one possible role for KaiB tetramerization. KaiB mutants that do not form tetramers maintain oscillations in vitro but fail to produce normal rhythms in cells [13]. Interactions with output pathways including SasA are considered important for this difference. An additional possibility is that KaiB tetramers regulate the supply of free fs-KaiB and stabilize the relationship between structural conversion and functional timescales in cells where concentrations fluctuate. This hypothesis was not tested by the model in the present study. A future test would compare interventions that change tetramer formation with interventions that change structural conversion rates.

### 7.7 Possible roles of slow fold switching

Fold-switching proteins form different structures from a single amino-acid sequence. Estimates suggest that 0.5– 4% of entries in structural databases may be fold-switching proteins, and approximately 100 examples have been characterized experimentally [24,25]. An estimate as high as 5% has also been reported for Escherichia coli proteins [25]. Proposed functional advantages include the economy of assigning multiple functions to a single sequence and regulation through structural change. These arguments explain why multiple structures may be useful, but do not fully explain the significance of slow interconversion. Slow structural conversion ordinarily delays a response and may be disadvantageous. If retention of a previous state for a certain time is functionally necessary, however, slowness itself may be advantageous. From this perspective, the present study distinguishes three modes of structural response. The latter two are candidates for history retention; the first, input-following mode, does not retain history. In the first mode, even Λ ≫ 1 does not cause functional switching unless the input changes the structural distribution. In the second mode, writing and retention depend on the same structural conversion process, making competition between their timescales important. In the third, rate-switching mode, writing and retention are regulated by different rates or reaction pathways; memory cannot appropriately be characterized by a single Λ.

### 7.8 From input timescales to writing, retention and readout

A sweep at speed v crosses one response width in tcross = Xc/v. For a constant relaxation rate over this interval, Λsweep = krelax tcross. Thus Λsweep measures the opportunity to write during passage through that width. For a step to a fixed writing condition followed by a common holding condition, define

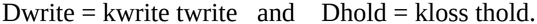

Here kwrite is the relaxation rate toward the selected population and kloss is the rate at which two histories converge during storage. In a reversible two-state hold the latter is the sum of the rates. A reverse rate alone suffices only when the opposite pathway is negligible. For time-dependent rates the products become integrals over the respective intervals. For a common starting population, two writing steps with equal relaxation rates and different equilibrium occupancies produce the following contrast after a shared hold, assuming a single relaxation mode in each interval.

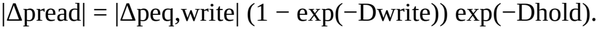

The first factor measures selectivity. The next two describe how much contrast is written and what fraction survives. When kwrite equals the representative sweep rate constant and twrite = tcross, Dwrite equals Λsweep. A moving equilibrium generally requires integration of the driven equation. A pulse at fixed input instead gives Dwrite = Θa for the chosen mode. A large Dwrite and a small Dhold favor contrast, but neither guarantees that a functional readout distinguishes the states.

These examples use different reference processes. Table 10 identifies measurements needed to test the single-mode interpretation. In particular, the autonomous clock period is not a writing pulse and the TauD reference step can itself rewrite the state.

**Table 10.** Writing and holding tests for four systems. Illustrative intervals are explicitly identified.

| **System** | **Writing scale** | **Holding scale** | **Functional test still needed** |
|---|---|---|---|
| Cytochrome c | One-width proxy kbII RT/(Fvth) = 0.36–0.51 across mutants. | At a common potential, Dhold = kloss thold. The sweep does not determine this rate. | After opposite sweeps, follow ligation and electron transfer during a common hold. |
| TauD | At 300 s the oxidized-state single-mode proxy is 0.273, giving 24% approach. | An assumed 300 s hold at the same rate gives 0.273 and 76% retention. Actual reference duration is uncertain. | Vary both holds independently. Compare structural spectra and catalytic activity. |
| Hsp33 | Oxidative writing requires an independent activation rate. The reduction rate cannot supply it. | For dissociation at 5.2 × 10<sup>−4</sup> s<sup>−1</sup>, an illustrative 30 min gives 0.936 and 39% retention of a single mode. | Vary recovery time and compare dimer fraction with client protection. |
| KaiB | A hypothetical 1 h step gives 2.24 for free and 0.240 for bound exchange at 30 °C. | For 1 h in the assumed bound mode, 0.240 gives 79% retention. This is not clock phase memory. | Perturb exchange and measure bound KaiB, free KaiA and clock output. |

**Table 11.**
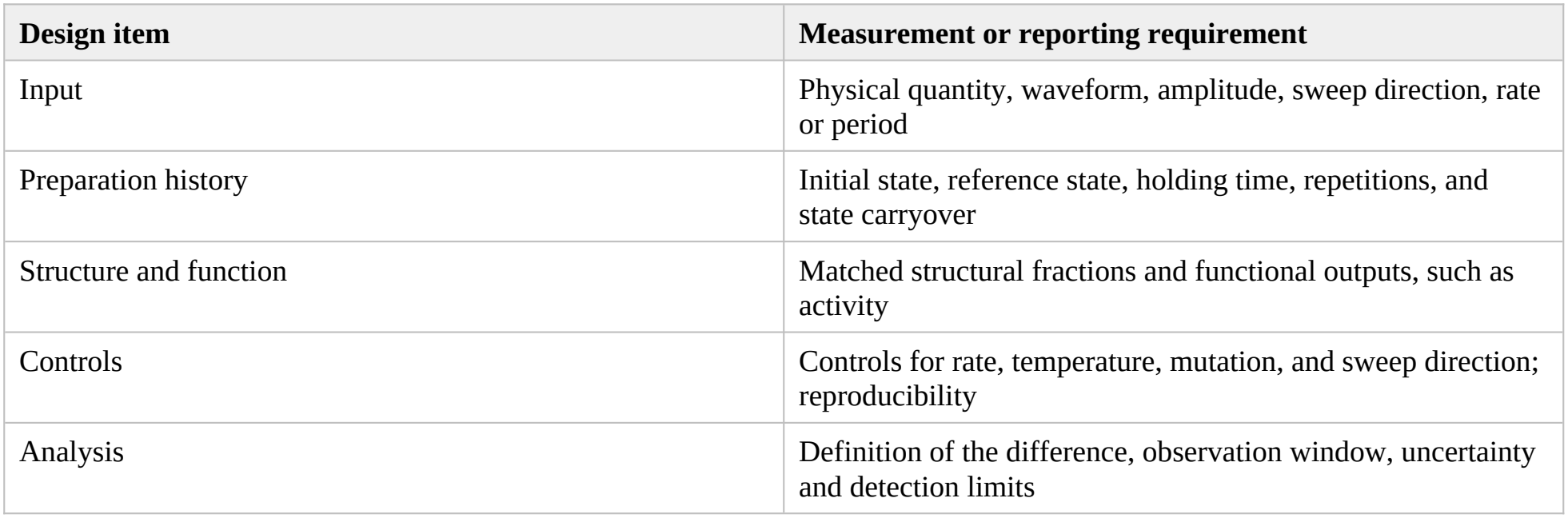
Minimum reporting requirements for bidirectional measurements.

| **Design item** | **Measurement or reporting requirement** |
|---|---|
| Input | Physical quantity, waveform, amplitude, sweep direction, rate or period |
| Preparation history | Initial state, reference state, holding time, repetitions, and state carryover |
| Structure and function | Matched structural fractions and functional outputs, such as activity |
| Controls | Controls for rate, temperature, mutation, and sweep direction; reproducibility |
| Analysis | Definition of the difference, observation window, uncertainty and detection limits |

**Table 12.** Evidence for history dependence and biological function.

| **Claim or outcome** | **Status in this paper** |
|---|---|
| Sweep dependence of cytochrome c | Experimental values and reanalysis; model-dependent threshold |
| Direction-dependent potential difference in TauD | Measured; not unique proof of a structural mechanism |
| Contribution to KaiABC period and temperature compensation | Model results with assumptions and untested predictions |
| Periodic history-dependent difference in Hsp33 | Not measured; proposed experiment based on kinetics |

### 7.9 Relation to electrochemical kinetic parameters

The idea of expressing the relationship between potential sweep rate and chemical reaction rate in dimensionless form goes back to Nicholson and Shain [6]. For a potential sweep, the present measure,

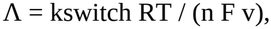

is formally related to existing electrochemical kinetic parameters. However, numerical coefficients depend on the reaction scheme, rate constants, and normalization; it is inappropriate to identify Λ unconditionally with the Nicholson–Shain parameter λ. Nicholson’s parameter for heterogeneous electron-transfer kinetics,

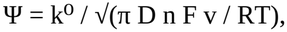

is different from Λ, which is a ratio of structural conversion and input variation rates. This study therefore does not claim to have discovered an entirely new mathematical dimensionless quantity. Its contribution is to extend established kinetic nondimensionalization to comparisons among molecular systems subjected to different types of input.

### 7.10 Falsifiable predictions

Initial-state differences in the simulation decayed under the tested conditions (Section 4.5). The result limits a specific proposal for phase storage. It cannot exclude a transient phase reset, which should be measured against an unperturbed oscillator over repeated cycles. The numerical prediction in Section 4.5 assumes a 2.5-fold increase in all four rates. Measure the free and bound rate changes independently before testing the period and Q₁₀. A perturbation confined to bound KaiB requires a separate calculation. If the verified rate changes match the modeled intervention but the period and temperature response remain unchanged within adequate resolution, the proposed rate-control model would fail that test. This would leave other mechanisms of molecular memory open.

### 7.11 Limitations

The limitations fall into three groups: the applicability of the kinetic indicator, the reliability of thermodynamic data, and assumptions in the KaiABC model.

#### Definition and comparability of Λ

First, the operational definition of Λ differs by input type. For an electrode sweep the characteristic input rate is |dX/dt|/Xc, whereas for periodic input it is 2π/T. Numerical values from these protocols cannot be compared using a single common threshold. In the KaiABC clock, the input and structural conversion are coupled by feedback, so Λ is self-consistent and refers to the period determined by internal dynamics. Second, comparisons of thermodynamic stability differences are based on different measurement methods, solvent conditions, temperatures, and definitions of input across systems. The estimates for these systems cannot therefore be regarded as a unified quantitative phase diagram. Third, the KaiABC analysis assumes rates for conformational conversion of bound KaiB and effects of CypA manipulation. The calibrated period and Q10 must be distinguished from independent predictions. These constraints require independent experimental tests. The delay control reuses both the simulated binding trajectory and the demand range. It tests whether a loop alone identifies the mechanism. It cannot establish how an alternative oscillator would respond to perturbation. The saturation duration also depends on the assumed pool size and detection limit.

## 8. Designing bidirectional measurements

The framework developed here can assist with initial screening of existing data and the design of additional measurements.

### 8.1 Re-examining titration curves

**First question:** Have you retained titration curves that failed to overlap? If forward and reverse measurements did not agree and were excluded as not having reached equilibrium, three checks may partly test explanations arising from the measurement system:

1. If a two-state model applies and the difference in standard potentials can be independently constrained, does the observed amplitude exceed the maximum permitted by that model?
2. How does the difference change when the mediator concentration is varied?
3. Is the shape of the curves consistent with predictions of a kinetic model?

These are initial screening tests for selecting candidates for detailed mechanistic investigation, not proofs of mechanism. Passing them does not exclude competing mechanisms; independent measurement of structural relaxation rates and appropriate controls remain necessary.

### 8.2 Comparing published timescales

**Second question:** Have you published two timescales for the same molecule? When rates for different processes have been measured in the same system—for example, a chemical-state change and a structural response, or local structural change and domain rearrangement—reanalyzing existing data may reveal timescale separation or response lag, provided the input conditions, observable, and temporal correspondence are sufficiently well characterized. Simply comparing two rates does not necessarily provide one branch of a response curve. A single unidirectional response trajectory does not produce a closed loop. Demonstrating a loop requires reversing the input and comparing the forward and reverse trajectories for the same observable.

**Third question:** Have you compared that slowness with the speed of inputs the molecule actually experiences in cells? Even if a structural relaxation rate has been measured, its position relative to the rate of input variation in vivo requires separate measurement. This comparison is precisely what the dimensionless timescale ratio expresses. A timescale inferred from a whole-cell indicator need not match the input timescale in the local environment of a particular protein. Likewise, recovery after a single stimulus cannot simply be identified with the angular frequency of a periodic input.

### 8.3 Conditions for comparison

As discussed in Section 6, the input waveform, observable, and observation window must be specified. Numerical values of dimensionless quantities cannot be compared directly across experiments with different waveforms or observation procedures. The proposal is not to apply one numerical criterion to every system, but to ask the same questions for each system.

### 8.4 Interpreting negative results

A failure to observe history dependence is informative if the input rate, relaxation rate, observation window, and detection sensitivity are specified. A small loop when the timescale ratio is far from unity may be consistent with model predictions. If no loop appears despite a ratio near unity, the contrast between equilibrium states, input amplitude, multiple relaxation pathways, and irreversible changes should be reconsidered. Conversely, a difference between forward and reverse measurements should not immediately be attributed to intramolecular structural hysteresis. Instrumental response, mass transport, electron transfer, mediator relaxation, and irreversible sample changes require experimental controls. Nor should reproducible direction dependence be rejected unconditionally merely because it does not fit an equilibrium description.

### 8.5 Tests of the observation window

Future tests should record the input waveform and initialization conditions; measure structural relaxation independently of the input; and specify when signals are acquired and the integration window used. Input rates and holding times should be varied systematically on the same sample, and competing models compared under identical waveforms and observation windows. In the original TauD study, FTIR signals were integrated over the final 120 s of 300-s pulses. For a single relaxation mode, the residual deviation averaged over the final Δt seconds is proportional to the initial deviation multiplied by

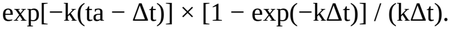

This expression separates exactly into an exponential factor depending on ta and a factor depending only on Δt. Thus, when the integration window Δt is fixed and pulse duration is extended, the deviation of a single mode decays exactly exponentially with ta. In contrast, an average over the entire pulse decays algebraically, in proportion to 1/(k ta), in the long-time limit. This functional form cannot be transferred directly to the half-wave potential difference in the four-state TauD model, which has multiple relaxation processes and a half-wave potential obtained nonlinearly from state populations. The integration window is therefore not merely a procedural detail; it influences the functional form of the observed history dependence. Points requiring confirmation from the original study include the holding time at the reference potential, the integration convention when pulse length is changed, the definition of the equilibrium constant K₂, and assignment of oxidation Phase 1 versus Phase 2.

In recalculations of the four-state model, changing the reference-hold parameter over Θr = 0.01–10 changed the half-wave potential difference by approximately 5.4 mV, or approximately 5.5 mV when both limiting extremes were included. This does not establish that the reference holding time is generally unimportant. A comparison of mediator-limited and structural-isomerization models using the same pulse sequence and integration window was not performed here.

### 8.6 A functional test at matched input

Prepare two histories and return both samples to the same readout condition. At each delay, measure the difference in the structural population and the difference in activity. For Hsp33, monitor thiol status and zinc occupancy alongside dimer fraction and client protection. Test whether a perturbation that changes the persistence of the structural difference also changes the duration of the protection difference, with controls for direct effects on client binding. A structural difference without a detectable activity difference establishes retention only within the sensitivity of the assay. An activity difference without a resolved structural change requires another explanation or a more sensitive probe. A reproducible change in both signals under a selective intervention would support a functional link. Physiological relevance additionally requires that the tested waveform and delay occur in the biological setting.

## 9. Conclusions

### 9.1 What the evidence establishes

A structural switch supports functional memory when preparation changes occupancy, the difference persists until readout, and a selective change in retention alters biological function at matched input. Λsweep measures how much relaxation can occur during passage through a response width. The corresponding writing and holding indices in Section 7.8 separate the generation of contrast from its subsequent loss. A single value of Λ cannot establish both, and none of the four cases yet establishes all three conditions. The cytochrome c comparison illustrates the distinction. Sweep thresholds depend on the ligand-return rate and the detection rule (Sections 3.1– 3.2). They do not specify how long a state lasts after the sweep stops or whether it affects function. For continuous sweeps, Λsweep compares relaxation with passage through the response width. For reference pulses, Θa and Θr describe distinct holds. The area traced in a periodic sweep and the integrated difference between separately prepared pulse series can approach different limits. Their numerical thresholds depend on the protocol.

In KaiABC, a delayed binding trajectory approximates both demand and bounded sequestration loops. The fraction of a cycle with little detectable free KaiA merits testing alongside the binding trajectory, provided that the concentration scale and detection limit are independently established.

### 9.2 TauD and Hsp33

For TauD, FTIR-detected pulse spectroelectrochemistry revealed different half-wave potentials in the oxidation and reduction directions. For 2OG–Fe-TauD, the reduction-direction value was −127 ± 21 mV and the oxidation-direction value was +171 ± 17 mV, with a maximum difference of 298 mV. This is an experimental observation of a history-dependent response, although the potential difference alone does not uniquely prove a conformational mechanism. With a 300 s reference hold and a 300 s applied hold, the four-state model gives 297.0 mV. Its potentials were chosen to account for the experimental separation. The calculation is a consistency check. Changing either hold and the FTIR integration window offers a stronger test. The value 29.9 kJ/mol, corresponding to the approximately 310-mV potential difference adopted in the model, is a model-derived thermodynamic scale, not an independently measured free-energy difference between two conformations or an activation barrier. TauD should not be placed directly on the Λ axis defined for continuous sweeps. For Hsp33, the relationships among redox regulation, structural change, and chaperone function have been studied, and a slow structural dissociation rate of approximately 5.2 × 10⁻⁴ s⁻¹ has been reported. A hysteresis loop under a corresponding periodic input has not, however, been measured. Using the measured Hsp33 dissociation rate of 5.2 × 10⁻⁴ s⁻¹ as a single relaxation rate predicts a maximum area at 3.36 h for a sinusoidal perturbation in linear response. This period is a testable prediction. No physiological optimum has been established.

### 9.3 Interpreting observations excluded from equilibrium analysis

In research aimed at determining equilibrium potentials, agreement between forward and reverse measurements supports measurement validity. In contrast, reporting a discrepancy as intramolecular history dependence requires additional experiments excluding alternative mechanisms. The TauD study used controls involving kinetic models, mediator concentration, mutants, metal substitution, and related enzymes. The “asymmetry of effort” here means that different research objectives carry different evidentiary burdens. This may have made reevaluation of previously discordant data more difficult, but this paper cannot establish the frequency or causes of unreported cases. Observations unsuitable for an equilibrium estimate may still motivate kinetic experiments. Retaining the full time series and documenting the reason for exclusion allow others to test alternative explanations.

### 9.4 Future measurements

Future work requires comparing multiple input waveforms on the same molecule, simultaneous measurement of structural state and functional output, predictions based on independently measured relaxation rates, and model selection that includes alternative mechanisms. Direct tests include measuring the structural and functional responses of Hsp33 under periodic oxidation–reduction inputs, and the responses of TauD while varying holding times and integration windows. The extent to which a molecule retains a past input is not determined by molecular properties alone. The same molecule can exhibit different forms of history dependence depending on the history imposed and on what is observed and when. The decisive experiment measures how long a structural difference persists and whether changing that lifetime changes a functional response at the same input. A null result is informative when the accessible timescales and detection limits are reported.

## Supporting information

Supplementary tables and simulation code

## Use of AI tools

The author used ChatGPT (OpenAI) and Claude (Anthropic) to assist with literature searches, derivations, numerical calculations, code, figures, and drafting and editing of the text. The author reviewed the content and takes full responsibility for it.

## Data and code availability

The numerical supplement includes the original simulation code for cytochrome c, KaiABC, TauD and the other model comparisons. The revision scripts reproduce Tables S1–S4, Figure S1 and the recalibrated Figure 4. They also supply the one-cycle KaiABC trajectories used for the comparison. The README distinguishes the new computations from the archived analyses. Tables 3 and 4a–b give the sweep intervals and interpolation inputs.

## References

[1] Sano, M.; Taube, H. J. Am. Chem. Soc. 1991, 113, 2327.

[2] Sano, M.; Taube, H. Inorg. Chem. 1994, 33, 705.

[3] Deng, Y.; Weaver, M. L.; Hoke, K. R.; Pletneva, E. V. Inorg. Chem. 2019, 58, 14085.

[4] Reik, M. E.; Rickett, T. C.; Hoke, K. R.; Pletneva, E. V. Inorg. Chem. 2025, 64, 11966.

[5] Sano, M. in Molecular Machines and Motors, Sauvage, J.-P., Ed.; Structure and Bonding 2001, 99, 117–139.

[6] Nicholson, R. S.; Shain, I. Anal. Chem. 1964, 36, 706.

[7] Rust, M. J.; Markson, J. S.; Lane, W. S.; Fisher, D. S.; O’Shea, E. K. Science 2007, 318, 809.

[8] Wayment-Steele, H. K.; Otten, R.; Pitsawong, W.; Ojoawo, A. A.; Glaser, A.; Calderone, L. A.; Kern, D. Proc. Natl. Acad. Sci. U.S.A. 2024, 121, e2412293121.

[9] Simon, D.; Mukaiyama, A.; Furuike, Y.; Akiyama, S. Biophys. Physicobiol. 2022, 19, e190008.

[10] Zhang, N.; Sood, D.; Guo, S. C.;, et al. Proc. Natl. Acad. Sci. U.S.A. 2024, 121, e2412327121.

[11] Kim, S. J.; Chi, C.; Pattanayak, G.; Dinner, A. R.; Rust, M. J. Proc. Natl. Acad. Sci. U.S.A. 2022, 119(37), e2202426119.

[12] Chang, Y.-G.; Cohen, S. E.; Phong, C.; Myers, W. K.; Kim, Y.-I.; Tseng, R.;, et al. Science 2015, 349, 324.

[13] Iida, T.; Mutoh, R.; Onai, K.; Morishita, M.; Furukawa, Y.; Namba, K.; Ishiura, M. Genes Cells 2015, 20(3), 173–190.

[14] Luo, X.; Tang, Z.; Xia, G.; Wassmann, K.; Matsumoto, T.; Rizo, J.; Yu, H. Nat. Struct. Mol. Biol. 2004, 11, 338–345.

[15] Yu, C. W. H.; Fischer, E. S.; Greener, J. G.; Yang, J.; Zhang, Z.; Freund, S. M. V.; Barford, D. Protein Sci. 2025, 34, e70099.

[16] Ye, Q.; Rosenberg, S. C.; Moeller, A.; Speir, J. A.; Su, T. Y.; Corbett, K. D. eLife 2015, 4, e07367.

[17] Brulotte, M. L.; Jeong, B.-C.; Li, F.; Li, B.; Yu, E. B.; Wu, Q.; Brautigam, C. A.; Yu, H.; Luo, X. Nat. Commun. 2017, 8, 1956.

[18] Ma, H. T.; Poon, R. Y. C. Cell Rep. 2016, 14, 1086–1099.

[19] Ma, H. T.; Poon, R. Y. C. Cell Rep. 2018, 22, 1439–1450.

[20] Chang, Y.-G.; LiWang, A. npj Biol. Timing Sleep 2025, 2, 26.

[21] Terauchi, K.; Kitayama, Y.; Nishiwaki, T.; Miwa, K.; Murayama, Y.; Oyama, T.; Kondo, T. Proc. Natl. Acad. Sci. U.S.A. 2007, 104(41), 16377–16381.

[22] Frieden, C. J. Biol. Chem. 1970, 245(21), 5788–5799.

[23] Ainslie, G. R., Jr.; Shill, J. P.; Neet, K. E. J. Biol. Chem. 1972, 247, 7088–7096.

[24] Porter, L. L.; Looger, L. L. Proc. Natl. Acad. Sci. U.S.A. 2018, 115(23), 5968–5973.

[25] Chakravarty, D.; Porter, L. L. Annu. Rev. Biophys. 2026, 55, 17–37.

[26] John, C. W.; Swain, G. M.; Hausinger, R. P.; Proshlyakov, D. A. J. Phys. Chem. B 2019, 123, 7785–7793.

[27] Hoffmann, J. H.; Linke, K.; Graf, P. C. F.; Lilie, H.; Jakob, U. EMBO J. 2004, 23, 160–168.

[28] Graumann, J.; Lilie, H.; Tang, X.; Tucker, K. A.; Hoffmann, J. H.; Vijayalakshmi, J.; Saper, M.; Bardwell, J. C.; Jakob, U. Structure 2001, 9, 377–387.

[29] Degrossoli, A.; Müller, A.; Xie, K.; Schneider, J. F.; Bader, V.; Winklhofer, K. F.; Meyer, A. J.; Leichert, L. I. eLife 2018, 7, e32288.

[30] John, C. W.; Hausinger, R. P.; Proshlyakov, D. A. J. Am. Chem. Soc. 2019, 141, 15318–15326. doi:10.1021/jacs.9b07493.

