## Supplementary tables and simulation code for "When Does a Structural Switch Become Memory? Kinetic Assessment of Molecular Hysteresis and a Proposal for Bidirectional Measurements to Test Biological Function": checks.py

```
"""Independent arithmetic checks. Inputs are summary quantities, not raw trajectories."""
import numpy as np
from scipy.constants import R, physical_constants
from scipy.stats import spearmanr
from scipy.signal import lfilter
from scipy.optimize import minimize_scalar
F=physical_constants['Faraday constant'][0]
print('RT/F in V (294 K)',R*294/F)
k=np.array([3.5,7,11.5,16.])
lo=np.array([.15,.4,.6,.9])
hi=np.array([.2,.6,.9,1.1])
v=np.sqrt(lo*hi)
a=k@v/(k@k)
w=k*.02533/v
q=np.interp([407,338,415,389],[220,280,340,400,480,560],[.235,.426,.582,.681,.725,.748])
print('Table 3, v and Lambda',v,w)
print('mean, sample SD, upper/lower endpoint means',w.mean(),w.std(ddof=1),np.mean(k*.02533/hi),np.mean(k*.02533/lo))
print('slope, centered R2',a,1-sum((v-a*k)**2)/sum((v-v.mean())**2))
print('relative differences vs 0.419',np.array([.571,.711])/.419-1)
print('Table 4b, interpolation and residuals',q,w-q)
print('mean, sample SD, Pearson, Spearman',np.mean(w-q),(w-q).std(ddof=1),np.corrcoef(w,q)[0,1],spearmanr(w,q).statistic)
print('KaiB equilibrium 20, 30 C',.09/.45,.189/2.241)
print('S1 demand/total at 25, 30, 35 C',1+np.array([.916,1.038,.994])/1.4008)
print('Krd',np.exp(F*.31/(R*283.15))/100)
print('Table 6 percent of 310 mV',100*np.array([304,297,282.8,267.5,225.3])/310)
r=2*np.pi/(.00052*3600*np.array([.5,1,2,3.36,6,14,24]))
print('Table 7 frequency ratio, area',r,2*r/(1+r**2))
for t in [3.98,39.8]:
 z=np.exp(-t)
 print('Table 8 theta, endpoint, full, final 40%',t,z,(1-z)/t,(np.exp(-.6*t)-z)/(.4*t))
for t in [.000909*300,.00052*1800,.240*1]:
 print('Table 10 illustrative hold index, retained fraction',t,np.exp(-t))
def sweep(lam):
 x=np.linspace(-6,6,20001);q=1/(1+np.exp(-x));r=np.exp(-lam*.0006)
 a=lfilter([1-r],[1,-r],(q[1:]+q[:-1])/2)
 b=(1-a[-1])/(1+r**20000)
 y=np.r_[b,a+b*r**np.arange(1,20001)]
 return np.trapezoid(1-y[::-1]-y,x)
opt=minimize_scalar(lambda x:-sweep(x),bounds=(.01,1),method='bounded')
print('Sweep peak Lambda and A(.001)/Amax',opt.x,-sweep(.001)/opt.fun)
```
