## Supplementary tables and simulation code for "When Does a Structural Switch Become Memory? Kinetic Assessment of Molecular Hysteresis and a Proposal for Bidirectional Measurements to Test Biological Function": comparison.py

```
import matplotlib.pyplot as plt
import numpy as np
t,x,y,d,z,e=np.loadtxt('cycle.csv',skiprows=1,delimiter=',').T
fig,axs=plt.subplots(2,2,figsize=(7.2,5.3),layout='constrained')
def norm(v):return (v-v.min())/np.ptp(v)
for j,(a,title) in enumerate(zip(axs.flat,['a   Demand','b   Free KaiA','c   Demand loop','d   Sequestration loop'])):
 a.set_title(title,loc='left',fontsize=11,weight='bold',color='#18395a')
 for i,(u,v) in enumerate([(y,z),(d,e)]):
  a.plot(t if j<2 else norm(x),[u,1.4008-v,norm(u),norm(v)][j],color=['#00736c','#bc4925'][i],ls=['-','--'][i],lw=1.7,label=['Fold switch','Matched delay'][i])
 a.spines[['right','top']].set_visible(False);a.tick_params(labelsize=8)
 a.set_xlabel('Hours from phosphorylation peak' if j<2 else 'Normalized bound KaiB',fontsize=9)
 a.set_ylabel(['Demand (µM)','Free KaiA (µM)','Normalized demand','Normalized sequestration'][j],fontsize=9)
 if j<2:a.set(xticks=[0,6,12,18,24],xlim=(0,24))
 if j==0:a.axhline(1.4008,ls=':',color='#42536a',label='Total KaiA')
 if j>=2:a.plot([0,1],[0,1],':',color='#42536a',lw=.9)
axs[0,0].legend(fontsize=7,frameon=False,loc='upper center',ncol=3,columnspacing=.7,handlelength=1.6)
axs[0,0].set_ylim(.8,2.93)
fig.savefig('comparison.png',dpi=300)
```
