## Supplementary tables and simulation code for "When Does a Structural Switch Become Memory? Kinetic Assessment of Molecular Hysteresis and a Proposal for Bidirectional Measurements to Test Biological Function": figures.py

```
"""Generate Figs. 1–4 from stated parameters and summary values. No ODE fitting."""
import numpy as np
import matplotlib.pyplot as plt
navy='#18395a';teal='#00736c';red='#b34329'
plt.rcParams.update({'font.size':9.5,'axes.spines.top':False,'axes.spines.right':False,'axes.edgecolor':'#8d9dab','text.color':navy,'axes.labelcolor':navy})
def save(i):
 plt.tight_layout();plt.savefig('fig'+str(i)+'.png',dpi=300,bbox_inches='tight');plt.close()
import matplotlib.pyplot as plt
import numpy as np
from matplotlib.patches import FancyBboxPatch
fig=plt.figure(figsize=(396/72,370/72))
ax=fig.add_axes([0,0,1,1],xlim=(0,396),ylim=(370,0));ax.axis('off')
r,b,g,k='#cb1643','#006bbe','#008349','#182e40'
def txt(x,y,s,c=k,z=9,w='normal',ha='center'):
 ax.text(x,y,s,color=c,fontsize=z,fontweight=w,va='center',ha=ha)
def box(x,y,w,h,c,l=.8):
 ax.add_patch(FancyBboxPatch((x-w/2,y-h/2),w,h,boxstyle='round,pad=0,rounding_size=3',ec=c,fc='none',lw=l))
def arr(x,y,u,v,c,style='->'):
 ax.annotate('',xy=(u,v),xytext=(x,y),arrowprops=dict(arrowstyle=style,color=c,lw=1.35,shrinkA=0,shrinkB=0))
for y,s in [(9,'(a)  Conformational selection and the timescale ratio'),(148,'(b)  Linkage isomerization in a dinuclear Ru complex'),(270,'(c)  Three kinetic regimes during a sweep (schematic)')]:
 txt(6,y,s,k,9.6,'bold','left')
for y in [133,256]:ax.plot([4,392],[y,y],color='#bdc9d1',lw=.7)
for i,x in enumerate([54,342]):
 for y,s in [(39,'(X₂)'),(93,'(X₁)')]:
  box(x,y,67,19,'#627785');txt(x,y,'AB'[i]+s)
 for y,s in [(179,'Ru(III)'),(230,'Ru(II)')]:
  box(x,y,93,20,r);txt(x,y,s+['–SO','–OS'][i])
 arr(x,52,x,80,b,'->' if i else '<-')
 arr(x,193,x,216,b,'->' if i else '<-');txt(x+[-18,18][i],204,['−e⁻','+e⁻'][i],b)
arr(94,39,302,39,r);arr(302,93,94,93,r)
txt(198,28,'Structural conversion',r,8.5)
txt(198,55,'Input change',b,8.5)
txt(198,73,'The preferred conformation reverses',k,8.5)
txt(198,106,r'$\Lambda = k_{\mathrm{switch}} / \omega_{\mathrm{input}}$',k,11)
txt(198,122,'Structural relaxation rate / input-change rate',k,8)
arr(106,179,290,179,r);arr(290,230,106,230,r)
txt(198,166,'13 s⁻¹      ΔG° = −36 kJ/mol',r,8.6)
txt(198,244,'3.8 s⁻¹      ΔG° = −55 kJ/mol',r,8.6)
txt(198,197,'ΔΔG = 91 kJ/mol',k,9,'bold');txt(198,212,'Λ ≈ 0.96 at 0.100 V s⁻¹',k,8.5)
t=np.linspace(0,2*np.pi,400)
for x,s,c,a,ph,l in [(68,'Λ ≪ 1',g,0,0,'Nearly frozen'),(198,'Λ ∼ 1',r,15,.94,'A loop can appear'),(328,'Λ ≫ 1',b,16,.085,'Near equilibrium')]:
 box(x,325,123,84,'#ccd6dc',.6);txt(x,296,s,c,10,'bold')
 ax.plot(x+39*np.cos(t),325-a*np.cos(t-ph),lw=1.55,c=c)
 txt(x,354,l,c,8.3)
fig.savefig('fig1.png',dpi=432)
fig.savefig('Figure_1.pdf')
plt.close()

fig,ax=plt.subplots(figsize=(6.35,3.2))
x=np.array([3.5,7,11.5,16]);lo=np.array([.15,.4,.6,.9]);hi=np.array([.2,.6,.9,1.1]);y=(lo*hi)**.5
for k,c,l in [(.06319475,teal,'Fit to geometric midpoints'),(1.75*.02533,navy,'Triple-mutant rate scan')]:ax.plot([0,18],[0,k*18],color=c,label=l)
ax.errorbar(x,y,xerr=[.5,.5,.5,1],yerr=[y-lo,hi-y],fmt='o',capsize=3,color=red,label='Four mutants')
ax.set(xlabel='Ferrous ligand-return rate (s⁻¹)',ylabel='Threshold sweep rate (V s⁻¹)',xlim=(0,18),ylim=(0,1.2));ax.legend(frameon=False);save(2)
fig,ax=plt.subplots(figsize=(6.5,3.95));ax.set_xscale('log');ax.axvline(1,color='#abc1c3',ls='--',zorder=0)
names=['RfaH (CTD)','Free KaiB','Glucokinase','XCL1','Ru complex','Bound KaiB','Cytochrome c · electrode','Cytochrome c · respiratory','Mad2']
for i,(v,m) in enumerate(zip([11.1,8.56,8.48,1.8,.96,.917,.419,.1,.020],['s','o','D','s','o','s','o','s','s'])):
 c={'o':teal,'s':navy,'D':red}[m]
 ax.errorbar(v,8-i,xerr=.065 if i==6 else None,color=c,fmt=m,mfc='white' if i in [0,2,3,7] else c,capsize=4,ms=6)
 ax.text(1.43*v,8-i,['11.1','8.56','8.48','1.80','0.96','0.917','0.419','≈0.1','0.020'][i],va='center')
ax.set(xlim=(.01,34),ylim=(-.6,8.65),yticks=range(9),yticklabels=names[::-1],xlabel='Protocol-specific ratio Λ (log scale)')
ax.grid(axis='y',alpha=.15);save(3)
fig,(a,b)=plt.subplots(1,2,figsize=(7,3.35),gridspec_kw={'width_ratios':[1.25,1]})
for filename,col,lab,m in [('S2_fit.csv',teal,'Bypass weight','o'),('S3_fit.csv',red,'Effective coefficient','s')]:
 data=np.loadtxt(filename,delimiter=',',skiprows=1)
 x,y=data[:,0 if m=='o' else 1],data[:,-1]
 ax=a if m=='o' else b
 ax.axhline(1,c='#65767a',ls='--',lw=1)
 ax.plot(x,y,color=col,marker=m,ms=6,lw=1.5);ax.set_xticks(x)
 ax.set_ylim(.93,1.08);ax.set_yticks([.94,.97,1,1.03,1.06])
 ax.set_xlabel('Bypass weight' if m=='o' else 'Sequestration coefficient')
 ax.set_title('a    Varying $f_{byp}$' if m=='o' else 'b    Varying $n_{seq}$',loc='left',fontweight='bold',fontsize=11)
 for j,(xx,yy) in enumerate(zip(x,y)):ax.annotate(f'{yy:.3f}',(xx,yy),xytext=(0,13 if j%2==0 else -15),textcoords='offset points',ha='center',color=col,fontsize=8.5)
 ax.margins(x=.1)
a.set_ylabel('Period ratio  $Q_{10}$')
save(4)
```
