## Supplementary tables and simulation code for "When Does a Structural Switch Become Memory? Kinetic Assessment of Molecular Hysteresis and a Proposal for Bidirectional Measurements to Test Biological Function": fit.py

```
from reproduce import *
from scipy.optimize import brentq
def fit(arg):
 f,n,lo,hi=arg
 A=brentq(lambda x:cycle(30,x,f,n)-24,lo,hi,xtol=1e-7)
 return row([f,n,A])
if __name__=='__main__':
 with Pool(4) as pool:
  rows=pool.map(fit,[(f,8,1.29,1.5) for f in (1,1.15,1.3,1.45,1.6)]+[(1.3,n,a,a+.06) for n,a in [(6,1.14),(7,1.26),(9,1.48),(10,1.58)]])
  for name,rs in [('S2_fit',rows[:5]),('S3_fit',[rows[5],rows[6],rows[2],*rows[7:]])]:save(name,'f_byp n_seq A_uM T30 T25 T35 Q10',rs)
```
