## Supplementary tables and simulation code for "When Does a Structural Switch Become Memory? Kinetic Assessment of Molecular Hysteresis and a Proposal for Bidirectional Measurements to Test Biological Function": README.md

# Numerical supplement

**When Does a Structural Switch Become Memory?
Kinetic Assessment of Molecular Hysteresis and a Proposal for Bidirectional
Measurements to Test Biological Function**

Mitsuru Sano, Professor Emeritus, Nagoya University

Start with `Supplementary_Tables.pdf`, which contains Tables S1–S4 and Figure S1.
Every calculation described here is a model output. No new experiments were
performed, and no experimental data were re-analysed: all experimental values are
written into the source as literals, with their provenance given in
`supplementary_code/README.md`, Section 3.

This archive has two parts.

| Part | Contents | Produces |
|---|---|---|
| Top level | `reproduce.py`, `fit.py`, `verify.py`, `figures.py`, `comparison.py`, `checks.py`, `supp.py` and the CSV files | Tables S1–S4, Figure S1, and Figures 1–4 of the manuscript |
| `supplementary_code/` | The model solvers: cytochrome *c*, KaiABC, TauD, Hsp33, the waveform comparison, and the systems that fell outside the framework | The model calculations reported in Sections 2–8 |

`supplementary_code/README.md` documents the solvers in detail, including the
sources of every experimental literal, what each script corresponds to in the
manuscript, the expected output of each script, and the points on which the archived
values and the manuscript differ.

---

## 1. Requirements

Python 3.12 or later. The versions used for the new runs are in `requirements.txt`;
`supplementary_code/requirements.txt` records the versions used for the archived
runs. Either set works for both parts.

```
python -m pip install -r requirements.txt
```

No compiler, no GPU and no network access are required.

## 2. How to run

From this directory, in order:

```
python reproduce.py      # one-cycle trajectories and the saturation audit -> S1.csv, cycle.csv
python fit.py            # Brent fits of total KaiA -> S2_fit.csv, S3_fit.csv, scan6.csv
python verify.py         # audits the earlier evaluation window -> verify.txt
python figures.py        # Figures 1-4 of the manuscript
python comparison.py     # matched controls -> controls.csv, Figure S1
python checks.py         # arithmetic checks on the summary values -> checks.txt
python supp.py           # writes the supplementary tables as a Word file
```

`reproduce.py` and `fit.py` use four worker processes; the order of their log lines
may vary. Export the Word file written by `supp.py` to PDF with LibreOffice to
regenerate `Supplementary_Tables.pdf`.

The solvers are run separately. Each script in `supplementary_code/` is run from the
directory that contains it, takes no arguments, and prints to standard output:

```
cd supplementary_code && sh run_all.sh 2>&1 | tee run.log
```

That takes roughly 40–55 minutes on one core.

## 3. Evaluation conventions

**One complete cycle.** Section 2.5 of the manuscript evaluates the period, the
phase lag, the saturation fraction and the loop area over exactly one peak-to-peak
interval of total KaiC phosphorylation, with peak times refined by local quadratic
interpolation and the cycle resampled on 20,000 equal subintervals. A fixed trailing
window of 100 h spans 4.17 periods at the baseline and therefore weights some phases
more heavily than others. `verify.py` reports what the earlier 500–600 h window gives
(62.45 %, 60.12 %, 60.76 % at 25, 30 and 35 °C) so that the difference from the
reported fractions (59.3 %, 58.5 %, 57.5 %) can be checked directly.

**The scripts in `supplementary_code/` predate this convention** and use a fixed
trailing window. The affected values, and the size of each difference, are listed in
Section 5 of `supplementary_code/README.md`. The manuscript marks the two paragraphs
that still carry those values (Sections 2.4 and 4.3).

**Matched controls.** In `controls.csv`, the delay control maps bound KaiB onto the
same demand range as the explicit model before the common upper limit is applied, so
that the two differ only in the shape and timing of the demand. The primary control
uses the full peak lag, 1.99528 h. The second uses a rounded 2 h delay and exists
only to test the effect of that rounding; on a 0.01 h grid the two coincide, and
distinguishing them requires the interpolated lag. Percentage differences use the
delay as denominator. Differences in saturation time are stated in percentage points.

## 4. File-by-file

| File | Contents |
|---|---|
| `Supplementary_Tables.pdf` | Tables S1–S4 and Figure S1 |
| `S1.csv` | One peak-to-peak cycle at the fixed baseline, 1.4008 µM total KaiA. The last column is an audit comparing the last 100 h of an 800 h run. |
| `S2_fit.csv` | Table S2: bypass weight at a fixed sequestration coefficient of 8 |
| `S3_fit.csv` | Table S3: sequestration coefficient at a fixed bypass weight of 1.30 |
| `scan6.csv` | A 0.02 µM scan of total KaiA at coefficient 6. `nan` means the amplitude or peak criterion was not met; the oscillatory branch ends near 1.72 µM. |
| `baseline.csv` | A check on Table 1 of the manuscript |
| `cycle.csv` | Time relative to a phosphorylation maximum, then concentrations in µM |
| `controls.csv` | Table S4: the matched controls for the KaiA readout |
| `previous2.csv`, `previous3.csv` | Audits of the earlier concentration settings; not used for the new tables |
| `verify.txt` | Output of `verify.py`: the earlier window, and an extended 1,100 h test at coefficient 6 |
| `checks.txt` | Output of `checks.py` |

In this monomer model the code's `NSEQ` (8 at the baseline) sets the KaiA demand.
Periods span the last two phosphorylation maxima before 800 h. At coefficient 6,
total KaiA values of 1.16 and 1.18 µM bracket the 24 h root, and a separate 1,100 h
simulation at the fitted concentration of 1.171765 µM gave a mean period of 24.00 h
over the final quarter of the run. No uniqueness is claimed for any fit.

## 5. Scope

The new runs cover the KaiABC comparisons in Tables S1–S4 and Figures 1–4. They do
not re-run the cytochrome *c*, TauD, Hsp33 or waveform analyses; those remain in
`supplementary_code/`, which also states what each of them does and does not
establish. In particular:

- The TauD four-state model reproduces 297.0 mV against the observed 298 mV, but its
  two conformer potentials were estimated by the original authors to account for that
  observation. The agreement is a consistency check, not an independent test.
- The cytochrome *c* model overestimates the experimental threshold: the triple-mutant
  rate scan lies about 36 % above the interval-based experimental mean and the
  four-mutant simulation about 70 % above it, and all four residuals in Table 4b have
  the same sign. Running the code reproduces that bias; it does not remove it.
- The Hsp33 loop is an exploratory prediction from a single-relaxation approximation.
  The rate constant was measured for dissociation after reduction, in one direction
  only.
- The delay control reuses the simulated binding trajectory and the demand range of
  the explicit model. It tests whether a loop alone identifies the mechanism. It
  cannot establish how an alternative oscillator would respond to perturbation.

## 6. License

Released for the purpose of verifying and extending the results of the paper.
Please cite the paper if you use it.
