## Supplementary tables and simulation code for "When Does a Structural Switch Become Memory? Kinetic Assessment of Molecular Hysteresis and a Proposal for Bidirectional Measurements to Test Biological Function": reproduce.py

```
import sys,os
sys.path.insert(0,'supplementary_code/kaib')
import kaib_model as m
import numpy as np
from scipy.signal import find_peaks
import csv
from multiprocessing import Pool
def cycle(T,A=1.4008,f=1.3,n=8,full=False):
 m.NSEQ=n
 a,b=2.1**((T-20)/10),5.7**((T-20)/10)
 p=m.base_params(KaiA=A,fbyp=f,kgfF=.09*a,kgfB=.09*a,kfgF=.36*b,kfgB=.009*b)
 t,y=m.simulate(p,800,80001)
 z=m.phospho(y,p)
 if np.ptp(z[60000:])<.02:return np.nan
 pk=find_peaks(z,prominence=.25*np.ptp(z[60000:]))[0];pk=pk[pk>=60000]
 if len(pk)<3:return np.nan
 def peak(v,i):return i+.5*(v[i-1]-v[i+1])/(v[i-1]-2*v[i]+v[i+1])
 start,end=peak(z,pk[-2:]);P=(end-start)*.01
 if not full:return P
 u=np.linspace(start,end,20001);grid=np.arange(len(z))
 S,x,q=y[2:5];B=(x+q)*S;D=n*q*S
 X,Y=[np.interp(u,grid,v) for v in [B,D]]
 X[-1]=X[0];Y[-1]=Y[0]
 def norm(v):return (v-v.min())/np.ptp(v)
 def sat(v):
  h=v-A;idx=np.where((h[:-1]>=0)!=(h[1:]>=0))[0];r=idx-h[idx]/(h[idx+1]-h[idx]);assert len(r)==2
  w=(r[1]-r[0])/20000
  return 100*(1-w if h[0]>=0 else w)
 def area(v):return abs(np.trapezoid(norm(v),norm(X)))
 def last(v):return peak(v,find_peaks(v,prominence=.25*np.ptp(v[60000:]))[0][-1])
 lag=((last(D)-last(B))*.01+P/2)%P-P/2
 print(T,P,lag,sat(Y),100*np.mean(D[-10000:]>=A),A-max(Y),max(Y)/A,flush=True)
 if T==30:
  with open('controls.csv','w') as file:
   w=csv.writer(file);w.writerow(['model','lag_h','demand_area','bounded_area','saturation_pct'])
   for name,tau in [('switch',lag),('delay',lag),('delay2',2.),('instant',0.)]:
    d=Y if name=='switch' else min(Y)+np.ptp(Y)*np.interp(((u-start)*.01-tau)%P,(u-start)*.01,norm(X))
    w.writerow([name,tau,area(d),area(np.minimum(d,A)),sat(d)])
    if name=='delay':np.savetxt('cycle.csv',np.c_[(u-start)*.01,X,Y,d,np.minimum(Y,A),np.minimum(d,A)],delimiter=',',header='time_h,bound_uM,demand_uM,delay_uM,sequestered_uM,delay_bounded_uM',comments='')
 return [T,P,A-max(Y),sat(Y),max(Y)/A,100*np.mean(D[-10000:]>=A)]
def row(args):
 f,n,A=args
 p,q,r=[cycle(t,A,f,n) for t in (30,25,35)]
 print(f,n,A,p,q,r,q/r,flush=True)
 return [f,n,A,p,q,r,q/r]
def scan(A):return [A,cycle(30,A,1.3,6)]
def save(name,header,rows):
 with open(name+'.csv','w') as file:
  w=csv.writer(file);w.writerow(header.split());w.writerows(rows)
if __name__=='__main__':
 with Pool(4) as pool:
  save('S1','T_C period_h min_balance_uM saturation_pct peak_ratio last100h_pct',[cycle(T,full=True) for T in (25,30,35)])
  rows=pool.map(row,[(f,8,A) for f,A in zip([1,1.15,1.3,1.45,1.6],[1.3221,1.3625,1.4003,1.4373,1.4724])]+[(1.3,n,A) for n,A in zip([7,9,10],[1.2887,1.5076,1.6122])]+[(1.3,8,1.4008)])
  for name,rs in [('previous2',rows[:5]),('previous3',[rows[5],rows[2],*rows[6:8]]),('baseline',rows[-1:])]:save(name,'f_byp n_seq A_uM T30 T25 T35 Q10',rs)
  save('scan6','A_uM period_h',pool.map(scan,np.linspace(1,1.9,46)))
```
