## Supplementary tables and simulation code for "When Does a Structural Switch Become Memory? Kinetic Assessment of Molecular Hysteresis and a Proposal for Bidirectional Measurements to Test Biological Function": supp.py

```
from docx import Document
from docx.shared import Pt,Mm,RGBColor
from docx.oxml import OxmlElement
from docx.oxml.ns import qn
import csv, re, pathlib
d=Document()
sec=d.sections[0];sec.page_width=Mm(210);sec.page_height=Mm(297);sec.left_margin=sec.right_margin=Mm(19);sec.top_margin=Mm(17);sec.bottom_margin=Mm(15)
navy='153B55';teal='006D69'
def tx(a,t,size,c,b):
 r=a.add_run(t);r.font.name='Liberation Sans';r.font.size=Pt(size);r._element.rPr.rFonts.set(qn('w:eastAsia'),'Noto Sans CJK JP');r.bold=b;r.font.color.rgb=RGBColor.from_string(c)
def p(t,size=10.5,c=navy,b=False):
 a=d.add_paragraph();a.paragraph_format.space_after=Pt(6);a.paragraph_format.line_spacing=Pt(size*1.45);tx(a,t,size,c,b)
def h(t):p(t,12,teal,True)
def table(rows):
 t=d.add_table(rows=0,cols=len(rows[0]))
 for i,row in enumerate(rows):
  for cell,v in zip(t.add_row().cells,row):
   sh=OxmlElement('w:shd');sh.set(qn('w:fill'),navy if not i else ('E7F3F3' if i%2 else 'F4F7F9'));cell._tc.get_or_add_tcPr().append(sh)
   a=cell.paragraphs[0];a.paragraph_format.space_before=Pt(3);a.paragraph_format.space_after=Pt(3);a.paragraph_format.line_spacing=Pt(12);tx(a,v,9,'FFFFFF' if not i else navy,not i)
 p('',3)
def title(n,t):
 if n>1:d.add_page_break()
 p('MOLECULAR HYSTERESIS     /     19 DECEMBER 2026                                        %02d'%n,9,teal,True)
 p(t,17,navy,True)
import numpy as np
def arr(n):return np.loadtxt(n+'.csv',delimiter=',',skiprows=1)
title(1,'KaiABC kinetics and temperature compensation')
p('When Does a Structural Switch Become Memory?   /   Mitsuru Sano',11,teal,True)
h('Table S1. Saturation over one complete cycle')
table([['Temp. (°C)','Period (h)','Min. ΔA (µM)','Saturated (%)','Peak / total']]+[[f'{a:.0f}',f'{b:.3f}',f'{c:.3f}',f'{d:.1f}',f'{e:.3f}'] for a,b,c,d,e,_ in arr('S1')])
p('ΔA is total KaiA minus demand before capping. Saturation is the fraction of time with ΔA ≤ 0. The last column gives peak demand divided by total KaiA. The baseline uses 1.4008 µM total KaiA, bypass weight 1.30 and sequestration coefficient 8.',10)
for j,lab in enumerate(['Bypass weight at a fixed coefficient of 8','Sequestration coefficient at a fixed bypass weight of 1.30']):
 h(f'Table S{j+2}. '+lab)
 table([['Weight' if not j else 'Coefficient','KaiA (µM)','T₃₀ (h)','T₂₅ (h)','T₃₅ (h)','Q₁₀']]+[[f'{r[0]:.2f}' if not j else str(int(r[1])),f'{r[2]:.6f}',*[f'{x:.3f}' for x in r[3:6]],f'{r[6]:.4f}'] for r in arr(f'S{j+2}_fit')])
p('At each setting, Brent’s method adjusts total KaiA until the period is 24 h at 30 °C. The same concentration is used at 25 and 35 °C. Q₁₀ is the ratio of the unrounded periods at 25 and 35 °C. The shared fit at 1.400809 µM agrees with the rounded baseline in Table S1.',10)
p('Periods span the last two phosphorylation maxima before 800 h. For coefficient 6, total KaiA values of 1.16 and 1.18 µM bracket the root. A separate 1,100 h simulation at the fitted concentration gave a mean period of 24.00 h over the final quarter of the run.',10)
title(2,'Matched controls for the KaiA readout')
h('Table S4. One cycle at 30 °C and 1.4008 µM total KaiA')
rows=list(csv.reader(open('controls.csv')))[1:]
table([['Readout','Lag (h)','Demand area','Bounded area','Saturated (%)']]+[[lab,f'{float(r[1]):.4f}',f'{float(r[2]):.4f}',f'{float(r[3]):.4f}',f'{float(r[4]):.2f}'] for r,lab in zip(rows,['Fold switch','Matched delay','Fixed delay','Instantaneous'])])
p('The lag is measured for demand. Each control maps bound KaiB to the same demand range as the explicit model before applying the common upper limit. The fixed 2 h delay tests rounding of the lag. Each area uses the unit range of its own output.',10)
d.add_picture('comparison.png',width=Mm(167))
p('Figure S1. The fold switch and its matched delay over the same cycle. The dotted line in (a) denotes the supply limit. In (b), free KaiA remains zero for 58.47% versus 51.33% of the cycle. The diagonal in (c) and (d) is a visual reference for equal normalized coordinates. The capped instantaneous control follows a single-valued curve with zero enclosed area.',10)
p('The explicit loop is smaller by 5.77% for demand and 5.55% after capping, using the matched delay as denominator. The 7.13 percentage point difference in saturation duration is conditional on the imposed amplitude and a zero detection threshold.',10)
d.save('Supplementary_Tables.docx')
```
