## Supplementary tables and simulation code for "When Does a Structural Switch Become Memory? Kinetic Assessment of Molecular Hysteresis and a Proposal for Bidirectional Measurements to Test Biological Function": convergence.py

```
"""Grid dependence of the threshold sweep rate (paper Section 2.2).

Refines the time and space grids and reports Lambda_th at each setting.
"""
import numpy as np, cvsim
from cv_core import lys_peak_metric
from scipy.optimize import brentq
F,R,T=96485.0,8.314,294.0
def vth(nt,nx,crit=0.0,lo=0.02,hi=60.0):
    f=lambda v: lys_peak_metric(v,16.0,nt=nt,nx=nx)-crit
    if f(hi)<=0: return np.nan
    for _ in range(14):
        mid=np.sqrt(lo*hi)
        if f(mid)>0: hi=mid
        else: lo=mid
    return np.sqrt(lo*hi)
print(' nt      nx     v_th(V/s)   Λ_th')
base=None
for nt,nx in [(30000,400),(60000,600),(120000,800),(240000,1200)]:
    v=vth(nt,nx); lam=16.0*R*T/(F*v)
    d='' if base is None else f'  (difference from the coarsest grid {100*(lam-base)/base:+.1f} %)'
    if base is None: base=lam
    print(f'{nt:7d} {nx:6d}  {v:9.4f}  {lam:7.4f}{d}')
```
