## Supplementary tables and simulation code for "When Does a Structural Switch Become Memory? Kinetic Assessment of Molecular Hysteresis and a Proposal for Bidirectional Measurements to Test Biological Function": criterion_sensitivity.py

```
"""Sensitivity of the threshold index to the peak-detection criterion (paper Section 2.2).

Reproduces the table of mean Lambda_th, its relative scatter, and the R^2 of the
through-origin regression v_th = a * k_bII, for criterion values P = 0 ... 1e-2.
"""
import numpy as np
from cv_core import lys_peak_metric
RTF=8.314*294/96485
V=[('K79G',dict(kfIII=8.4,kbIII=0.106,E_H=0.262,E_L=-0.145),3.5),
   ('T49V/K79G',dict(kfIII=2.0,kbIII=0.061,E_H=0.197,E_L=-0.141),7.0),
   ('T78V/K79G',dict(kfIII=4.1,kbIII=0.060,E_H=0.275,E_L=-0.140),11.5),
   ('T49V/T78V/K79G',dict(kfIII=300.,kbIII=0.113,E_H=0.200,E_L=-0.140),16.0)]
def vth(kb,p,crit):
    lo,hi=0.02,60.0
    if lys_peak_metric(hi,kb,**p)<=crit: return np.nan
    for _ in range(13):
        mid=np.sqrt(lo*hi)
        if lys_peak_metric(mid,kb,**p)>crit: hi=mid
        else: lo=mid
    return np.sqrt(lo*hi)
print(f'{"P":>8}{"mean Lam":>11}{"s.d.":>9}{"rel.scatter":>12}'
      f'{"R2 (origin)":>12}{"R2 (Pearson)":>14}')
for crit in (0.0,1e-4,1e-3,5e-3,1e-2):
    lam=[];vs=[];kbs=[]
    for nm,p,kb in V:
        v=vth(kb,p,crit)
        if np.isfinite(v): lam.append(kb*RTF/v); vs.append(v); kbs.append(kb)
    if len(lam)<4: print(f'{crit:8.0e}  some variants have no definable threshold'); continue
    lam=np.array(lam); vs=np.array(vs); kbs=np.array(kbs)
    # R^2 of the regression through the origin, v_th = a * k_bII (no intercept),
    # with the centred total sum of squares, as used in the paper.
    a = (kbs*vs).sum()/(kbs*kbs).sum()
    res = vs - a*kbs
    r2 = 1.0 - (res**2).sum()/((vs-vs.mean())**2).sum()
    r2_pearson = np.corrcoef(kbs,vs)[0,1]**2
    print(f'{crit:8.0e}{lam.mean():11.3f}{lam.std(ddof=1):9.3f}'
          f'{100*lam.std(ddof=1)/lam.mean():11.1f}%{r2:12.4f}{r2_pearson:14.4f}')
```
