## Supplementary tables and simulation code for "When Does a Structural Switch Become Memory? Kinetic Assessment of Molecular Hysteresis and a Proposal for Bidirectional Measurements to Test Biological Function": cv_core.py

```
import numpy as np
from scipy.signal import find_peaks
import cvsim

def anodic_branch(E, i, ncyc=2):
    """second cycle, anodic (returning) half"""
    n=len(E); q=n//(2*ncyc)
    s=slice(3*q, 4*q)          # 2nd cycle, second half = anodic
    return E[s], i[s]

def lys_peak_metric(v, kbII, nt=60000, nx=600, **kw):
    """prominence of the anodic peak near E_L, normalised by the cathodic peak"""
    E,iH,iL,dt = cvsim.simulate(v, kbII=kbII, nt=nt, nx=nx, **kw)
    it = iH+iL
    Ea, ia = anodic_branch(E, it)
    EL = kw.get('E_L', -0.140)
    m = (Ea > EL-0.12) & (Ea < EL+0.14)
    if m.sum() < 20: return 0.0
    y = ia[m]
    pk,props = find_peaks(y, prominence=1e-6)
    cath = abs(it.min())
    if len(pk)==0: return 0.0
    return float(props['prominences'].max()/cath)

if __name__ == '__main__':
    print('=== Triple variant (k_bII = 16 /s): dependence on sweep rate ===')
    print(f'{"v (V/s)":>9} {"prominence of the Lys oxidation peak":>38}')
    for v in [0.1,0.2,0.3,0.5,0.7,1.0,1.5,2.0,3.0,5.0,10.0,20.0]:
        print(f'{v:9.2f} {lys_peak_metric(v,16.0):22.4f}')
```
