## Supplementary tables and simulation code for "When Does a Structural Switch Become Memory? Kinetic Assessment of Molecular Hysteresis and a Proposal for Bidirectional Measurements to Test Biological Function": cvsim.py

```
"""
Diffusional cyclic voltammetry of a SQUARE SCHEME (redox-linked ligand switch)
Parameters from Reik, Rickett, Hoke & Pletneva, Inorg. Chem. 2025, 64, 11966,
Figure S10B:  E_low = -140 mV, E_high = +200 mV, kbIII = 0.113 /s, kbII = 16 /s,
              k0 = 0.025 cm/s, D = 8.0e-7 cm^2/s, [protein] = 135 uM.

        OH  + e-  <->  RH          E_H  (high-potential species, +200 mV)
         ^ kbIII | kfIII                ^ kfII | kbII
        OL  + e-  <->  RL          E_L  (Lys-ligated, -140 mV)

  ferric : OH --kfIII--> OL ,  OL --kbIII--> OH   (Met/H2O -> Lys is fast)
  ferrous: RL --kbII-->  RH ,  RH --kfII-->  RL   (Lys -> Met is the slow step
                                                   that must be outrun by the sweep)
Explicit FD diffusion + exact (analytic) homogeneous relaxation per step.
"""
import numpy as np

F, Rg, T = 96485.0, 8.314, 294.0
f = F/(Rg*T)


def relax(cA, cB, kAB, kBA, dt):
    """exact solution of A <-> B over dt (conserves cA+cB)"""
    k = kAB + kBA
    if k*dt < 1e-12:
        return cA, cB
    S = cA + cB
    Aeq = S*kBA/k
    e = np.exp(-k*dt)
    nA = Aeq + (cA - Aeq)*e
    return nA, S - nA


def simulate(v, E_H=0.200, E_L=-0.140, kfIII=300.0, kbIII=0.113,
             kfII=0.0, kbII=16.0, k0=0.025, alpha=0.5, D=8.0e-7,
             C=135e-9, A=0.02, Ei=0.45, Esw=-0.35, ncyc=2,
             nt=120000, nx=800):
    span = abs(Ei - Esw)
    t_tot = ncyc*2*span/v
    dt = t_tot/nt
    xmax = 6.0*np.sqrt(D*t_tot)
    dx = xmax/nx
    lam = D*dt/dx**2
    assert lam < 0.5, f'unstable lam={lam}'

    Keq3 = kfIII/kbIII
    cOH = np.full(nx, C/(1+Keq3))
    cOL = np.full(nx, C*Keq3/(1+Keq3))
    cRH = np.zeros(nx)
    cRL = np.zeros(nx)

    tt = np.arange(nt)*dt
    seg = span/v
    ph = (tt % (2*seg))/seg
    Ep = np.where(ph <= 1.0, Ei - span*ph, Esw + span*(ph-1.0))

    iH = np.zeros(nt); iL = np.zeros(nt)
    aD = D/dx
    for n in range(nt):
        # homogeneous ligand switching (exact)
        cOH, cOL = relax(cOH, cOL, kfIII, kbIII, dt)
        cRL, cRH = relax(cRL, cRH, kbII, kfII, dt)
        # diffusion
        for c in (cOH, cOL, cRH, cRL):
            c[1:-1] += lam*(c[2:] - 2.0*c[1:-1] + c[:-2])
            c[-1] = c[-2]
        E = Ep[n]
        for cO, cR, E0, store in ((cOH, cRH, E_H, iH), (cOL, cRL, E_L, iL)):
            kred = k0*np.exp(-alpha*f*(E-E0))
            kox  = k0*np.exp((1-alpha)*f*(E-E0))
            J = (kred*cO[1] - kox*cR[1])/(1.0 + (kred+kox)/aD)   # mol/cm2/s, >0 = reduction
            cO[0] = max(cO[1] - J/aD, 0.0)
            cR[0] = max(cR[1] + J/aD, 0.0)
            store[n] = -F*A*J*1e6                                # uA, reduction negative
    return Ep, iH, iL, dt
```
