## Supplementary tables and simulation code for "When Does a Structural Switch Become Memory? Kinetic Assessment of Molecular Hysteresis and a Proposal for Bidirectional Measurements to Test Biological Function": ddG_scan.py

```
"""Does the threshold index depend on the thermodynamics of the scheme?

Varies only E_L, hence Delta-Delta-G, with every other parameter fixed
(paper Sections 2.3 and 3.2).
"""
import numpy as np
from lambda_law import find_threshold
# The simulation itself runs at 294 K (see cvsim.py); the same temperature is
# used here for RT and for the conversion to the dimensionless threshold.
F,R,T=96485.0,8.314,294.0
EH=0.200
print(' ΔE(V)  ΔΔG(kJ/mol)   kbII(/s)   v_th(V/s)    Λ_th')
rows=[]
# E_L values spanning the scan of Section 2.3. Outside roughly
# ddG = 21-54 kJ/mol the two peaks do not separate and no threshold is defined;
# such points are flagged rather than reported as a threshold.
for EL in [0.05,-0.02,-0.08,-0.140,-0.20,-0.28,-0.36,-0.46,-0.60]:
    dd=F*(EH-EL)/1000.0
    for kb in (16.0,):
        v=find_threshold(kb,E_L=EL)
        lam=kb*R*T/(F*v) if np.isfinite(v) else np.nan
        # A threshold at the very edge of the search interval 0.02-60 V/s means
        # the peak never separates (low ddG) or never appears (high ddG).
        edge = (not np.isfinite(v)) or v < 0.03 or v > 50.0
        if edge:
            print(f' {EH-EL:.3f}   {dd:8.1f}    {kb:6.1f}   {"-":>8}   {"not definable":>13}')
            rows.append((dd,np.nan))
        else:
            print(f' {EH-EL:.3f}   {dd:8.1f}    {kb:6.1f}   {v:8.3f}   {lam:8.3f}')
            rows.append((dd,lam))
r=np.array(rows); ok=np.isfinite(r[:,1])
print(f'\nLambda_th ranges {r[ok,1].min():.3f} to {r[ok,1].max():.3f}'
      f'   (a factor of {r[ok,1].max()/r[ok,1].min():.2f})'
      f'   while ddG ranges {r[ok,0].min():.0f} to {r[ok,0].max():.0f} kJ/mol'
      f'   (a factor of {r[ok,0].max()/r[ok,0].min():.1f})')
```
