## Supplementary tables and simulation code for "When Does a Structural Switch Become Memory? Kinetic Assessment of Molecular Hysteresis and a Proposal for Bidirectional Measurements to Test Biological Function": lambda_law.py

```
import os
import numpy as np, json
from cv_core import lys_peak_metric

def find_threshold(kbII, lo=0.02, hi=60.0, tol=0.04, **kw):
    """smallest scan rate at which the Lys anodic peak exists"""
    if lys_peak_metric(hi, kbII, **kw) <= 0: return np.nan
    if lys_peak_metric(lo, kbII, **kw) > 0:  return lo
    for _ in range(12):
        mid = np.sqrt(lo*hi)
        if lys_peak_metric(mid, kbII, **kw) > 0: hi = mid
        else: lo = mid
        if hi/lo < 1+tol: break
    return float(np.sqrt(lo*hi))

if __name__ == '__main__':
    RTF = 8.314*294/96485
    print('Threshold sweep rate as k_bII alone is varied (all other parameters fixed at the triple-variant values)')
    print(f'{"kbII (/s)":>10} {"v_th (V/s)":>14} {"v_th/(kbII*RT/F)":>18}')
    out={}
    for kb in [2.0, 3.5, 7.0, 11.5, 16.0, 32.0, 64.0]:
        vt = find_threshold(kb)
        out[kb]=vt
        print(f'{kb:10.1f} {vt:16.3f} {vt/(kb*RTF):18.2f}')
    json.dump(out, open(os.path.join(os.path.dirname(os.path.abspath(__file__)),'thresholds.json'),'w'))

    # Lambda at the threshold, printed directly so that the value quoted in
    # Section 3.1 of the paper can be checked without re-deriving it.
    import statistics as _st
    _lam = [kb*RTF/vt for kb, vt in out.items()]
    print(f'\n  Lambda_th = {_st.mean(_lam):.4f} +- {_st.stdev(_lam):.4f}'
          f'  (sample s.d. over {len(_lam)} points,'
          f' relative scatter {100*_st.stdev(_lam)/_st.mean(_lam):.1f}%)')
```
