## Supplementary tables and simulation code for "When Does a Structural Switch Become Memory? Kinetic Assessment of Molecular Hysteresis and a Proposal for Bidirectional Measurements to Test Biological Function": variants.py

```
import numpy as np
from lambda_law import find_threshold
RTF = 8.314*294/96485

# Reik 2025 Table 2 & 4 ; E_Lys from Deng 2019 Table 4
V = [
 ('K79G',           dict(kfIII=8.4,  kbIII=0.106, E_H=0.262, E_L=-0.145), 3.5),
 ('T49V/K79G',      dict(kfIII=2.0,  kbIII=0.061, E_H=0.197, E_L=-0.141), 7.0),
 ('T78V/K79G',      dict(kfIII=4.1,  kbIII=0.060, E_H=0.275, E_L=-0.140), 11.5),
 ('T49V/T78V/K79G', dict(kfIII=300., kbIII=0.113, E_H=0.200, E_L=-0.140), 16.0),
]
print(f'{"variant":>17} {"k_bII":>7} {"predicted by the law":>22} {"computed individually":>23}')
for nm, p, kb in V:
    law = 1.75*kb*RTF
    sim = find_threshold(kb, **p)
    print(f'{nm:>17} {kb:6.1f} {law:13.2f} {sim:10.2f}')
```
