## Supplementary tables and simulation code for "When Does a Structural Switch Become Memory? Kinetic Assessment of Molecular Hysteresis and a Proposal for Bidirectional Measurements to Test Biological Function": fig1_en.py

```
"""Fig. 1 原理：二重正方形スキームと判定基準 Λ"""
import numpy as np, matplotlib; matplotlib.use('Agg')
import matplotlib.pyplot as plt
from matplotlib.patches import FancyArrowPatch
plt.rcParams['font.family']='DejaVu Sans'

fig = plt.figure(figsize=(7.2,9.6))
gs = fig.add_gridspec(3,1,height_ratios=[1.15,1.0,1.1],hspace=0.30)

# ---------- (a) generalised double-square scheme ----------
ax=fig.add_subplot(gs[0]); ax.axis('off')
ax.set_xlim(0,10); ax.set_ylim(0,10)
box=dict(boxstyle='round,pad=0.34',fc='white',ec='0.3',lw=1.3)
P={'A':(1.6,7.6),'Ad':(1.6,2.6),'B':(8.0,7.6),'Bd':(8.0,2.6)}
ax.text(*P['A'],'A',ha='center',va='center',fontsize=14,bbox=box)
ax.text(*P['B'],'B″',ha='center',va='center',fontsize=14,bbox=box)
ax.text(*P['Ad'],'A″',ha='center',va='center',fontsize=14,bbox=box)
ax.text(*P['Bd'],'B',ha='center',va='center',fontsize=14,bbox=box)
def ar(p,q,c,lw,st='-|>'):
    ax.add_patch(FancyArrowPatch(p,q,arrowstyle=st,mutation_scale=17,
                 color=c,lw=lw,shrinkA=20,shrinkB=20))
ar(P['A'],P['B'],'C0',2.4); ar(P['Bd'],P['Ad'],'C0',2.4)
ar(P['A'],P['Ad'],'crimson',2.4); ar(P['B'],P['Bd'],'crimson',2.4)
ax.text(4.8,8.5,'input change',ha='center',fontsize=10.5,color='C0')
ax.text(4.8,1.6,'input change',ha='center',fontsize=10.5,color='C0')
ax.text(0.5,5.1,'conformational\ntransition (slow) $k$',ha='center',va='center',fontsize=10.5,color='crimson')
ax.text(9.2,5.1,'conformational\ntransition (slow) $k$',ha='center',va='center',fontsize=10.5,color='crimson')
ax.text(5.0,5.15,'A, B more stable than A\u2033, B\u2033\n$\\Rightarrow$ reversal of stability $\\Delta\\Delta G$',ha='center',va='center',
        fontsize=10,color='0.25',
        bbox=dict(boxstyle='round,pad=0.4',fc='#fff8e1',ec='0.75'))
ax.text(5.0,0.75,'Λ  =  k / ω',ha='center',fontsize=15)
ax.text(5.0,0.05,'$k$: rate of conformational transition     $\\omega$: rate of input change',ha='center',fontsize=9.5,color='0.35')
ax.set_title('(a) Square scheme and the index $\\Lambda$',fontsize=12,pad=6)

# ---------- (b) the origin: Ru binuclear complex ----------
bx=fig.add_subplot(gs[1]); bx.axis('off')
bx.set_xlim(0,10); bx.set_ylim(0,10)
b2=dict(boxstyle='round,pad=0.3',fc='#fdeaea',ec='crimson',lw=1.2)
bx.text(2.0,7.8,'Ru(III)–SO',ha='center',va='center',fontsize=11.5,bbox=b2)
bx.text(8.0,7.8,'Ru(III)–OS',ha='center',va='center',fontsize=11.5,bbox=b2)
bx.text(2.0,2.6,'Ru(II)–SO',ha='center',va='center',fontsize=11.5,bbox=b2)
bx.text(8.0,2.6,'Ru(II)–OS',ha='center',va='center',fontsize=11.5,bbox=b2)
def ar2(p,q,c,lw):
    bx.add_patch(FancyArrowPatch(p,q,arrowstyle='-|>',mutation_scale=15,
                 color=c,lw=lw,shrinkA=30,shrinkB=30))
ar2((2.0,7.8),(8.0,7.8),'crimson',2.2)
ar2((8.0,2.6),(2.0,2.6),'crimson',2.2)
ar2((2.0,7.8),(2.0,2.6),'C0',2.2)
ar2((8.0,2.6),(8.0,7.8),'C0',2.2)
bx.text(5.0,8.5,'13 s$^{-1}$\nΔG° = −36 kJ/mol',ha='center',fontsize=9,color='crimson')
bx.text(5.0,1.25,'3.8 s$^{-1}$\nΔG° = −55 kJ/mol',ha='center',fontsize=9,color='crimson')
bx.text(0.55,5.2,'+e',ha='center',fontsize=10,color='C0')
bx.text(9.45,5.2,'−e',ha='center',fontsize=10,color='C0')
bx.text(5.0,5.2,'$\\Delta\\Delta G$ = 91 kJ/mol\n$\\Lambda$ = 0.96 (100 mV s$^{-1}$)',ha='center',va='center',
        fontsize=10.5,bbox=dict(boxstyle='round,pad=0.4',fc='#fff8e1',ec='0.75'))
bx.set_title('(b) Origin: the dinuclear ruthenium complex (1991/1994)',fontsize=12,pad=6)

# ---------- (c) three regimes ----------
cx=fig.add_subplot(gs[2])
t=np.linspace(0,2*np.pi,400)
def loop(ph,amp=1.0):
    x=np.sin(t); y=np.sin(t-ph)*amp
    return x,y
for i,(ph,amp,lab,col,note) in enumerate([
        (0.06,0.012,'$\\Lambda \\ll 1$\nconformation frozen','C2','cannot follow the input'),
        (np.pi/2.6,1.0,'$\\Lambda \\approx 1$\nmolecular hysteresis','crimson','history is retained'),
        (0.06,1.0,'$\\Lambda \\gg 1$\nnegligible kinetic memory','C0','always at equilibrium')]):
    x,y=loop(ph,amp); x=x+3.2*i
    cx.plot(x,y,color=col,lw=2.6)
    cx.text(3.2*i,-1.85,lab,ha='center',fontsize=10.5,color=col)
    cx.text(3.2*i,1.72,note,ha='center',fontsize=8.8,color='0.4')
cx.axvspan(3.2-1.45,3.2+1.45,color='khaki',alpha=.3,zorder=0)
cx.set_xlim(-1.9,8.0); cx.set_ylim(-2.5,2.1)
cx.set_xticks([]); cx.set_yticks([])
cx.set_xlabel('input  $\\rightarrow$',fontsize=10); cx.set_ylabel('response  $\\rightarrow$',fontsize=10)
cx.set_title('(c) The three regimes defined by $\\Lambda$',fontsize=12,pad=6)
for sp in ['top','right']: cx.spines[sp].set_visible(False)

plt.subplots_adjust(left=0.07,right=0.975,top=0.955,bottom=0.055)
plt.savefig('fig1_principle_en.png',dpi=300)
print('ok')
```
