## Supplementary tables and simulation code for "When Does a Structural Switch Become Memory? Kinetic Assessment of Molecular Hysteresis and a Proposal for Bidirectional Measurements to Test Biological Function": fig2_en.py

```
"""Fig. 2 シトクロム c における Λ の法則"""
import numpy as np, json, matplotlib; matplotlib.use('Agg')
import matplotlib.pyplot as plt
from matplotlib.patches import FancyArrowPatch
plt.rcParams['font.family']='DejaVu Sans'
import os, sys
sys.path.insert(0, os.path.join(os.path.dirname(os.path.abspath(__file__)), '..', 'cytc'))
import cvsim
RTF=8.314*294/96485

fig=plt.figure(figsize=(7.4,8.0))
gs=fig.add_gridspec(2,2,hspace=0.42,wspace=0.32)

# ---- (a) square scheme of cytochrome c ----
ax=fig.add_subplot(gs[0,0]); ax.axis('off'); ax.set_xlim(0,10); ax.set_ylim(0,10)
bb=dict(boxstyle='round,pad=0.32',fc='#eaf2fb',ec='C0',lw=1.2)
ax.text(2.0,7.8,'Fe(III)–Met',ha='center',va='center',fontsize=11.5,bbox=bb)
ax.text(2.0,2.6,'Fe(II)–Met',ha='center',va='center',fontsize=11.5,bbox=bb)
ax.text(8.0,7.8,'Fe(III)–Lys',ha='center',va='center',fontsize=11.5,bbox=bb)
ax.text(8.0,2.6,'Fe(II)–Lys',ha='center',va='center',fontsize=11.5,bbox=bb)
def ar(p,q,c,lw):
    ax.add_patch(FancyArrowPatch(p,q,arrowstyle='-|>',mutation_scale=15,
                color=c,lw=lw,shrinkA=34,shrinkB=34))
ar((2.0,7.8),(8.0,7.8),'crimson',2.6)
ar((8.0,2.6),(2.0,2.6),'crimson',2.6)
ar((2.0,7.8),(2.0,2.6),'C0',2.2); ar((8.0,2.6),(8.0,7.8),'C0',2.2)
ax.text(5.0,8.6,'ligand exchange (fast)\n$k_f^{III} \\geq$ 300 s$^{-1}$',ha='center',fontsize=9.5,color='crimson')
ax.text(5.0,1.15,'return (slow)\n$k_b^{II}$ = 3.5-16 s$^{-1}$',ha='center',fontsize=9.5,color='crimson')
ax.text(5.0,0.55,'$\\leftarrow$ the sweep must outrun this step',ha='center',fontsize=9,color='0.35')
ax.text(0.5,5.2,'+e',ha='center',fontsize=10,color='C0')
ax.text(9.5,5.2,'−e',ha='center',fontsize=10,color='C0')
ax.text(5.0,5.2,'$E_H$ = +200 mV\n$E_L$ = $-$140 mV\n$\\Delta\\Delta G$ = 36.5 kJ/mol',ha='center',va='center',
        fontsize=10,bbox=dict(boxstyle='round,pad=0.4',fc='#fff8e1',ec='0.75'))
ax.set_title('(a) Square scheme of cytochrome $c$\n(Met80 $\\rightleftharpoons$ Lys ligand exchange)',fontsize=10)

# ---- (b) computed CV at several sweep rates ----
bx=fig.add_subplot(gs[0,1])
for v,c in [(0.05,'C2'),(0.7,'crimson'),(10.0,'C0')]:
    E,iH,iL,dt=cvsim.simulate(v,kbII=16.0,nt=60000,nx=600)
    it=iH+iL; n=len(E); q=n//4
    sl=slice(2*q,4*q)                 # 2nd cycle
    lam=16.0*RTF/v
    bx.plot(E[sl]*1000, it[sl]/abs(it.min()), color=c, lw=2.0,
            label=f'{v:g} V/s   (Λ = {lam:.2f})')
bx.axvline(-140,ls=':',c='0.5',lw=1); bx.axvline(200,ls=':',c='0.5',lw=1)
bx.text(-150,0.50,'$E_L$',fontsize=9,color='0.4'); bx.text(185,0.68,'$E_H$',fontsize=9,color='0.4')
bx.set_xlabel('potential (mV)',fontsize=9); bx.set_ylabel('current (normalized to the cathodic peak)',fontsize=9)
bx.set_title('(b) Computed voltammograms:\na Lys-side peak appears at faster sweeps',fontsize=10)
bx.legend(fontsize=9); bx.grid(alpha=.3); bx.invert_xaxis()

# ---- (c) threshold vs kbII ----
cx=fig.add_subplot(gs[1,0])
d=json.load(open(os.path.join(os.path.dirname(os.path.abspath(__file__)),'..','cytc','thresholds.json')))
kb=np.array([float(k) for k in d]); vt=np.array([d[k] for k in d])
o=np.argsort(kb); kb,vt=kb[o],vt[o]
cx.loglog(kb,vt,'o-',color='0.35',ms=6,label='simulation')
x=np.logspace(np.log10(kb.min()),np.log10(kb.max()),50)
cx.loglog(x,1.75*x*RTF,'--',c='gray',lw=1.4,label='$v_{th}$ = 1.75 $k_b^{II}$ $RT/F$')
EXP=[('K79G',3.5,0.15,0.20),('T49V/K79G',7.0,0.40,0.60),
     ('T78V/K79G',11.5,0.60,0.90),('T49V/T78V/K79G',16.0,0.90,1.10)]
for i,(n,k,lo,hi) in enumerate(EXP):
    cx.plot([k,k],[lo,hi],color='crimson',lw=4,solid_capstyle='butt',
            label='reported interval' if i==0 else None)
    cx.plot(k,np.sqrt(lo*hi),'s',color='crimson',ms=8,mec='k',mew=.8)
    cx.annotate(n,(k,np.sqrt(lo*hi)),textcoords='offset points',
                xytext=(9,-12),fontsize=7.5,color='crimson',ha='left')
mid=np.array([np.sqrt(e[2]*e[3]) for e in EXP]); kbe=np.array([e[1] for e in EXP])
slope=(kbe*mid).sum()/(kbe**2).sum()
res=((mid-slope*kbe)**2).sum(); tot=((mid-mid.mean())**2).sum()
cx.loglog(x,slope*x,'-',c='crimson',lw=1.4,alpha=.6,
          label=f'fit to measurement ($R^2$ = {1-res/tot:.3f})')
cx.set_xlabel('$k_b^{II}$, Lys $\\rightarrow$ Met rate in the divalent state (s$^{-1}$)',fontsize=9)
cx.set_ylabel('threshold sweep rate $v_{th}$ (V s$^{-1}$)',fontsize=9)
cx.set_title('(c) The threshold is proportional to $k_b^{II}$',fontsize=10)
cx.legend(fontsize=8,loc='upper left',framealpha=0.95); cx.grid(alpha=.3,which='both')

# ---- (d) Lambda_th constant ----
dx=fig.add_subplot(gs[1,1])
lam_sim=kb*RTF/vt
dx.semilogx(kb,lam_sim,'o-',color='0.35',ms=6,label='simulation')
dx.axhline(lam_sim.mean(),ls='--',c='0.5',lw=1.2)
dx.text(2.3,lam_sim.mean()+0.03,f'$\\Lambda_{{th}}$ = {lam_sim.mean():.2f} $\\pm$ {lam_sim.std():.2f}',
        fontsize=9.5,color='0.35')
lam_exp=kbe*RTF/mid
dx.semilogx(kbe,lam_exp,'s',color='crimson',ms=10,mec='k',mew=.8,label='measured')
dx.axhline(lam_exp.mean(),ls='--',c='crimson',lw=1.2)
dx.text(2.3,lam_exp.mean()-0.145,
        f'$\\Lambda_{{th}}$ = {lam_exp.mean():.3f} $\\pm$ {lam_exp.std(ddof=1):.3f} (measured)',
        fontsize=9,color="crimson")
for n,k,lo,hi in EXP:
    dx.plot([k,k],[k*RTF/hi,k*RTF/lo],color='crimson',lw=3,alpha=.4,solid_capstyle='butt')
dx.set_xlabel('$k_b^{II}$ (s$^{-1}$)',fontsize=9); dx.set_ylabel('$\\Lambda$ at the threshold',fontsize=9)
dx.set_ylim(0,0.95)
dx.set_title('(d) $\\Lambda_{th}$ is constant across variants\n($k_b^{II}$ spans a factor of 4.6)',fontsize=10)
dx.legend(fontsize=9,loc='lower right'); dx.grid(alpha=.3,which='both')

import matplotlib.ticker as mt
for a in (cx,dx):
    a.xaxis.set_major_locator(mt.LogLocator(base=10,numticks=12))
    a.xaxis.set_minor_formatter(mt.NullFormatter())
    a.tick_params(labelsize=8.5)
cx.yaxis.set_minor_formatter(mt.NullFormatter())
for a in (bx,): a.tick_params(labelsize=8.5)
plt.subplots_adjust(left=0.10,right=0.975,top=0.93,bottom=0.065)
plt.savefig('fig2_cytc_en.png',dpi=300)
print('R2 =',1-res/tot,' Lambda_exp =',lam_exp.mean(),'+-',lam_exp.std(ddof=1))
```
