## Supplementary tables and simulation code for "When Does a Structural Switch Become Memory? Kinetic Assessment of Molecular Hysteresis and a Proposal for Bidirectional Measurements to Test Biological Function": fig3_en.py

```
"""Figure 3: the molecular hysteresis diagram.

Panel (a) places nine systems on the Lambda x ddG plane; panel (b) shows the
Lambda axis alone, including systems for which ddG has not been measured.
Sources and the confidence of each entry are given in the note field of
the systems list below.
"""
import numpy as np, matplotlib; matplotlib.use('Agg')
import matplotlib.pyplot as plt
plt.rcParams['font.family']='DejaVu Sans'
RT = 8.314*303/1000.0          # kJ/mol at 30 C
RTF = 0.02525                  # RT/F (V) at 20 C
def ddG_ratio(r): return RT*np.log(r)
def ddG_dpK(d):   return 2.303*RT*d

S=[]
# name, k(s^-1), w_phys, w_lo, w_hi, ddG(kJ/mol or None), group, solid, note
S.append(dict(n='Dinuclear Ru complex\n(origin, 1991/94)', k=3.8,
   w=0.100/RTF, lo=0.005/RTF, hi=5.0/RTF, dd=91.0, g='hys', solid=True,
   note='$\\Delta G^\\circ$ from the original reports'))
S.append(dict(n='KaiB\n(KaiC-bound, 30 C)', k=0.240/3600,
   w=2*np.pi/(24*3600), lo=2*np.pi/(72*3600), hi=2*np.pi/(8*3600),
   dd=ddG_ratio(10/0.25), g='hys', solid=True, note='rates measured + Q10; ddG model dependent'))
S.append(dict(n='Lymphotactin\nXCL1', k=1.8,
   w=1.0, lo=0.1, hi=10.0, dd=11.0, g='hys', solid=False,
   note='k = 0.4+1.4 /s (308 K); ddG a lower bound'))
S.append(dict(n='Cytochrome $c$\n(electrode, threshold)', k=16.0,
   w=16.0/0.42, lo=3.5/0.42, hi=16.0/0.42, dd=36.5, g='hys', solid=True,
   note='four-variant threshold sweep rates; Lam_th = 0.42 +- 0.07'))
S.append(dict(n='Glucokinase', k=509.0,
   w=60.0, lo=1e-3, hi=3e2, dd=ddG_ratio(20), g='fast', solid=False, ext=False,
   note='k = k_ex (NMR), omega = k_cat; input consumed by the cycle, so Lam is indicative only'))
S.append(dict(n='KaiB\n(free, 30 C)', k=2.24/3600,
   w=2*np.pi/(24*3600), lo=2*np.pi/(72*3600), hi=2*np.pi/(8*3600),
   dd=ddG_ratio(10/0.25), g='fast', solid=True, note='measured + Q10'))
S.append(dict(n='Cytochrome $c$\n(respiratory chain)', k=10.0,
   w=100.0, lo=1e-3, hi=1e3, dd=ddG_dpK(14.4-8.0), g='frozen', solid=False,
   note='k estimated; ddG from a pKa difference'))

LAM=lambda s: s['k']/s['w']
COL={'hys':'crimson','fast':'C0','frozen':'C2'}
LAB={'hys':'$\\Lambda \\approx 1$: memory possible','fast':'$\\Lambda \\gg 1$: follows equilibrium',
     'frozen':'$\\Lambda \\ll 1$: conformation frozen'}

fig=plt.figure(figsize=(7.4,8.4))
gs=fig.add_gridspec(2,1,height_ratios=[1.3,1],hspace=0.30)
ax=fig.add_subplot(gs[0]); bx=fig.add_subplot(gs[1])

ax.axvspan(np.log10(0.3),np.log10(3),color='khaki',alpha=.35,zorder=0)
ax.text(0,117,'molecular hysteresis\n($\\Lambda \\approx 1$)',ha='center',va='top',fontsize=9,color='#806000')
ax.text(-3.4,117,'conformation frozen\n($\\Lambda \\ll 1$)',ha='center',va='top',fontsize=9,color='gray')
ax.text(3.2,117,'negligible kinetic\nmemory ($\\Lambda \\gg 1$)',ha='center',va='top',fontsize=9,color='gray')
seen=set()
for s in S:
    xl,xh=np.log10(s['k']/s['hi']),np.log10(s['k']/s['lo'])
    xp=np.log10(LAM(s)); c=COL[s['g']]
    ax.plot([xl,xh],[s['dd']]*2,'-',color=c,lw=3,alpha=.4,solid_capstyle='butt')
    lb=None
    ext=s.get('ext',True)
    ax.plot(xp,s['dd'],'o' if s['solid'] else 's',
            color=c if ext else 'white',ms=10,mec=c if not ext else 'k',
            mew=2.6 if not ext else 1.1,zorder=5,label=lb)
    SHORT={'Ru':'Dinuclear Ru complex','KaiB\n(KaiC-bound, 30 C)':'KaiB (bound)',
           'Lymphotactin\nXCL1':'XCL1','Cytochrome $c$\n(electrode, threshold)':'cyt $c$ (electrode)',
           'Glucokinase':'Glucokinase','KaiB\n(free, 30 C)':'KaiB (free)',
           'Cytochrome $c$\n(respiratory chain)':'cyt $c$ (resp. chain)',
           'Mad2\n(spindle checkpoint)':'Mad2'}
    OFF={'Ru':(-62,-20),'KaiB\n(KaiC-bound, 30 C)':(-58,-15),
         'Lymphotactin\nXCL1':(-6,13),'Cytochrome $c$\n(electrode, threshold)':(-16,13),
         'Glucokinase':(10,-16),'KaiB\n(free, 30 C)':(6,12),
         'Cytochrome $c$\n(respiratory chain)':(-92,14),'Mad2\n(spindle checkpoint)':(6,13)}
    key = 'Ru' if s['n'].startswith('Dinuclear Ru') else s['n']
    ax.annotate(SHORT.get(key,s['n']),(xp,s['dd']),textcoords='offset points',
                xytext=OFF.get(key,(6,9)),fontsize=9.5,color=c,fontweight='bold')
# arrow: free KaiB -> bound KaiB
a=[s for s in S if 'free' in s['n']][0]; b=[s for s in S if 'bound' in s['n']][0]
ax.annotate('',xy=(np.log10(LAM(b)),b['dd']),xytext=(np.log10(LAM(a)),a['dd']),
            arrowprops=dict(arrowstyle='-|>',color='crimson',lw=2.6,
                            connectionstyle='arc3,rad=0.45'))
ax.text(1.4,40,'binding to KaiC lowers\n$\\Lambda$ from 8.6 to 0.92',
        fontsize=9,color='crimson',ha='left')
ax.axvline(0,color='k',lw=.8,ls='--')
ax.set_xlim(-5.4,4.8); ax.set_ylim(0,118)
ax.set_xlabel('$\\log_{10}\\Lambda$  =  $\\log_{10}$ ( rate of conformational transition / rate of input change )',fontsize=9.5)
ax.set_ylabel('reversal of stability $\\Delta\\Delta G$ (kJ mol$^{-1}$)',fontsize=9.5)
ax.set_title('(a) Molecular hysteresis diagram\nbars: range of the input rate; markers: a typical input',
             fontsize=10.5)
from matplotlib.lines import Line2D
h=[Line2D([],[],ls='',marker='o',color=COL[g],ms=8,mec='k') for g in ('hys','fast','frozen')]
l=[LAB[g] for g in ('hys','fast','frozen')]
h+=[Line2D([],[],ls='',marker='o',color='gray',ms=8,mec='k'),
    Line2D([],[],ls='',marker='s',color='gray',ms=8,mec='k'),
    Line2D([],[],ls='',marker='s',color='white',ms=8,mec='gray',mew=2.6)]
l+=['circle: measured','square: includes an estimate',
    'open: input consumed by the transition\n(Lambda indicative only)']
ax.legend(h,l,fontsize=7.2,loc='upper left',bbox_to_anchor=(0.003,0.72),framealpha=.95,
          handletextpad=0.5,labelspacing=0.45); ax.grid(alpha=.25)

# --- panel b: 1-D strip, includes systems without ddG -------------------
# Systems shown only on the Lambda axis of panel (b): either ddG has not been
# measured (RfaH), or the available free-energy difference is a conformational
# equilibrium in one input state rather than an input-driven reversal (Mad2).
extra=[dict(n='RfaH (CTD)',k=1/0.30,w=0.3,lo=0.05,hi=3.0,g='fast',solid=False,ext=True,
            note='tau_ex ~ 300 ms (isolated CTD); omega from the ops pause; ddG not measured'),
       dict(n='Mad2\n(spindle checkpoint)',k=3.0e-5+5.2e-6,
            w=2*np.pi/3600,lo=2*np.pi/(6*3600),hi=2*np.pi/600,
            g='frozen',solid=True,ext=True,
            note='kf = 3.0e-5, kb = 5.2e-6 /s measured directly (30 C); '
                 'no input-driven reversal of stability measured')]
ALL=S+extra
bx.axvspan(np.log10(0.3),np.log10(3),color='khaki',alpha=.35,zorder=0)
order=sorted(ALL,key=lambda s:LAM(s))
for i,s in enumerate(order):
    y=i*1.0
    e=s.get('ext',True)
    xl,xh=np.log10(s['k']/s['hi']),np.log10(s['k']/s['lo'])
    bx.plot([xl,xh],[y]*2,'-',color=COL[s['g']],lw=2.6,alpha=.4,solid_capstyle='butt')
    bx.plot(np.log10(LAM(s)),y,'o' if s['solid'] else 's',
            color=COL[s['g']] if e else 'white',mec=COL[s['g']] if not e else 'k',
            mew=2.4 if not e else 1.0,ms=8,zorder=5)
    bx.text(-4.88,y,f"Λ = {LAM(s):.3g}",fontsize=8.6,va='center',
            color=COL[s['g']],fontweight='bold')
    bx.text(np.log10(LAM(s))+0.18,y,s['n'].replace('\n',' '),fontsize=9,
            va='center',color=COL[s['g']])
bx.axvline(0,color='k',lw=.8,ls='--')
bx.set_xlim(-5.0,4.6); bx.set_ylim(-0.7,len(order)*1.0+0.3)
bx.set_yticks([]); bx.set_xlabel('$\\log_{10}\\Lambda$')
bx.set_title('(b) The same axis separates the systems into three groups',fontsize=9.5)
bx.grid(alpha=.25,axis='x')
plt.subplots_adjust(left=0.105,right=0.985,top=0.955,bottom=0.065); plt.savefig('fig3_phase_en.png',dpi=300)

print(f'{"system":28}{"Lambda":>10}  group')
for s in sorted(ALL,key=lambda z:LAM(z)):
    print(f'{s["n"].replace(chr(10)," "):28}{LAM(s):10.3g}  {s["g"]}   {s["note"]}')
```
