## Supplementary tables and simulation code for "When Does a Structural Switch Become Memory? Kinetic Assessment of Molecular Hysteresis and a Proposal for Bidirectional Measurements to Test Biological Function": fig4_en.py

```
"""Figure 4: prediction for experiment D (print size, 7.2 in wide, two stacked panels)."""
import numpy as np, matplotlib; matplotlib.use('Agg')
import matplotlib.pyplot as plt
from scipy.signal import find_peaks
import importlib.util as iu
import os
_HERE=os.path.dirname(os.path.abspath(__file__))
spec=iu.spec_from_file_location('m', os.path.join(_HERE,'..','kaib','kaib_model.py'))
m=iu.module_from_spec(spec); spec.loader.exec_module(m)
plt.rcParams['font.family']='DejaVu Sans'
KAIA,FBYP,TREF,TFIT=1.4008,1.30,20.0,30.0
Q10gf,Q10fg=2.1,5.7
def sc(T):
    a=Q10gf**((T-TREF)/10.0); b=Q10fg**((T-TREF)/10.0)
    return dict(kgfB=m.KGF_B*a,kfgB=m.KFG_B*b,kgfF=m.KGF_F*a,kfgF=m.KFG_F*b)
p=m.base_params(KaiA=KAIA,fbyp=FBYP,**sc(TFIT))
t,y=m.simulate(p,t_end=1200,n=120001)
S,x,q=y[2],y[3],y[4]
bound=(x+q)*S; seq=m.NSEQ*q*S
msk=t>900
def pkt(sig):
    a=sig[msk].max()-sig[msk].min()
    i,_=find_peaks(sig[msk],prominence=0.25*a); return t[msk][i]
tb=pkt(bound); ts=pkt(seq); per=float(np.mean(np.diff(tb)))
lag=(ts[-1]-tb[-1]+per/2)%per-per/2
# extract one cycle
i0=np.argmin(np.abs(t-tb[-3])); i1=np.argmin(np.abs(t-(tb[-3]+per)))
tt=t[i0:i1+1]-t[i0]; B=bound[i0:i1+1]; Q=seq[i0:i1+1]
nz=lambda v:(v-v.min())/(v.max()-v.min())
Bn,Qn=nz(B),nz(Q)
area=abs(float(np.trapezoid(Qn,Bn)))

fig,(ax,bx)=plt.subplots(2,1,figsize=(7.2,7.8))
ax.plot(tt,Bn,lw=2.4,color='C0',label='(1) total KaiC-bound KaiB')
ax.plot(tt,Qn,lw=2.4,color='crimson',label='(2) sequestered KaiA (functional output)')
ax.set_xlabel('time (h)',fontsize=10); ax.set_ylabel('normalized amount',fontsize=10)
ax.set_title(f'(a) Binding and functional output are offset (30 C, period {per:.1f} h, lag {lag:+.2f} h)',fontsize=10.5)
ax.legend(fontsize=11,loc='upper center',framealpha=0.92); ax.grid(alpha=.3); ax.tick_params(labelsize=10)
td=(tt-lag)%per; Qd=nz(np.interp(td,tt,B))
ad=abs(float(np.trapezoid(Qd,Bn)))
bx.plot(Bn,Qn,lw=2.6,color='crimson',label='square scheme (molecular hysteresis)')
bx.plot([0,1],[0,1],'--',lw=1.8,color='gray',
        label='instantaneous binding (standard model): a line, area 0')
bx.plot(Bn,Qd,':',lw=2.0,color='teal',
        label=f'pure delay $\\tau$ = {lag:.2f} h: area {ad:.3f}')
for f in (0.14,0.42,0.72):
    i=int(f*len(Bn)); bx.annotate('',xy=(Bn[i+6],Qn[i+6]),xytext=(Bn[i],Qn[i]),
        arrowprops=dict(arrowstyle='-|>',color='crimson',lw=2.2))
bx.set_xlabel('(1) total KaiC-bound KaiB (normalized)',fontsize=10)
bx.set_ylabel('(2) sequestered KaiA (normalized)',fontsize=10)
bx.set_title(f'(b) The loop (area {area:.2f}) separates the model from instantaneous binding,\n'
             f'    but not from a phenomenological model with a free delay parameter',fontsize=10)
bx.legend(fontsize=10,loc='upper center',bbox_to_anchor=(0.5,-0.18),
          frameon=False,ncol=1); bx.grid(alpha=.3); bx.tick_params(labelsize=10)
bx.set_aspect('equal'); plt.tight_layout(); plt.savefig('fig4_loop_en.png',dpi=300,bbox_inches='tight')
print(f'period {per:.2f} h  lag {lag:+.2f} h ({100*lag/per:+.1f} %)  loop area {area:.3f}')
```
