## Supplementary tables and simulation code for "When Does a Structural Switch Become Memory? Kinetic Assessment of Molecular Hysteresis and a Proposal for Bidirectional Measurements to Test Biological Function": hsp33_loop.py

```
#!/usr/bin/env python3
"""Hsp33: loop area vs the period of a cyclic redox input.
Slow structural variable y (fraction monomer) relaxes toward an
input-dependent equilibrium:   dy/dt = -k (y - y_eq(x)),
x(t) = thiol oxidation state (fast slave of the applied chemistry),
cycled as a triangular wave of period T between 0 and 1.
Two choices of y_eq(x): linear, and sigmoid (steepness s)."""
import numpy as np

K = 5.2e-4          # s^-1, dissociation of the reduced dimer (Hoffmann 2004, 20 C)

def run(T, k=K, n=20000, cycles=60, shape='lin', s=8.0):
    dt = T/n; y = 0.5; xs=[]; ys=[]
    for c in range(cycles):
        for i in range(n):
            t = i*dt
            x = 2*t/T if t < T/2 else 2-2*t/T          # triangular 0..1..0
            yeq = x if shape=='lin' else 1/(1+np.exp(-s*(x-0.5)))
            y += -k*(y-yeq)*dt
            if c == cycles-1: xs.append(x); ys.append(y)
    xs=np.array(xs); ys=np.array(ys)
    return float(abs(np.trapezoid(ys, xs)))             # closed-loop area

print("Hsp33 — loop area vs cycle period")
print(f"k_relax = {K:.2e} s^-1   ->  1/k = {1/K/60:.0f} min,  2*pi/k = {2*np.pi/K/3600:.2f} h\n")
print("   period T   half-period    omega=2pi/T    omega/k    area(lin)  area(sig)")
best=(0,0)
for Thr in (0.25,0.5,1,2,3,3.36,4,6,9,14,24):
    T = Thr*3600; w = 2*np.pi/T
    a = run(T); b = run(T, shape='sig')
    if a>best[1]: best=(Thr,a)
    print(f"   {Thr:7.2f} h   {Thr*30:6.0f} min   {w:11.3e}  {w/K:8.3f}   {a:9.4f}  {b:9.4f}")
print(f"\n   maximum near T = {best[0]} h  ->  half-period = {best[0]*30:.0f} min")
print("\n   ANALYTIC CHECK (sinusoidal input, linear y_eq):")
print("     area = pi*k*omega/(k^2+omega^2), maximal at omega = k")
print(f"     omega = k  ->  T = 2*pi/k = {2*np.pi/K/3600:.2f} h, half-period"
      f" = {2*np.pi/K/7200*60:.0f} min")
print("\n   NOTE: 'tau = 30 min' (the roGFP recovery time) is 1/omega, NOT T.")
print("   Confusing 1/omega with the half-period shifts the prediction ~3.4x.")
```
