## Supplementary tables and simulation code for "When Does a Structural Switch Become Memory? Kinetic Assessment of Molecular Hysteresis and a Proposal for Bidirectional Measurements to Test Biological Function": delay_comparison.py

```
"""Comparison with a pure-delay model (paper Sections 2.5, 3.8 and 4.3).

The model predicts a hysteresis loop between the total amount of KaiC-bound KaiB
and the amount of sequestered KaiA.  This script asks whether a phenomenological
model, in which the sequestration trace is simply the binding trace shifted by a
constant delay tau, gives a distinguishable loop area.

Baseline: f_byp = 1.30, A_tot = 1.4008 uM, n_seq = 8.0, 30 C.
"""
import numpy as np, importlib.util as iu
from scipy.signal import find_peaks

sp = iu.spec_from_file_location('m', 'kaib_model.py')
m = iu.module_from_spec(sp); sp.loader.exec_module(m)

Q10GF, Q10FG, TREF = 2.1, 5.7, 20.0
A_TOT, F_BYP, T_C = 1.4008, 1.30, 30.0


def scaled(T):
    a = Q10GF ** ((T - TREF) / 10.0)
    b = Q10FG ** ((T - TREF) / 10.0)
    return dict(kgfB=m.KGF_B * a, kfgB=m.KFG_B * b,
                kgfF=m.KGF_F * a, kfgF=m.KFG_F * b)


def run(t_end=1400):
    p = m.base_params(KaiA=A_TOT, fbyp=F_BYP, **scaled(T_C))
    t, y = m.simulate(p, t_end=t_end, n=t_end * 100 + 1)
    return t, y, p


def norm(v):
    return (v - v.min()) / (v.max() - v.min())


def loop_area(bx, by):
    """|closed line integral of y dx|, trapezoidal rule."""
    return abs(float(np.trapezoid(norm(by), norm(bx))))


def peaks(sig, t, msk):
    c = sig[msk].max() - sig[msk].min()
    i, _ = find_peaks(sig[msk], prominence=0.25 * c)
    return t[msk][i]


def main():
    t, y, p = run()
    S, x, q = y[2], y[3], y[4]
    bound = (x + q) * S                 # total KaiC-bound KaiB
    seq = m.NSEQ * q * S                # sequestered KaiA
    msk = t > 1000

    ph = m.phospho(y, p)
    amp = ph[msk].max() - ph[msk].min()
    i, _ = find_peaks(ph[msk], prominence=0.25 * amp)
    period = float(np.mean(np.diff(t[msk][i])))

    tb, ts = peaks(bound, t, msk), peaks(seq, t, msk)
    lag = (ts[-1] - tb[-1] + period / 2) % period - period / 2

    i0 = int(np.argmin(np.abs(t - tb[-3])))
    i1 = int(np.argmin(np.abs(t - (tb[-3] + period))))
    area_model = loop_area(bound[i0:i1 + 1], seq[i0:i1 + 1])

    print(f'period        : {period:6.2f} h')
    print(f'lag           : {lag:+6.2f} h  ({100*lag/period:.1f} % of the period)')
    print(f'model loop    : {area_model:6.3f}')

    # pure delay: sequestration = binding shifted by tau
    dt = t[1] - t[0]
    def delay_area(tau):
        sh = int(round(tau / dt))
        a = bound[i0:i1 + 1]
        b = bound[i0 - sh:i1 + 1 - sh]
        return loop_area(a, b)

    a_tau = delay_area(lag)
    print(f'pure delay    : {a_tau:6.3f}   (tau set equal to the lag, {lag:.2f} h)')
    print(f'difference    : {100*abs(a_tau-area_model)/area_model:5.1f} %')

    # shape difference at matched area
    sh = int(round(lag / dt))
    d = norm(bound[i0 - sh:i1 + 1 - sh]) - norm(seq[i0:i1 + 1])
    print(f'shape residual: RMS {np.sqrt((d**2).mean()):.3f}, max {np.abs(d).max():.3f}')


if __name__ == '__main__':
    main()
```
