## Supplementary tables and simulation code for "When Does a Structural Switch Become Memory? Kinetic Assessment of Molecular Hysteresis and a Proposal for Bidirectional Measurements to Test Biological Function": fit_baseline.py

```
"""Two-stage calibration of the baseline (paper Section 2.4).

Stage 1: with f_byp held fixed, bisect on A_tot so that the period at 30 C is 24 h.
Stage 2: scan f_byp and pick the value that brings Q10(25-35 C) closest to 1.

Reproduces the table of f_byp, A_tot and Q10 in Section 2.4.
"""
import numpy as np, importlib.util as iu
from scipy.signal import find_peaks

sp = iu.spec_from_file_location('m', 'kaib_model.py')
m = iu.module_from_spec(sp); sp.loader.exec_module(m)

Q10GF, Q10FG, TREF = 2.1, 5.7, 20.0


def scaled(T):
    a = Q10GF ** ((T - TREF) / 10.0)
    b = Q10FG ** ((T - TREF) / 10.0)
    return dict(kgfB=m.KGF_B * a, kfgB=m.KFG_B * b,
                kgfF=m.KGF_F * a, kfgF=m.KFG_F * b)


def period(A, fb, T=30.0, t_end=900):
    p = m.base_params(KaiA=A, fbyp=fb, **scaled(T))
    t, y = m.simulate(p, t_end=t_end, n=t_end * 100 + 1)
    ph = m.phospho(y, p)
    msk = t > 0.75 * t[-1]
    amp = ph[msk].max() - ph[msk].min()
    if amp < 0.02:
        return np.nan
    i, _ = find_peaks(ph[msk], prominence=0.25 * amp)
    if len(i) < 3:
        return np.nan
    return float(np.mean(np.diff(t[msk][i])))


def fit_A(fb, target=24.0, lo=0.9, hi=2.2, n=26):
    """Bisection on A_tot for a target period at 30 C."""
    # The period increases monotonically with A_tot over this range, and the
    # oscillation is lost above the upper end, so a non-finite period means the
    # trial value was too high.
    for _ in range(n):
        mid = 0.5 * (lo + hi)
        pr = period(mid, fb)
        if not np.isfinite(pr) or pr > target:
            hi = mid
        else:
            lo = mid
    return 0.5 * (lo + hi)


def main():
    print(f'{"f_byp":>7}{"A_tot/uM":>10}{"25 C":>8}{"30 C":>8}{"35 C":>8}{"Q10":>9}')
    best = None
    for fb in (0.60, 1.00, 1.20, 1.25, 1.30, 1.35, 1.40, 1.60, 1.80, 2.00):
        A = fit_A(fb)
        p25, p30, p35 = period(A, fb, 25.0), period(A, fb, 30.0), period(A, fb, 35.0)
        if not (np.isfinite(p25) and np.isfinite(p35)):
            print(f'{fb:7.2f}{A:10.4f}   no oscillation at one of the temperatures')
            continue
        q = p25 / p35
        print(f'{fb:7.2f}{A:10.4f}{p25:8.2f}{p30:8.2f}{p35:8.2f}{q:9.4f}')
        if best is None or abs(q - 1) < abs(best[2] - 1):
            best = (fb, A, q)
    print(f'\nadopted: f_byp={best[0]:.2f}, A_tot={best[1]:.4f}, Q10={best[2]:.4f}')


if __name__ == '__main__':
    main()
```
