## Supplementary tables and simulation code for "When Does a Structural Switch Become Memory? Kinetic Assessment of Molecular Hysteresis and a Proposal for Bidirectional Measurements to Test Biological Function": kaib_model.py

```
"""
Rust (2007) KaiABC monomer model with an explicit KaiB fold-switch square scheme.

The Rust phosphoform skeleton (U -> T -> D -> S -> U) is kept EXACTLY.
What is replaced is the assumption that KaiA sequestration is instantaneous
in the S-state KaiC.  Here an S-state KaiC monomer becomes inhibitory only
after a KaiB molecule docked on it has completed its fold switch:

    free KaiB      B_gs  <==>  B_fs       Keq_free = kgfF/kfgF = 0.25 (gs favoured)
                     |
          dock (kon) |  undock (koffgs)
                     v
    on KaiC      S.B_gs  --kgfB-->  S.B_fs      Keq_bound = kgfB/kfgB >> 1
                         <--kfgB--             ==> STABILITY REVERSAL
                                      | krel (release after dephosphorylation)
Only S.B_fs sequesters KaiA:  A_free = max(0, KaiA - 2 * q * S).

x, q are the fractions of S-state KaiC carrying docked gsKaiB / fsKaiB.
Lambda = (kgfB + kfgB) / omega,  omega = 2*pi/24 h.
Fast-switch limit (kgfB -> inf, kfgB, krel -> 0) gives q -> 1 and recovers Rust.
"""
import numpy as np
from scipy.integrate import solve_ivp
from scipy.signal import find_peaks

K0 = dict(UT=0.0, TU=0.21, TD=0.0, DT=0.0, DS=0.31, SD=0.0, SU=0.11, US=0.0)
KA = dict(UT=0.479077, TU=0.0798462, TD=0.212923, DT=0.173, DS=-0.319385,
          SD=0.505692, SU=-0.133077, US=0.0532308)
KHALF, NSEQ = 0.43, 8.0   # NSEQ re-tuned (see doc): q<1, so sequestration per
                         # S-state KaiC must be stronger than in the Rust fit
OMEGA = 2*np.pi/24.0

KGF_F, KFG_F = 0.09, 0.36     # free KaiB fold switch (measured, 20 C)
KGF_B, KFG_B = 0.09, 0.009    # on KaiC: same slow forward step, fs stabilised 10x
KON, KOFF_GS, KREL = 5.0, 0.5, 0.086
FBYP = 1.30  # kon(fs)/kon(gs): direct docking of free fsKaiB
                              # (bypasses the slow in-place fold switch)

def rates(A):
    f = A / (KHALF + A)
    return {k: K0[k] + KA[k] * f for k in K0}

def rhs(t, y, p):
    T, D, S, x, q, Bfs = y
    U   = p['Ctot'] - T - D - S
    bound = (x + q) * S                      # KaiB bound to KaiC (uM)
    Bfree = max(p['Btot'] - bound, 0.0)
    Bgs = max(Bfree - Bfs, 0.0)
    A   = max(0.0, p['KaiA'] - NSEQ * q * S)
    k   = rates(A)
    dT = k['UT']*U + k['DT']*D - (k['TU'] + k['TD'])*T
    dD = k['TD']*T + k['SD']*S - (k['DT'] + k['DS'])*D
    dS = k['US']*U + k['DS']*D - (k['SU'] + k['SD'])*S
    free = max(1.0 - x - q, 0.0)
    # dilution of the bound fractions by freshly arriving (naked) S-state KaiC
    influx = k['US']*U + k['DS']*D
    dil = influx / max(S, 1e-6)
    byp = p['fbyp']*p['kon']*Bfs*free      # free fsKaiB docks already switched
    dx = p['kon']*Bgs*free - p['koffgs']*x - p['kgfB']*x + p['kfgB']*q - dil*x
    dq = p['kgfB']*x - p['kfgB']*q - p['krel']*q + byp                - dil*q
    # free fs pool: fold switch - consumption by bypass binding + recovery by release
    dBfs = p['kgfF']*Bgs - p['kfgF']*Bfs - byp*S + p['krel']*q*S
    return [dT, dD, dS, dx, dq, dBfs]

def base_params(**kw):
    p = dict(Ctot=3.4, Btot=3.4, KaiA=1.4008, kon=KON, koffgs=KOFF_GS, krel=KREL,
             kgfB=KGF_B, kfgB=KFG_B, kgfF=KGF_F, kfgF=KFG_F, fbyp=FBYP)
    p.update(kw); return p

def simulate(p, t_end=900, n=90001, y0=None):
    if y0 is None:
        y0 = [0.,0.,0.,0.,0., p['Btot']*p['kgfF']/(p['kgfF']+p['kfgF'])]
    t = np.linspace(0, t_end, n)
    s = solve_ivp(rhs, (0,t_end), y0, t_eval=t, args=(p,), method='LSODA',
                  rtol=1e-9, atol=1e-11)
    return s.t, s.y

def phospho(y, p): return (y[0]+y[1]+y[2])/p['Ctot']

def period_amp(t, x, t_skip=500):
    m = t > t_skip
    amp = float(x[m].max()-x[m].min())
    if amp < 0.02: return np.nan, amp
    pk,_ = find_peaks(x[m], prominence=0.25*amp)
    if len(pk) < 3: return np.nan, amp
    return float(np.mean(np.diff(t[m][pk]))), amp
```
