## Supplementary tables and simulation code for "When Does a Structural Switch Become Memory? Kinetic Assessment of Molecular Hysteresis and a Proposal for Bidirectional Measurements to Test Biological Function": lambda_selfconsistent.py

```
import numpy as np, importlib.util as iu
from scipy.signal import find_peaks
sp=iu.spec_from_file_location('m','kaib_model.py')
m=iu.module_from_spec(sp); sp.loader.exec_module(m)
Q10gf,Q10fg=2.1,5.7
def run(mult,T=30.0):
    a=Q10gf**((T-20)/10); b=Q10fg**((T-20)/10)
    d=dict(kgfB=m.KGF_B*a*mult,kfgB=m.KFG_B*b*mult,kgfF=m.KGF_F*a,kfgF=m.KFG_F*b)
    p=m.base_params(KaiA=1.4008,fbyp=1.30,**d)
    t,y=m.simulate(p,t_end=1400,n=140001)
    return t,y,p
def analyze(mult):
    t,y,p=run(mult)
    S,x,q=y[2],y[3],y[4]; bound=(x+q)*S; seq=m.NSEQ*q*S
    msk=t>1000
    ph=m.phospho(y,p); aa=ph[msk].max()-ph[msk].min()
    if aa<0.02: return None
    i,_=find_peaks(ph[msk],prominence=0.25*aa)
    if len(i)<3: return None
    per=float(np.mean(np.diff(t[msk][i])))
    def pk(s):
        c=s[msk].max()-s[msk].min(); j,_=find_peaks(s[msk],prominence=0.25*c); return t[msk][j]
    tb,ts=pk(bound),pk(seq)
    if len(tb)<3 or len(ts)<3: return per,np.nan,np.nan
    lag=(ts[-1]-tb[-1]+per/2)%per-per/2
    i0=np.argmin(np.abs(t-tb[-3])); i1=np.argmin(np.abs(t-(tb[-3]+per)))
    B,Q=bound[i0:i1+1],seq[i0:i1+1]
    nz=lambda v:(v-v.min())/(v.max()-v.min())
    area=abs(float(np.trapezoid(nz(Q),nz(B))))
    return per,lag,area
d30=dict(kgfB=m.KGF_B*Q10gf,kfgB=m.KFG_B*Q10fg)
k0=d30['kgfB']+d30['kfgB']
mults=[0.10,0.25,0.50,1.00,2.00,4.00,7.00,7.5,8.0,8.5,9.0,9.5,10.0]
rows=[]
print(f'{"x":>6}{"k_sw":>9}{"period":>9}{"Lam24":>9}{"Lam_sc":>9}{"lag/h":>8}{"%":>7}{"area":>8}')
for mu in mults:
    r=analyze(mu); k=k0*mu; l24=k*24/(2*np.pi)
    if r is None:
        print(f'{mu:6.2f}{k:9.3f}  no oscillation{l24:9.3f}        -       -      -       -'); continue
    per,lag,area=r; lsc=k*per/(2*np.pi)
    rows.append((mu,k,per,l24,lsc,lag,area))
    print(f'{mu:6.2f}{k:8.3f}{per:8.2f}{l24:8.3f}{lsc:8.3f}{lag:8.2f}{100*lag/per:7.1f}{area:8.3f}')
a=np.array([r[6] for r in rows]); x24=np.array([r[3] for r in rows]); xsc=np.array([r[4] for r in rows])
ok=np.isfinite(a)
def rep(name,xx):
    from scipy.stats import pearsonr,spearmanr
    print(f'  area vs {name}: range {xx[ok].min():.3f}-{xx[ok].max():.3f}  r={pearsonr(xx[ok],a[ok])[0]:+.3f}  rho={spearmanr(xx[ok],a[ok])[0]:+.3f}')
print(f'\nloop area range: {a[ok].min():.3f}-{a[ok].max():.3f} (mean {a[ok].mean():.3f}, SD {a[ok].std(ddof=1):.3f}, spread {100*(a[ok].max()-a[ok].min())/a[ok].mean():.1f}%)')
rep('Λ24',x24); rep('Λsc',xsc)
```
