## Supplementary tables and simulation code for "When Does a Structural Switch Become Memory? Kinetic Assessment of Molecular Hysteresis and a Proposal for Bidirectional Measurements to Test Biological Function": mass_balance.py

```
"""Conserving formulation vs. an inexhaustible-reservoir approximation
(paper Section 2.4).

The published model conserves the total amount of KaiB:
    B_gs = B_tot - (x+q)C_S - B_fs .
An earlier approximation treated the free pool as a reservoir:
    B_gs = B_tot - B_fs ,
which ignores the KaiB sequestered on KaiC and omits the bypass-consumption and
release terms from dB_fs/dt.  This script runs both with identical parameters and
reports the difference in period, phase difference, loop area and Q10.

Baseline: f_byp = 1.30, A_tot = 1.4008 uM, n_seq = 8.0.
"""
import numpy as np, importlib.util as iu
from scipy.signal import find_peaks
from scipy.integrate import solve_ivp

sp = iu.spec_from_file_location('m', 'kaib_model.py')
m = iu.module_from_spec(sp); sp.loader.exec_module(m)

Q10GF, Q10FG, TREF = 2.1, 5.7, 20.0
A_TOT, F_BYP = 1.4008, 1.30


def scaled(T):
    a = Q10GF ** ((T - TREF) / 10.0)
    b = Q10FG ** ((T - TREF) / 10.0)
    return dict(kgfB=m.KGF_B * a, kfgB=m.KFG_B * b,
                kgfF=m.KGF_F * a, kfgF=m.KFG_F * b)


def rhs_reservoir(t, y, p):
    """Free pool treated as an inexhaustible reservoir (superseded version)."""
    T, D, S, x, q, Bfs = y
    U = p['Ctot'] - T - D - S
    Bgs = max(p['Btot'] - Bfs, 0.0)           # bound KaiB not subtracted
    A = max(0.0, p['KaiA'] - m.NSEQ * q * S)
    k = m.rates(A)
    dT = k['UT']*U + k['DT']*D - (k['TU'] + k['TD'])*T
    dD = k['TD']*T + k['SD']*S - (k['DT'] + k['DS'])*D
    dS = k['US']*U + k['DS']*D - (k['SU'] + k['SD'])*S
    free = max(1.0 - x - q, 0.0)
    dil = (k['US']*U + k['DS']*D) / max(S, 1e-6)
    byp = p['fbyp']*p['kon']*Bfs*free
    dx = p['kon']*Bgs*free - p['koffgs']*x - p['kgfB']*x + p['kfgB']*q - dil*x
    dq = p['kgfB']*x - p['kfgB']*q - p['krel']*q + byp - dil*q
    dBfs = p['kgfF']*Bgs - p['kfgF']*Bfs      # no bypass consumption, no release
    return [dT, dD, dS, dx, dq, dBfs]


def integrate(p, f, t_end=1400):
    y0 = [0.0, 0.0, 0.0, 0.0, 0.0,
          p['Btot'] * p['kgfF'] / (p['kgfF'] + p['kfgF'])]
    t = np.linspace(0, t_end, t_end * 100 + 1)
    s = solve_ivp(f, (0, t_end), y0, t_eval=t, args=(p,),
                  method='LSODA', rtol=1e-9, atol=1e-11)
    return s.t, s.y


def norm(v):
    return (v - v.min()) / (v.max() - v.min())


def metrics(f, T=30.0):
    p = m.base_params(KaiA=A_TOT, fbyp=F_BYP, **scaled(T))
    t, y = integrate(p, f)
    S, x, q = y[2], y[3], y[4]
    bound, seq = (x + q) * S, m.NSEQ * q * S
    msk = t > 1000
    ph = m.phospho(y, p)
    amp = ph[msk].max() - ph[msk].min()
    if amp < 0.02:
        return None
    i, _ = find_peaks(ph[msk], prominence=0.25 * amp)
    if len(i) < 3:
        return None
    per = float(np.mean(np.diff(t[msk][i])))

    def pk(sig):
        c = sig[msk].max() - sig[msk].min()
        j, _ = find_peaks(sig[msk], prominence=0.25 * c)
        return t[msk][j]

    tb, ts = pk(bound), pk(seq)
    lag = (ts[-1] - tb[-1] + per / 2) % per - per / 2
    i0 = int(np.argmin(np.abs(t - tb[-3])))
    i1 = int(np.argmin(np.abs(t - (tb[-3] + per))))
    area = abs(float(np.trapezoid(norm(seq[i0:i1+1]), norm(bound[i0:i1+1]))))
    # mass-balance residual of the conserving formulation
    resid = np.max(np.abs(bound + y[5] +
                   np.maximum(p['Btot'] - bound - y[5], 0.0) - p['Btot']))
    return per, lag, area, (float(bound[msk].min()), float(bound[msk].max())), resid


def main():
    rows = []
    for name, f in (('reservoir', rhs_reservoir), ('conserving', m.rhs)):
        per, lag, area, bmax, resid = metrics(f)
        q25 = metrics(f, 25.0)[0]
        q35 = metrics(f, 35.0)[0]
        rows.append((name, per, lag, area, q25 / q35, bmax, resid))

    hdr = f'{"":<12}{"period/h":>10}{"lag/h":>8}{"area":>8}{"Q10":>8}{"bound KaiB":>18}'
    print(hdr)
    for n, per, lag, area, q10, bmax, _ in rows:
        print(f'{n:<12}{per:10.2f}{lag:8.2f}{area:8.3f}{q10:8.3f}{100*bmax[0]/3.4:8.1f}-{100*bmax[1]/3.4:.1f} %')

    a, b = rows[0], rows[1]
    print()
    for lbl, i in (('period', 1), ('lag', 2), ('loop area', 3), ('Q10', 4)):
        print(f'  difference in {lbl:<10}: {100*abs(a[i]-b[i])/b[i]:5.2f} %')
    print(f'\nbound KaiB spans {100*b[5][0]/3.4:.0f}-{100*b[5][1]/3.4:.0f} % of the total over a cycle')
    print(f'conservation residual of the conserving run: {rows[1][6]:.1e} uM')


if __name__ == '__main__':
    main()
```
