## Supplementary tables and simulation code for "When Does a Structural Switch Become Memory? Kinetic Assessment of Molecular Hysteresis and a Proposal for Bidirectional Measurements to Test Biological Function": q10_vs_rate.py

```
import numpy as np, importlib.util as iu
from scipy.signal import find_peaks
sp=iu.spec_from_file_location('m','kaib_model.py')
m=iu.module_from_spec(sp); sp.loader.exec_module(m)
Q10gf,Q10fg=2.1,5.7
def period(mult,T):
    a=Q10gf**((T-20)/10); b=Q10fg**((T-20)/10)
    d=dict(kgfB=m.KGF_B*a*mult,kfgB=m.KFG_B*b*mult,kgfF=m.KGF_F*a,kfgF=m.KFG_F*b)
    p=m.base_params(KaiA=1.4008,fbyp=1.30,**d)
    t,y=m.simulate(p,t_end=1400,n=140001); ph=m.phospho(y,p); msk=t>1000
    aa=ph[msk].max()-ph[msk].min()
    if aa<0.02: return np.nan
    i,_=find_peaks(ph[msk],prominence=0.25*aa)
    return float(np.mean(np.diff(t[msk][i]))) if len(i)>=3 else np.nan
print(f'{"x":>6}{"25C":>8}{"30C":>8}{"35C":>8}{"Q10":>8}{"|Q10-1|":>9}')
for mu in (0.25,0.5,0.7,0.85,1.0,1.2,1.5,2.0,3.0,4.0):
    p25,p30,p35=period(mu,25.0),period(mu,30.0),period(mu,35.0)
    if not (np.isfinite(p25) and np.isfinite(p35)):
        print(f'{mu:6.2f}  no oscillation at one of the temperatures'); continue
    q=p25/p35
    print(f'{mu:6.2f}{p25:8.2f}{p30:8.2f}{p35:8.2f}{q:8.3f}{abs(q-1):9.3f}')
```
