## Supplementary tables and simulation code for "When Does a Structural Switch Become Memory? Kinetic Assessment of Molecular Hysteresis and a Proposal for Bidirectional Measurements to Test Biological Function": results_kaib.py

```
import numpy as np, importlib.util as iu
from scipy.signal import find_peaks
sp=iu.spec_from_file_location('m','kaib_model.py')
m=iu.module_from_spec(sp); sp.loader.exec_module(m)
Q10gf,Q10fg,TREF=2.1,5.7,20.0
def sc(T):
    a=Q10gf**((T-TREF)/10.0); b=Q10fg**((T-TREF)/10.0)
    return dict(kgfB=m.KGF_B*a,kfgB=m.KFG_B*b,kgfF=m.KGF_F*a,kfgF=m.KFG_F*b)
def run(A,fb,T=30.0,t_end=1100,**kw):
    p=m.base_params(KaiA=A,fbyp=fb,**{**sc(T),**kw})
    t,y=m.simulate(p,t_end=t_end,n=int(t_end*100)+1)
    return t,y,p
def period(A,fb,T=30.0,**kw):
    t,y,p=run(A,fb,T,**kw); ph=m.phospho(y,p); msk=t>0.75*t[-1]
    a=ph[msk].max()-ph[msk].min()
    if a<0.02: return np.nan
    i,_=find_peaks(ph[msk],prominence=0.25*a)
    if len(i)<3: return np.nan
    return float(np.mean(np.diff(t[msk][i])))
def fitA(fb,tgt=24.0,lo=0.9,hi=2.2):
    for _ in range(24):
        mid=(lo+hi)/2; pr=period(mid,fb)
        if not np.isfinite(pr): lo=mid; continue
        if pr<tgt: lo=mid
        else: hi=mid
    return (lo+hi)/2
FB,ATOT=1.30,1.4008
print('=== Table 5: bypass strength and the three checks ===')
print(f'{"f_byp":>6}{"A_tot":>8}{"25C":>8}{"30C":>8}{"35C":>8}{"Q10":>7}  KidA  fs-locked')
for fb in (0.6,1.0,1.30,1.6,2.0):
    A=ATOT if abs(fb-FB)<1e-9 else fitA(fb)
    ps=[period(A,fb,T) for T in (25.,30.,35.)]
    q=ps[0]/ps[2]
    # KidA: k_fg^F reduced to one third (stabilizes the fs form)
    kid=period(A,fb,30.0,kfgF=m.KFG_F*(Q10fg**1.0)/3.0)
    kidok='shorter' if np.isfinite(kid) and kid<ps[1]-0.1 else ('unchanged' if np.isfinite(kid) else 'lost')
    # fold-switch-locked: conformational transition made ten times faster
    fsl=period(A,fb,30.0,kgfB=m.KGF_B*(Q10gf**1.0)*10,kfgB=m.KFG_B*(Q10fg**1.0)*10,
               kgfF=m.KGF_F*(Q10gf**1.0)*10,kfgF=m.KFG_F*(Q10fg**1.0)*10)
    fsok='lost' if not np.isfinite(fsl) else f'{fsl:.1f}h'
    print(f'{fb:6.2f}{A:8.3f}{ps[0]:8.2f}{ps[1]:8.2f}{ps[2]:8.2f}{q:7.3f}  {kidok}  {fsok}  (KidA {kid if np.isfinite(kid) else float("nan"):.1f}h)')

print('\n=== Table 6: prediction for CypA addition ===')
print(f'{"condition":<16}{"25C":>8}{"30C":>8}{"35C":>8}{"Q10":>8}')
for f,lab in [(1.0,'no CypA      '),(2.5,'CypA x2.5    '),(5.0,'CypA x5      ')]:
    ps=[]
    for T in (25.,30.,35.):
        a,b=Q10gf**((T-20)/10),Q10fg**((T-20)/10)
        ps.append(period(ATOT,FB,T,kgfB=m.KGF_B*a*f,kfgB=m.KFG_B*b*f,
                                    kgfF=m.KGF_F*a*f,kfgF=m.KFG_F*b*f))
    print(f'{lab:<14}{ps[0]:8.2f}{ps[1]:8.2f}{ps[2]:8.2f}{ps[0]/ps[2]:8.3f}')

print('\n=== Range of Lambda over which oscillation persists ===')
w=2*np.pi/24
for mult in (0.1,0.25,0.5,1.0,2.0,4.0,7.0,10.0):
    a,b=Q10gf**1.0,Q10fg**1.0
    pr=period(ATOT,FB,30.0,kgfB=m.KGF_B*a*mult,kfgB=m.KFG_B*b*mult)
    lam=(m.KGF_B*a+m.KFG_B*b)*mult/w
    print(f'  switch rate x{mult:5.2f}  Lam(bound) = {lam:6.3f}  period {pr if np.isfinite(pr) else float("nan"):7.2f} h')

print('\n=== Experiment D: phase difference, unconverted fraction, loop area ===')
t,y,p=run(ATOT,FB,30.0)
S,x,q=y[2],y[3],y[4]; bound=(x+q)*S; seq=m.NSEQ*q*S
msk=t>800
def pk(s):
    aa=s[msk].max()-s[msk].min(); j,_=find_peaks(s[msk],prominence=0.25*aa); return t[msk][j]
ph=m.phospho(y,p); aa=ph[msk].max()-ph[msk].min()
i,_=find_peaks(ph[msk],prominence=0.25*aa); per=float(np.mean(np.diff(t[msk][i])))
tb,ts=pk(bound),pk(seq); lag=(ts[-1]-tb[-1]+per/2)%per-per/2
i0=np.argmin(np.abs(t-tb[-3])); i1=np.argmin(np.abs(t-(tb[-3]+per)))
B,Q=bound[i0:i1+1],seq[i0:i1+1]
nz=lambda v:(v-v.min())/(v.max()-v.min())
area=abs(float(np.trapezoid(nz(Q),nz(B))))
with np.errstate(invalid='ignore', divide='ignore'):
        frac=(x/np.maximum(x+q,1e-12))[i0:i1+1]
print(f'  period {per:.2f} h   lag {lag:+.2f} h ({100*lag/per:+.1f}%)   loop area {area:.3f}')
print(f'  unconverted (still gs) fraction: {100*frac.min():.0f}–{100*frac.max():.0f} %  (at the peak {100*frac.max():.0f}%)')
# delay model
td=(t[i0:i1+1]-t[i0]-lag)%per
Qd=nz(np.interp(td,t[i0:i1+1]-t[i0],B))
print(f'  pure delay tau={lag:.2f} h, loop area: {abs(float(np.trapezoid(Qd,nz(B)))):.3f}')
```
