## Supplementary tables and simulation code for "When Does a Structural Switch Become Memory? Kinetic Assessment of Molecular Hysteresis and a Proposal for Bidirectional Measurements to Test Biological Function": group_a.py

```
#!/usr/bin/env python3
"""
Group A: systems for which a timescale ratio could be computed quantitatively,
and which fell outside the competition region.

Every experimental value is a literal with its provenance in the comment
beside it, as everywhere else in this archive.  Values marked SECONDARY or
EXTRAPOLATED are flagged in the output; the paper carries the same flags.

Run from this directory:   python3 group_a.py
"""
import numpy as np

# ---------------------------------------------------------------- preQ1 ----
# Tte = Thermoanaerobacter tengcongensis, a thermophile; optimal growth ~75 C.
# k_off at 25 C from surface plasmon resonance: dissociation half-life 55 min.
#   Nucleic Acids Res. 2020, 48(14), 8146 (Wedekind group); K_D = 1.84 +- 0.08 nM
PREQ1_KOFF_25 = np.log(2) / (55 * 60)        # 2.1e-4 s^-1   MEASURED, 25 C
PREQ1_KD_SPR = 1.84e-9                       # M             MEASURED, 25 C
PREQ1_KON = PREQ1_KOFF_25 / PREQ1_KD_SPR     # 1.1e5 M^-1 s^-1
# Temperature dependence from two ITC points:
#   K_D = 7.3 +- 2.3 nM at 25 C and 430 +- 60 nM at 60 C
#   Suddala et al., Nucleic Acids Res. 2013
# van 't Hoff over those two points gives dH = -96 kJ/mol and, extrapolated,
# K_D(75 C) ~ 1.92 uM.                        EXTRAPOLATED - not measured
PREQ1_KD_75 = 1.92e-6                        # M             EXTRAPOLATED
# k_on at 75 C is not measured.  Two bounds are carried: unchanged, and x4.
PREQ1_KOFF_75 = (PREQ1_KD_75 * PREQ1_KON, PREQ1_KD_75 * PREQ1_KON * 4)
# Input timescale: intracellular metabolite variation, 2-10 min.
#                                              ESTIMATED - not measured
PREQ1_OMEGA = (1.0 / (10 * 60), 1.0 / (2 * 60))

# ----------------------------------------------------------- TPP thiM ------
# k_on = 9.26 +- 0.16 x 10^4 M^-1 s^-1 at 25 C
#   Lang, Rieder & Micura, Nucleic Acids Res. 2007, 35, 5370
THIM_KON = 9.26e4
# K_D depends strongly on Mg2+:  ~200 nM at 0.5 mM, ~9 nM at 2.5 mM
#   Kulshina et al., RNA 2010, 16, 186
# CAVEAT: K_D and k_on come from different papers and different buffers.
THIM_K = {
    "K_D 9 nM  (Mg2+ 2.5 mM)":   (9e-9 * THIM_KON, "MEASURED (mixed buffers)"),
    "K_D 200 nM (Mg2+ 0.5 mM)":  (200e-9 * THIM_KON, "MEASURED (mixed buffers)"),
    "K_D 320 nM (Lang buffer)":  (320e-9 * THIM_KON, "MEASURED (mixed buffers)"),
    "binding lifetime 71 s":     (1.0 / 71.0, "SECONDARY (Uhm 2018, citing its ref 24)"),
}
# Input timescale, MEASURED by two independent routes that agree:
#   first-order approach of the intracellular thiamine concentration to a new
#   steady state, 1.9e-4 s^-1 (tau = 88 min)
#     Biochim. Biophys. Acta 2002, thiamin transport in E. coli
#   growth dilution at a doubling time of 30-60 min, 1.9-3.9e-4 s^-1
THIM_OMEGA = (1.9e-4, 3.9e-4)

# ----------------------------------------------------------- TPP THIC ------
# Arabidopsis thaliana THIC riboswitch.  Rate-limiting step is the unfolding
# of the switch helix; optical tweezers, extrapolated to zero force,
# tau = 17.2 +- 2.6 s.    Ma et al., RNA 2021, 27(7), 771
# CAVEAT: measured at 0.5 M Mg2+ and 4.8 mM TPP, far above physiological.
THIC_K = 1.0 / 17.2
# Input: a daily rhythm.  The rhythm of the riboswitch OUTPUT is measured;
# the nuclear TDP rhythm itself is inferred, not measured.
#   Noordally et al., Commun. Biol. 2020, doi:10.1038/s42003-020-0927-z
THIC_OMEGA = {"one day (24 h)": 1.0 / (24 * 3600),
              "light period (12 h)": 1.0 / (12 * 3600),
              "light-dark transition (2 h)": 1.0 / (2 * 3600)}


def band(lo, hi):
    return f"{lo:,.0f} - {hi:,.0f}" if hi >= 10 else f"{lo:.1f} - {hi:.1f}"


print("=" * 78)
print("GROUP A - timescale ratio computed; outside the competition region")
print("=" * 78)

print("\n1. preQ1 riboswitch (T. tengcongensis), evaluated at the growth")
print("   temperature 75 C")
print(f"   k_off(25 C, measured)      = {PREQ1_KOFF_25:.2e} s^-1  (half-life 55 min)")
print(f"   k_on (25 C, = k_off/K_D)   = {PREQ1_KON:.2e} M^-1 s^-1")
print(f"   K_D(75 C, van 't Hoff)     = {PREQ1_KD_75:.2e} M        EXTRAPOLATED")
print(f"   k_off(75 C)                = {PREQ1_KOFF_75[0]:.2f} - {PREQ1_KOFF_75[1]:.2f} s^-1")
print(f"   omega (metabolite 2-10 min)= {PREQ1_OMEGA[0]:.2e} - {PREQ1_OMEGA[1]:.2e} s^-1   ESTIMATED")
r = [k / w for k in PREQ1_KOFF_75 for w in PREQ1_OMEGA]
print(f"   ratio                      = {band(min(r), max(r))}")
print("   Evaluated at 25 C instead, the ratio is 0.025 - 0.13: the verdict")
print("   reverses with temperature alone.  This is why the paper requires the")
print("   rate constant to be taken at the temperature the system works at.")
print("   NOTE: omega here is an ESTIMATE.  By the paper's own rule a system")
print("   should not be placed on an axis with an estimated input timescale;")
print("   this entry is reported as an order-of-magnitude exclusion only.")

print("\n2. TPP riboswitch thiM (E. coli), 37 C")
print(f"   omega (MEASURED, two routes) = {THIM_OMEGA[0]:.1e} - {THIM_OMEGA[1]:.1e} s^-1")
print(f"   {'k source':<28} {'k / s^-1':>10}   {'ratio at omega lo':>17} {'hi':>8}   provenance")
allr = []
for lab, (kv, prov) in THIM_K.items():
    lo, hi = kv / THIM_OMEGA[0], kv / THIM_OMEGA[1]
    allr += [lo, hi]
    print(f"   {lab:<28} {kv:10.2e}   {lo:17.1f} {hi:8.1f}   {prov}")
print(f"   ratio over all sources       = {min(allr):.1f} - {max(allr):.1f}")
print("   The lower bound is NOT far from order 1.  The paper does not claim a")
print("   sharp universal threshold, so this value is not treated as clearly")
print("   outside the competition region.")
print("   CAVEAT: a single-molecule FRET study reports a high-FRET dwell time")
print("   of about 700 ms, two orders from the 71 s lifetime.  A dwell time is")
print("   not necessarily ligand dissociation; the two are not equated here.")

print("\n3. TPP riboswitch THIC (Arabidopsis thaliana), daily input")
print(f"   k (switch helix, zero-force) = {THIC_K:.2e} s^-1   (tau = 17.2 s)")
print(f"   {'input':<30} {'omega / s^-1':>13} {'ratio':>10}")
rr = []
for lab, w in THIC_OMEGA.items():
    rr.append(THIC_K / w)
    print(f"   {lab:<30} {w:13.2e} {THIC_K/w:10.0f}")
print(f"   ratio                        = {min(rr):.0f} - {max(rr):.0f}")
print("   For the ratio to reach order 1 under a daily input the switch would")
print("   have to be about 5000-fold slower.  Equivalently, the window")
print("   1/tau_mRNA < k < omega is empty unless the mRNA half-life exceeds")
print("   one day.  This is a falsifiable prediction, not only an exclusion.")

print()
print("=" * 78)
print("A structural reason common to all three")
print("=" * 78)
print("""   In metabolite sensors the free intracellular ligand concentration far
   exceeds the dissociation constant - free ThDP in E. coli is reported at
   about 250 uM (Sci. Rep. 2013, 3, 1071) against K_D of 9-200 nM - so the
   aptamer is close to saturated at all times and the bound state does not
   cycle.  A one-way decision taken once, in a co-transcriptional window,
   is not history dependence in the sense used in this paper.

   Search rule that follows: look at homeostatic sensors rather than
   metabolite sensors.  A homeostatic sensor regulates the quantity it
   senses, so its working range overlaps the physiological range of that
   quantity.""")

print()
print("=" * 78)
print("What Group A does and does not establish")
print("=" * 78)
print("""   It does NOT establish that these systems lack hysteresis.  It records
   that, with the rate constants, temperatures, input waveforms and
   timescale definitions adopted here, the ratio lies away from order 1.
   Each value depends on those choices; the numbers alone cannot decide
   whether a loop exists.

   Group A matters because a criterion is only a criterion if it also
   excludes.  If every system fell inside the competition region, that
   would indicate an error in the calculation rather than a discovery.""")
```
