## Supplementary tables and simulation code for "When Does a Structural Switch Become Memory? Kinetic Assessment of Molecular Hysteresis and a Proposal for Bidirectional Measurements to Test Biological Function": GROUP_B.md

# Group B — systems for which no timescale ratio was computed

Group A (`group_a.py`) holds the systems for which a timescale ratio could be
computed and which fell away from order 1. Group B holds systems where the
framework's conditions of application are not met, so **no ratio was computed
at all**.

**The two groups must not be merged.** Reporting them together as "all of
these had well-separated timescales" would be false: Group B carries no
timescale verdict.

---

## B-1. FMN riboswitch *ribD* (*Bacillus subtilis*)

**Why no ratio.** The decision is transcriptional. The nascent transcript
either terminates or reads through, once, inside a co-transcriptional window.
The input does not return: there is no reverse direction along the same
coordinate on the same molecule.

The dimensionless ratio of this paper compares a structural relaxation rate
with the rate at which a **reciprocating** input changes. With a one-way
input, the denominator is not defined.

**What would make it computable.** An experiment in which the same molecule
is taken through an input cycle — for example a folded transcript held at
controlled ligand concentration and cycled — together with an observable read
on that same molecule.

**Note.** Earlier drafts of this work placed *ribD* on the axis. That was
withdrawn. Separately, an internal consistency test on the published
rate constants (`yakhnin-ribd-test.md` in the working record) was carried out
at an elongation temperature of 23 °C; both sides of that test came from the
same assay, so it is internally consistent, but it is not a physiological
temperature.

---

## B-2. Force-driven RNA hairpins

**Why no ratio.** Mechanical force is a legitimate external input, and
force-ramp experiments do produce loops in the extension–force plane. But
force is a continuous variable acting along the pulling coordinate; it does
not supply the discrete second degree of freedom that the square scheme of
this paper requires. Without that, the observed loop cannot be separated from
the ordinary rate dependence of a single barrier crossing described by
Bell–Evans kinetics.

**This entry records a withdrawal.** An earlier draft presented force-driven
hairpins as an example of molecular hysteresis. That claim was withdrawn: it
could not be distinguished from Bell–Evans rate dependence.

**What would make it computable.** A force experiment on a molecule that also
carries a second, discrete input — a bound ligand or a redox centre — so that
the stability ordering of two structural states can be reversed by something
other than the force itself.

---

## B-3. Ribozymes with several native states

**Why no ratio.** Several ribozymes populate long-lived alternative native
states, and interconversion is slow enough that the population retains its
composition for a long time. But no input is identified that rewrites the
state distribution. Without an input there is no input timescale, and the
situation is the frozen limit by construction rather than by measurement.

**What would make it computable.** Identification of a solution variable
(ligand, ion, temperature, pH) that shifts the relative stability of the
native states on an experimentally accessible timescale, plus an observable
that distinguishes them.

---

## What Group B is not

- **Not** evidence that these systems lack history dependence.
- **Not** a statement that the framework can never apply to them. Each entry
  above names what additional definition or measurement would bring it into
  scope.
- **Not** a list of failures. B-2 in particular records a claim this work
  made and then withdrew, which is part of the record.

---

## A fourth case, kept separate: cytochrome *c* oxidase

Nowak and co-workers measured a direction-dependent offset in the potential
titration of cytochrome *c* oxidase reconstituted into membranes, and showed
that a hysteresis exists in the redox-linked contribution. In the same work
they state that they cannot decide whether to attribute it to non-equilibrium
of the redox states or to the structural states not having equilibrated with
the redox states.

This is neither Group A nor Group B. It is a system where the distinction was
**attempted and reported as undecided**, and the paper uses it in Section
3-4 as the point at which the question is left open — not as a negative
example.
