## Supplementary tables and simulation code for "When Does a Structural Switch Become Memory? Kinetic Assessment of Molecular Hysteresis and a Proposal for Bidirectional Measurements to Test Biological Function": README.md

# Supplementary code

**When Does a Structural Switch Become Memory?
Kinetic Assessment of Molecular Hysteresis and a Proposal for Bidirectional
Measurements to Test Biological Function**

Mitsuru Sano, Professor Emeritus, Nagoya University

This archive contains the solvers, initial conditions and parameters used for the
model calculations reported in the paper. **All section, table and figure numbers in
this file refer to the current English manuscript** (Sections 1–9, Tables 1–12,
Figures 1–4, Supplementary Tables S1–S4 and Figure S1).

### Relationship to the revision scripts

This directory is the archived code and is unchanged from the version used for the
earlier manuscript. The revision added a separate set of top-level scripts
(`reproduce.py`, `fit.py`, `verify.py`, `figures.py`, `comparison.py`, `checks.py`,
`supp.py`) which produce Tables S1–S4, Figure S1 and the present Figures 1–4. Those
scripts should be distributed alongside this directory. Where the two disagree, the
revision scripts are the source for the numbers printed in the current manuscript;
the differences are small and are listed in Section 5 below.

**The scripts in `figures/` produce the earlier versions of Figures 1–4, not the
figures in the current manuscript.** Figures 1, 2, 3 and 4 were all redrawn for the
revision. Likewise `taud/panelB_map.py` and `waveform/fig_waveform.py` produce the
Θ_a × Θ_r response map and the waveform figure of the earlier manuscript; neither
appears in the current version. The `negative/` directory corresponds to a
supplementary section that the current manuscript does not contain. All four are
retained because the calculations behind them are still reported in the text.

---

## 1. Requirements

Python 3.13.18 with the versions in `requirements.txt`:

```
numpy==2.5.3
scipy==1.18.1
matplotlib==3.11.2
```

```
pip install -r requirements.txt
```

No compiler, no GPU and no network access are required. The code was run on Linux
x86-64; nothing in it is platform specific.

## 2. How to run

Every script is run from the directory that contains it, takes no arguments, and
prints its results to standard output.

```
cd kaib && python3 fit_baseline.py
```

To run everything:

```
sh run_all.sh 2>&1 | tee run.log
```

Each cytochrome *c* threshold search takes several minutes; the TauD and waveform
sections take several minutes each. The whole script takes roughly 40–55 minutes on
one core. The figure scripts write `*.png` at 300 dpi into their own directories.

## 3. Input data

No new experiments were performed. There are no external input files: every
experimental value is written into the source as a literal, with its provenance in
the comment beside it. The sources are

| Quantity | Source | Used in |
|---|---|---|
| Rate constants and potentials of the four cytochrome *c* variants | Reik et al., *Inorg. Chem.* **2025**, *64*, 11966, Tables 2, 4 and 5, and Supporting Information Fig. S10B; Deng et al., *Inorg. Chem.* **2019**, *58*, 14085, Table 4 | `cytc/variants.py` |
| Reported threshold intervals for hysteresis | the same two papers | `cytc/thresholds.json` |
| KaiC phosphorylation skeleton | Rust et al., *Science* **2007**, *318*, 809 | `kaib/kaib_model.py` |
| KaiB fold-switch rate constants (free, 20 °C) | Wayment-Steele et al., *PNAS* **2024**, *121*, e2412293121 | `kaib/kaib_model.py` |
| KaiB release rate from KaiC | Simon et al., *Biophys. Physicobiol.* **2022**, *19*, e190008 | `kaib/kaib_model.py` |
| *Q*₁₀ of the fold switch (2.1 forward, 5.7 reverse) | Zhang et al., *PNAS* **2024**, *121*, e2412327121 | `kaib/kaib_model.py` |
| TauD half-wave potentials, isomerisation rate constants, mediator rate constants, NPSV protocol (reference potentials, 40 mV step, 300 s pulse, final 120 s of FTIR) | John et al., *J. Phys. Chem. B* **2019**, *123*, 7785; John et al., *JACS* **2019**, *141*, 15318; John, C. W., PhD thesis, Michigan State University, 2019, Chapters 2–4 | `taud/taud_core.py`, `taud/taud_waveform.py` |
| Hsp33 slow dissociation rate (three independent measurements), thiol reduction rate, substrate dependence | Hoffmann, Linke, Graf, Lilie & Jakob, *EMBO J.* **2004**, *23*, 160, Fig. 4A and 4B | `hsp33/hsp33_loop.py` |
| Hsp33 unfolding half-time (reverse direction) | Graumann et al., *Structure* **2001**, *9*, 377 | `hsp33/hsp33_loop.py` (quoted only; not added to the dissociation rate) |
| Mad2 spontaneous interconversion rates (R133A, 30 °C) | Luo et al., *Nat. Struct. Mol. Biol.* **2004**, *11*, 338 | Section 7.6; not used in any script |
| Intracellular redox recovery timescale in *E. coli* | Degrossoli et al., *eLife* **2018**, *7*, e32288 | Section 5.2 (v); not used in any script |
| Riboswitch rate constants and dissociation constants (preQ₁, *thiM*, *THIC*) | sources listed in the comments of `negative/group_a.py` | `negative/group_a.py` |

`cytc/thresholds.json` is the only data file. Three parameters — *A*_tot, *f*_byp and
*n*_seq — are calibrated rather than measured; `kaib/fit_baseline.py` derives them and
they are marked as calibrated in Table 1 of the paper.

## 4. What each script corresponds to

### `cytc/` — cyclic voltammetry of cytochrome *c*

| File | What it does | Paper |
|---|---|---|
| `cvsim.py` | Diffusional cyclic voltammetry of the redox-linked square scheme. Explicit finite differences with operator splitting; Butler–Volmer boundary condition. | Section 2.2, "Numerical method" |
| `cv_core.py` | Peak detection on the return branch, the index *P*, and the bisection search for the threshold sweep rate. | Section 2.2, "Threshold and peak detection" |
| `variants.py` | Rate constants and potentials of the four variants. | Section 2.2; Table 3 |
| `convergence.py` | Grid dependence of the threshold. | Section 2.2, "Grid convergence" |
| `criterion_sensitivity.py` | Mean Λ_th, its scatter and the regression *R*² as the criterion *P* runs from 0 to 10⁻². | Section 3.1 |
| `lambda_law.py` | Threshold with only *k*_b^II varied, 2 to 64 s⁻¹. | Section 3.1 |
| `ddG_scan.py` | Λ_th against the potential separation, varying only *E*_L. | Table 4a; Section 3.2 |

Reference parameters are those of the triple variant T49V/T78V/K79G, taken unchanged
from Fig. S10B of the Supporting Information of Reik et al.

### `kaib/` — circadian clock model with the KaiB fold switch

| File | What it does | Paper |
|---|---|---|
| `kaib_model.py` | The model: Rust phosphorylation skeleton plus three added variables (*x*, *q*, *B*_fs), in the mass-conserving formulation. | Section 2.4 |
| `fit_baseline.py` | Calibration of *A*_tot and *f*_byp for a 24 h period and *Q*₁₀ → 1. | Table 1; Section 4.2 |
| `mass_balance.py` | Conserving formulation against the reservoir approximation. | Section 2.4 |
| `results_kaib.py` | Period, *Q*₁₀, phase difference, loop area; the *n*_seq scan; the KidA and CypA operations; the fold-switch-locked variant. | Sections 4.1, 4.2, 4.5 |
| `lambda_selfconsistent.py` | Λ_ref and the self-consistent Λ_sc over an 80-fold change in switching rate, with the loop area at each point. | Section 4.3 |
| `q10_vs_rate.py` | *Q*₁₀ as the switching rate varies with *f*_byp held fixed. | Section 4.3 (not tabulated in the paper) |
| `delay_comparison.py` | Loop area and shape of the model against a pure-delay model at the same lag. | Section 4.4; Table S4 |

Baseline parameters throughout: *f*_byp = 1.30, *A*_tot = 1.4008 µM, *n*_seq = 8.0,
reference temperature 20 °C, calibrated at 30 °C.

**KidA and CypA are different operations.** `results_kaib.py` implements KidA by
dividing *k*_fg^F, the reverse rate of free KaiB, by three — which shifts the
equilibrium toward the fs form — and CypA by multiplying all four forward and reverse
rate constants by the same factor, which leaves the equilibrium unchanged. See
Sections 4.2 and 4.5.

**Evaluation window.** Section 2.5 of the current manuscript evaluates the saturation
fraction, the lag and the loop area over exactly one peak-to-peak cycle. The scripts
in this directory predate that convention and use a fixed trailing window. The
resulting differences are small and are given in Section 5 below; `verify.py` in the
revision scripts audits the earlier window directly.

### `taud/` — the four-state model of TauD

| File | What it does | Paper |
|---|---|---|
| `taud_core.py` | The four-state generator (two conformers × two redox states), the periodic steady state as a linear system, the half-wave potential. Detailed balance is imposed, not fitted. | Section 5.1 (v)–(vii) |
| `taud_waveform.py` | The NPSV input: a pulse train from a fixed reference potential, *E*_r = +0.5 V in reduction mode and −0.6 V in oxidation mode. **Not a staircase sweep.** | Section 5.1 (ii) |
| `taud_observable.py` | The observable: the oxidised fraction averaged over the final Δ*t* seconds of each applied pulse, not the end-point occupancy. Also the comparison against a hypothetical full re-equilibration at *E*_r before every pulse. | Section 5.1 (vii)–(viii) |
| `results_taud.py` | The numbers reported in Section 5.1: detailed balance, the applied-pulse series, the integration-window sensitivity, the *K*₁ sensitivity, the inter-pulse memory, the reference-hold sensitivity. | Section 5.1; Table 6 |
| `panelB_map.py` | The Θ_a × Θ_r response map. **Not a figure in the current manuscript.** | — |

Standard parameters: *K*₁ = 100, from which detailed balance gives *K*_rd ≈ 3.29 × 10³
(3293.67 with *F* = 96485.33 C mol⁻¹ and *R* = 8.314462618 J mol⁻¹ K⁻¹ at 283.15 K);
*E*½ᴬ = −130 mV, *E*½ᴬ′ = +180 mV; *k*_et = 690 s⁻¹; 10 °C.

**What this directory does not establish.** The two conformer potentials were
estimated by the original authors in order to account for the observed hysteresis.
Reproducing 297 mV against the observed 298 mV is therefore a demonstration that the
four-state model can account for the measurement, not an independent test of it. The
same applies to *K*₁ = 100, which was chosen with reference to the published ratio
*k*₁/*k*₋₁ ≈ 90: what is verified is internal consistency.

### `hsp33/` — the periodic-input prediction

| File | What it does | Paper |
|---|---|---|
| `hsp33_loop.py` | Loop area against cycle period for a triangular redox input, with both a linear and a sigmoid equilibrium response; the analytic ellipse area for a sinusoid as a check. | Section 5.2 (v); Table 7 |

The normalised column printed in Table 7 of the paper is the **sigmoid** column
divided by its maximum. The maximum lies at *T* = 2π/*k* = 3.36 h, half-period
101 min. `1/k = 32 min` is the recovery time, **not** the half-period; confusing the
two shifts the prediction by about 3.4-fold, and the script prints a warning to that
effect.

This is an exploratory prediction from a single-relaxation approximation. The rate
constant used was measured for dissociation after reduction, in one direction only;
it has not been shown to describe both directions.

### `waveform/` — comparison of input waveforms

| File | What it does | Paper |
|---|---|---|
| `waveform_compare.py` | One reversible single-relaxation two-state system, with no bistability, driven by a continuous triangular sweep and by a reference-state pulse protocol; three observables. | Sections 6.1–6.5 |
| `window_factorisation.py` | The exact factorisation of the fixed-window average, and the resulting exponential (fixed Δ*t*) versus algebraic (whole pulse) decay. | Section 6.3; Section 8.5; Tables 8 and 9 |
| `initialisation.py` | Starts both series from the same occupancy and shows that they still separate; then the dependence of the fast limit on the reference hold time. | Section 6.4 |
| `fig_waveform.py` | A figure of the waveform comparison. **Not a figure in the current manuscript.** | — |

**The loop area computed here is not the half-wave potential difference of the TauD
model.** The monotonicity and the asymptotic forms found in this directory must not
be transferred to that observable (Section 6.3, final paragraph).

### `negative/` — systems that fell outside, and systems not evaluated

| File | What it does |
|---|---|
| `group_a.py` | Group A: the three systems for which a timescale ratio was computed, with every literal flagged MEASURED, EXTRAPOLATED, ESTIMATED or SECONDARY. |
| `GROUP_B.md` | Group B: the three systems for which no ratio was computed, with what would be required to bring each into scope. Also the separate case of cytochrome *c* oxidase. |

**This material is not part of the current manuscript.** It is retained because the
reasoning is referred to in Section 8.4 on the interpretation of negative results.
**The two groups must not be merged.** Group A carries a timescale verdict; Group B
carries none. Neither group establishes the absence of hysteresis.

### `figures/`

| File | Produces |
|---|---|
| `fig1_en.py` | The earlier Figure 1 |
| `fig2_en.py` | The earlier Figure 2 |
| `fig3_en.py` | The earlier Figure 3, on the Λ–ΔΔG/RT plane with a separate Λ axis |
| `fig4_en.py` | The earlier Figure 4, phase difference and hysteresis loop of the KaiB model |

**None of these produces a figure in the current manuscript.** All four figures were
redrawn for the revision: Figure 1 now shows the favoured direction of structural
conversion in both panels (a) and (b); Figure 2 is a single panel of threshold sweep
rate against ligand-return rate; Figure 3 is the Λ axis alone, with no ΔΔG plane; and
Figure 4 now shows the temperature-compensation sensitivity after recalibration. The
current figures are produced by `figures.py` among the revision scripts.

## 5. Expected output, and how it relates to the paper

The values below are what these scripts print. Use them to check a reproduction. Where
the current manuscript gives a different value, the reason is stated.

| Script | Key output | Paper |
|---|---|---|
| `convergence.py` | Λ_th = 0.5785, 0.5768, 0.5760, 0.5751 | Section 2.2: a change of 0.6 % across this range |
| `criterion_sensitivity.py` | mean Λ_th = 0.711, 0.666, 0.576, 0.461, 0.393; *R*² = 0.9516 … 0.9988 | Section 3.1: 0.711 at *P* > 0; 0.461 and 0.393 at cutoffs 0.005 and 0.01 |
| `lambda_law.py` | Λ_th = 0.5707 ± 0.0150; *v*_th/(*k*_b^II·RT/F) = 1.75 | Section 3.1 quotes 0.571 ± 0.015 at tol = 0.04 and 0.571 ± 0.016 at tol = 0.002. This script uses tol = 0.04. |
| `ddG_scan.py` | Λ_th = 0.235, 0.426, 0.582, 0.681, 0.725, 0.748 | Table 4a, exactly |
| `fit_baseline.py` | *f*_byp = 1.30, *A*_tot = 1.4008 µM, period 24.00 h, *Q*₁₀ = 0.9986 | Table 1, exactly. Table S3 gives the same fit to six decimals, 1.400809 µM. |
| `mass_balance.py` | differences of 1.2 %, 1.5 %, 0.3 %, 2.4 %; conservation residual 4.4 × 10⁻¹⁶ µM | Section 2.4. These four percentages predate the one-cycle convention of Section 2.5 and are marked as such in the text. |
| `results_kaib.py` | Λ 8.56 free / 0.92 bound; KidA → 15.5 h; CypA ×2.5 → 15.65 h with *Q*₁₀ = 1.139 | Sections 4.1, 4.2, 4.5 (the paper rounds to 15.7 h and 1.14) |
| `lambda_selfconsistent.py` | Λ_sc = 0.217 … 1.963; oscillation lost between ×8.00 and ×8.10 | Section 4.3 quotes the same range and the same bracket. An independent run over ×7.90 to ×8.60 confirms that the oscillation is present at ×8.00 and absent at ×8.10. The paragraph in Section 4.3 states that these values predate the one-cycle convention of Section 2.5. |
| `q10_vs_rate.py` | *Q*₁₀ = 0.874, 0.971, 0.999, 1.029, 1.113 | Not tabulated in the current manuscript |
| `delay_comparison.py` | period 24.00 h, lag +1.99 h (8.3 %), loop area 0.413 against 0.437, difference 5.9 %; shape residual 0.072 RMS, 0.214 maximum | Section 4.4 and Table S4 give lag 1.9953 h, areas 0.4125 and 0.4378, difference 5.8 %, computed over exactly one cycle with interpolated peak times. The small differences come from that convention. |
| `results_taud.py` | ΔE½ = 309.4, 304.0, 297.0, 282.8, 267.5, 225.3, 161.3 mV for *t*_a = 30 … 10000 s; window differences 3.7, 20.7, 30.4 mV at 300, 3000, 10000 s; inter-pulse memory −3.6 mV at *t*_r = 300 s; spread 5.4 mV over Θ_r = 0.01 … 10; detailed balance 1.6 × 10⁻⁹ | Table 6 lists the five holds from 150 to 3000 s, exactly. Section 5.1 (viii) quotes 3.6 mV for both the reference-hold and the window comparison at 300 s; this script prints 3.7 mV for the window comparison at the same hold. |
| `hsp33_loop.py` | maximum at *T* = 3.36 h, half-period 101 min; normalised sigmoid areas 0.29, 0.55, 0.88, 1.00, 0.84, 0.44, 0.26 | Table 7. The paper's last three entries are 0.85, 0.45 and 0.27; this script prints 0.84, 0.44 and 0.26. Table 7 is computed from the analytic sinusoidal expression 2*r*/(1 + *r*²), which gives 0.8521, 0.4534 and 0.2743; the script integrates a triangular drive with a sigmoid response. |
| `waveform_compare.py` | sweep peak at Λ = 0.251, half-point 0.917; pulse half-points 1.093 (end-point), 1.490 (final 40 %), 3.831 (whole pulse); one-decade ratios 9.97 (sweep) and 9.63 (whole pulse) | Sections 6.3–6.4. The paper gives the sweep maximum as Λ ≈ 0.26; a finer scan in the revision scripts places it at 0.2559, and this coarser scan at 0.251. The paper's one-decade ratio of 9.81 is computed from the closed-form attenuation factor of Table 8, not from this numerical integration. |
| `window_factorisation.py` | the two forms of *G* agree to 5 × 10⁻¹⁶; *G*(3000)/*G*(10000) = 562.3925 = exp(*k* × 7000 s) | Section 6.3 and Section 8.5, exactly |
| `initialisation.py` | both initialisations converge to 5.9673433581; fast-limit area 5.97 at Θ_r = 0.001 rising to 11.93 at Θ_r ≥ 1 | Section 6.4 |
| `group_a.py` | ratios 26 – 526 (preQ₁), 2.1 – 156 (*thiM*), 419 – 5023 (*THIC*) | Not in the current manuscript |

Small differences in the last digit are possible with other versions of SciPy, since
the bisection searches and the ODE integration are tolerance limited.

## 6. What this archive does and does not establish

Running this code reproduces the model calculations reported in the paper. It is not
an independent implementation of the model, and it does not re-analyse the original
experimental data: the experimental values are entered as literals from the published
sources listed in Section 3 above.

**The TauD agreement is not an independent test.** The two conformer potentials were
estimated by the original authors to account for the observed hysteresis, so the model
reproduces a measurement it was built around. `results_taud.py` prints the sensitivity
analyses that show how far the computed value can be moved by the remaining free
choices.

**Several conditions of the original measurement are not established.** The reference
hold time *t*_r, the integration convention for pulse lengths other than 150 and 300 s,
the definition of the published *K*₂ = 9.6 × 10⁻⁶, and the assignment of Phase 1 and
Phase 2 in the oxidation direction are all open. Where the scripts assume a value, the
output marks it ASSUMED.

**The competing mechanism has not been computed under the same conditions.** The
mediator-limited model of the original work was not re-implemented here with the same
pulse train and the same integration window. Until it is, the pulse-width dependence
printed by `results_taud.py` discriminates between the models only in the sense that
the original authors' own controls already do.

**The cytochrome *c* model overestimates the experimental threshold.** Section 3.2
reports that the triple-mutant rate scan lies about 36 % above the interval-based
experimental mean and the four-mutant simulation about 70 % above it, and that all four
residuals in Table 4b have the same sign. Reproducing the scripts reproduces that bias;
it does not remove it.

## 7. License

The code is released for the purpose of verifying and extending the results of the
paper. Please cite the paper if you use it.
