## Supplementary tables and simulation code for "When Does a Structural Switch Become Memory? Kinetic Assessment of Molecular Hysteresis and a Proposal for Bidirectional Measurements to Test Biological Function": run_all.sh

```
#!/bin/sh
# Runs every analysis in this archive, then regenerates the earlier figures.
#
#   sh run_all.sh 2>&1 | tee run.log
#
# Section, table and figure numbers in the comments refer to the current English
# manuscript. Each cytochrome c threshold search takes several minutes; the TauD
# and waveform sections take several minutes each. The whole script takes roughly
# 40-55 min on one core. Every script prints its results to standard output and
# reads no input files other than those in this archive.
#
# NOTE: the four scripts in figures/, taud/panelB_map.py and waveform/fig_waveform.py
# produce the figures of the EARLIER manuscript. The figures in the current version
# are produced by figures.py among the revision scripts. See README.md.
set -e
echo "===== cytochrome c ====="
cd cytc
python3 convergence.py            # Section 2.2, grid convergence
python3 criterion_sensitivity.py  # Section 3.1, prominence-cutoff sensitivity
python3 ddG_scan.py               # Table 4a; Section 3.2
python3 lambda_law.py             # Section 3.1, single-rate scan
cd ..
echo "===== KaiB model ====="
cd kaib
python3 fit_baseline.py           # Table 1; Section 4.2
python3 mass_balance.py           # Section 2.4
python3 results_kaib.py           # Sections 4.1, 4.2, 4.5
python3 lambda_selfconsistent.py  # Section 4.3
python3 q10_vs_rate.py            # Section 4.3 (not tabulated in the paper)
python3 delay_comparison.py       # Section 4.4; Table S4
cd ..
echo "===== TauD four-state model ====="
cd taud
python3 taud_core.py              # model parameters and detailed balance
python3 results_taud.py           # Section 5.1; Table 6
python3 panelB_map.py             # response map; not a figure in the current paper
cd ..
echo "===== Hsp33 ====="
cd hsp33
python3 hsp33_loop.py             # Section 5.2 (v); Table 7
cd ..
echo "===== waveform and observable ====="
cd waveform
python3 waveform_compare.py       # Sections 6.1-6.5
python3 window_factorisation.py   # Section 6.3; Section 8.5; Tables 8 and 9
python3 initialisation.py         # Section 6.4
python3 fig_waveform.py           # not a figure in the current paper
cd ..
echo "===== negative examples ====="
cd negative
python3 group_a.py                # not part of the current manuscript
cd ..
echo "===== figures of the earlier manuscript ====="
cd figures
python3 fig1_en.py                # earlier Figure 1
python3 fig2_en.py                # earlier Figure 2
python3 fig3_en.py                # earlier Figure 3
python3 fig4_en.py                # earlier Figure 4
cd ..
echo "done"
```
