## Supplementary tables and simulation code for "When Does a Structural Switch Become Memory? Kinetic Assessment of Molecular Hysteresis and a Proposal for Bidirectional Measurements to Test Biological Function": panelB_map.py

```
#!/usr/bin/env python3
"""Panel B: TauD model response map over (Theta_a, Theta_r).
This is a model response map for ONE system, not a universal phase diagram."""
import numpy as np, matplotlib; matplotlib.use("Agg")
import matplotlib.pyplot as plt
import taud_observable as m6
from taud_core import make, k_switch_geo
p = make(); KS,_,_ = k_switch_geo(p)          # 9.046e-4 s^-1

m6_orig = m6.phi_avg
def phi_fast(y0, Ea, t_a, p, Dt, n=60):       # coarser inner grid for the map
    return m6_orig(y0, Ea, t_a, p, Dt, n=n)
m6.phi_avg = phi_fast

TA = np.logspace(np.log10(11), np.log10(11000), 13)   # Theta_a 0.01 .. 10
TR = np.logspace(np.log10(11), np.log10(11000), 11)
Z = np.zeros((len(TR), len(TA)))
for i, tr in enumerate(TR):
    for j, ta in enumerate(TA):
        o = m6.npsv6(p, t_a=float(ta), t_r=float(tr), Dt=min(120., ta))['avg']
        Z[i, j] = m6.dEh(o)
print("dE_half map (mV), rows = Theta_r, cols = Theta_a")
print("        " + "".join(f"{KS*t:7.2f}" for t in TA))
for i, tr in enumerate(TR):
    print(f"  {KS*tr:5.2f} " + "".join(f"{v:7.1f}" for v in Z[i]))

fig, ax = plt.subplots(figsize=(6.6, 4.8))
X, Y = np.meshgrid(KS*TA, KS*TR)
cf = ax.contourf(X, Y, Z, levels=np.arange(140, 325, 10), cmap='viridis')
cs = ax.contour(X, Y, Z, levels=[180,220,260,280,295,305], colors='w', linewidths=.8)
ax.clabel(cs, fmt='%d', fontsize=7)
ax.set_xscale('log'); ax.set_yscale('log')
ax.set_xlabel(r'$\Theta_a = k_{relax}\,t_a$')
ax.set_ylabel(r'$\Theta_r = k_{relax}\,t_r$')
ax.plot([0.273],[0.273],'r*',ms=18, mec='k', mew=.8, zorder=5)
ax.annotate('published\n300 s / 300 s', (0.273,0.273), (0.45,0.035),
            color='w', fontsize=8,
            arrowprops=dict(arrowstyle='->', color='w'))
ax.plot(KS*TA, np.full_like(TA, 0.273), 'w--', lw=1.6)
ax.text(0.012, 0.32, 'proposed series: vary $t_a$ at fixed $t_r$',
        color='w', fontsize=8)
plt.colorbar(cf, label=r'$\Delta E_{1/2}$  (mV)')
ax.set_title('TauD four-state model: response map (not a universal phase diagram)',
             fontsize=9.5)
plt.tight_layout(); plt.savefig('panelB_taud_map.png', dpi=150)
print("\nsaved panelB_taud_map.png")
```
