## Supplementary tables and simulation code for "When Does a Structural Switch Become Memory? Kinetic Assessment of Molecular Hysteresis and a Proposal for Bidirectional Measurements to Test Biological Function": results_taud.py

```
#!/usr/bin/env python3
"""
TauD four-state model: every number reported in Section 3-1 of the paper.

Run from this directory:   python3 results_taud.py
"""
import numpy as np
from taud_core import make, Mmat, RTF, k_switch_geo
from taud_waveform import E_R_RED, E_R_OX, eq_at
import taud_observable as obs
from scipy.linalg import expm

p = make()
dE = lambda ta, tr, Dt: abs(obs.dEh(obs.npsv6(p, t_a=ta, t_r=tr, Dt=Dt)["avg"]))

print("=" * 72)
print("1. detailed balance of the four-state scheme")
print("=" * 72)
worst = 0.0
for E in np.linspace(-0.5, 0.5, 41):
    M = Mmat(E, p)
    B = M / np.max(np.abs(M))    # scale for conditioning
    B[-1, :] = 1.0               # replace one row with the normalisation
    rhs = np.zeros(4); rhs[-1] = 1.0
    ss = np.linalg.solve(B, rhs)
    bz = eq_at(E, p)
    worst = max(worst, float(np.max(np.abs(ss - bz))))
print(f"  max |steady state - Boltzmann| over -0.5..+0.5 V (41 points) = {worst:.2e}")
print("  (the four-state generator satisfies detailed balance)")

print()
print("=" * 72)
print("2. applied-pulse dependence   (t_r = 300 s; Dt per the convention below)")
print("=" * 72)
print(f"  {'t_a / s':>9} {'Theta_a':>9} {'Dt / s':>8} {'dE1/2 / mV':>12}   window")
rows = [(30., 30., "whole pulse (ASSUMED - not in the original)"),
        (150., 90., "final 90 s (reported in the original)"),
        (300., 120., "final 120 s (reported in the original)"),
        (600., 120., "final 120 s (ASSUMED)"),
        (1000., 120., "final 120 s (ASSUMED)"),
        (3000., 120., "final 120 s (ASSUMED)"),
        (10000., 120., "final 120 s (ASSUMED)")]
kg = k_switch_geo(p)[0]
for ta, Dt, note in rows:
    print(f"  {ta:9.0f} {kg*ta:9.3f} {Dt:8.0f} {dE(ta,300.,Dt):12.1f}   {note}")
print("  observed (2OG-Fe-TauD, 300 s): 298 mV")

print()
print("=" * 72)
print("3. sensitivity to the FTIR integration window")
print("=" * 72)
print(f"  {'t_a / s':>9} {'final 120 s':>12} {'whole pulse':>12} {'difference':>12}")
for ta in (300., 3000., 10000.):
    a, b = dE(ta, 300., 120.), dE(ta, 300., ta)
    print(f"  {ta:9.0f} {a:12.1f} {b:12.1f} {b-a:12.1f}")
print()
print("  150 s pulse, three conventions:")
for Dt in (90., 120., 150.):
    print(f"    Dt = {Dt:5.0f} s -> {dE(150.,300.,Dt):7.2f} mV")

print()
print("=" * 72)
print("4. sensitivity to the isomerisation equilibrium constant")
print("=" * 72)
print(f"  {'K1':>8}" + "".join(f"{t:>12}" for t in ("30 s", "300 s", "3000 s")))
for K1 in (90., 100., 330., 3300.):
    q = make(K_rd=np.exp(0.310 / RTF) / K1)
    f = lambda ta, Dt: abs(obs.dEh(obs.npsv6(q, t_a=ta, t_r=300., Dt=Dt)["avg"]))
    print(f"  {K1:8.0f}" + "".join(f"{v:12.1f}" for v in
                                  (f(30., 30.), f(300., 120.), f(3000., 120.))))
print()
print("  wider scan of K_rd at t_a = 300 s:")
for K_rd in (1., 30., 100., 1000., 3296., 1e4, 1e5):
    q = make(K_rd=K_rd)
    v = abs(obs.dEh(obs.npsv6(q, t_a=300., t_r=300., Dt=120.)["avg"]))
    print(f"    K_rd = {K_rd:10.0f}  (K1 = {np.exp(0.310/RTF)/K_rd:8.1f})  ->  {v:7.1f} mV")

print()
print("=" * 72)
print("5. inter-pulse memory  (t_a = 300 s)")
print("=" * 72)
print("  pulse train vs a hypothetical full re-equilibration at E_r before each pulse")
print(f"  {'t_r / s':>9} {'train':>9} {'full reset':>11} {'difference':>11}")
for tr in (10., 100., 300., 1000., 3000., 10000.):
    a = abs(obs.dEh(obs.npsv6(p, t_a=300., t_r=tr, Dt=120., reset=False)["avg"]))
    b = abs(obs.dEh(obs.npsv6(p, t_a=300., t_r=tr, Dt=120., reset=True)["avg"]))
    print(f"  {tr:9.0f} {a:9.1f} {b:11.1f} {a-b:11.1f}")

print()
print("=" * 72)
print("6. sensitivity to the reference hold time   (Theta_a fixed at 0.273)")
print("=" * 72)
vals = []
for Tr in (0.01, 0.1, 0.273, 1.0, 10.0):
    tr = Tr / kg
    v = dE(300., tr, 120.); vals.append(v)
    print(f"  Theta_r = {Tr:7.3f}  (t_r = {tr:9.1f} s)  ->  {v:7.1f} mV")
print(f"  spread over Theta_r = 0.01..10 : {max(vals)-min(vals):.1f} mV")
```
