## Supplementary tables and simulation code for "When Does a Structural Switch Become Memory? Kinetic Assessment of Molecular Hysteresis and a Proposal for Bidirectional Measurements to Test Biological Function": taud_core.py

```
#!/usr/bin/env python3
"""
TauD NPSV four-state square-scheme model  (v4)
===============================================
Changes from v3, all from independent re-review:
  (A) the periodic steady state is now obtained EXACTLY, as the unit
      eigenvector of the one-cycle transition matrix.  No cycle count,
      no convergence tolerance.  (v3 used 8 cycles, which is NOT
      converged at short holds: at t_hold = 10 s cycle 8 was 14 % above
      the true steady state.)
  (B) the normalising rate is now built from v1's own definition
      k_switch = k_AB + k_BA, evaluated separately in the oxidised and
      the reduced state, then combined as a geometric mean.  The
      geometric mean is a choice made for THIS model; it is not part of
      the original Lambda.
  (C) first cycle and periodic steady state are both reported, because
      the published measurement may be a first cycle.

States: y = [A_ox, A_rd, A'_ox, A'_rd]   (mole fractions, sum 1)
Detailed balance is imposed:  K_ox/K_rd = exp[(E_A - E_A')/(RT/F)]
"""
import numpy as np
from scipy.linalg import expm, eig

T   = 283.15
RTF = 8.314*T/96485.0
E_A, E_AP = -0.130, +0.180
DE = 0.040
# Isomerisation equilibrium. The thesis (Fig 3.4) defines
#   K1 = k1/k-1 = [A_ox]/[A'_ox] = 1/K_ox ,  K2 = k2/k-2 = [A'_rd]/[A_rd] = K_rd
# and reports k1 = k2 ~ 9e-4 s^-1, k-1 ~ 1e-5 s^-1 (=> K1 ~ 90), K1 >= 1e2.
# We adopt K1 = 100 exactly.  Detailed balance then gives
#   K1*K2 = exp(+F dE / RT)  ->  K_rd = K2 = exp(dE/RTF)/K1 = 3296
# which reproduces k-1 = 9e-6 s^-1, within 10 % of the reported 1e-5.
K_RD = 3296.0
# Mediated ET, pseudo-first-order: FCN 0.69 uM^-1 s^-1 x 1000 uM (Table 4.4).
# A single-rate approximation to a multi-mediator process; model only.
K_ET = 690.0
ELO, EHI = -0.40, 0.40

def make(k_ox=9e-4, k_rd=9e-4, K_rd=K_RD, E_a=E_A, E_ap=E_AP, k_et=K_ET):
    K_ox = K_rd*np.exp((E_a-E_ap)/RTF)
    return dict(E_A=E_a, E_Ap=E_ap, K_rd=K_rd, K_ox=K_ox, k_et=k_et,
                kb_ox=k_ox, kf_ox=K_ox*k_ox, kf_rd=k_rd, kb_rd=k_rd/K_rd)

def k_switch_geo(p):
    """v1 definition k_AB + k_BA, in each redox state, geometric mean."""
    k_ox = p['kf_ox'] + p['kb_ox']
    k_rd = p['kf_rd'] + p['kb_rd']
    return float(np.sqrt(k_ox*k_rd)), k_ox, k_rd

def Mmat(E, p):
    a = p['k_et']/np.sqrt(np.exp((E-p['E_A'] )/RTF))
    b = p['k_et']*np.sqrt(np.exp((E-p['E_A'] )/RTF))
    c = p['k_et']/np.sqrt(np.exp((E-p['E_Ap'])/RTF))
    d = p['k_et']*np.sqrt(np.exp((E-p['E_Ap'])/RTF))
    fo, bo, fr, br = p['kf_ox'], p['kb_ox'], p['kf_rd'], p['kb_rd']
    return np.array([[-(a+fo), b, bo, 0.],[a, -(b+fr), 0., br],
                     [fo, 0., -(bo+c), d],[0., fr, c, -(br+d)]])

def seq_E(Elo=ELO, Ehi=EHI, dE=DE):
    up = np.arange(Elo, Ehi+1e-9, dE)
    return up, up[::-1]

def cycle_map(p, t, Elo=ELO, Ehi=EHI, dE=DE):
    """4x4 matrix for one full up+down cycle, and the per-step propagators."""
    up, dn = seq_E(Elo, Ehi, dE)
    props = [(E, expm(Mmat(E, p)*t)) for E in np.concatenate([up, dn])]
    C = np.eye(4)
    for _, P in props: C = P @ C
    return C, props, up, dn

def steady(p, t, **kw):
    """EXACT periodic steady state.  C y = y with sum(y)=1 is solved as a
    linear system (replace one row of C-I by the normalisation), which is
    numerically far more robust than an eigenvector of a strongly
    contracting map."""
    C, props, up, dn = cycle_map(p, t, **kw)
    A = C - np.eye(4); A[-1, :] = 1.0
    b = np.array([0., 0., 0., 1.])
    y = np.linalg.lstsq(A, b, rcond=None)[0]
    y = np.clip(y, 0, None)
    s = y.sum()
    y = y/s if s > 0 else np.full(4, .25)
    resid = float(np.max(np.abs(C @ y - y)))
    return y, resid, props, up, dn

def branches(p, t, y0=None, **kw):
    """Run one cycle from y0 (default: exact steady state)."""
    if y0 is None: y0, _, props, up, dn = steady(p, t, **kw)
    else:          _, _, props, up, dn = steady(p, t, **kw)
    y = y0.copy(); phi = []
    for _, P in props:
        y = P @ y; y = np.clip(y, 0, None); y = y/y.sum(); phi.append(y[0]+y[2])
    n = len(up)
    return {"up": (up.copy(), np.array(phi[:n])),
            "down": (dn.copy(), np.array(phi[n:]))}

def y_fresh(p):
    K = p['K_rd']; return np.array([0., 1/(1+K), 0., K/(1+K)])

def area(o):
    Eu, pu = o["up"]; Ed, pd = o["down"]
    return float(np.trapezoid(np.abs(pu-np.interp(Eu, Ed[::-1], pd[::-1])), Eu))

def ehalf(E, phi):
    if phi.min() > .5 or phi.max() < .5: return np.nan
    i = np.argsort(phi); return float(np.interp(.5, phi[i], E[i]))

def dEh(o):
    Eu, pu = o["up"]; Ed, pd = o["down"]
    return (ehalf(Eu, pu)-ehalf(Ed, pd))*1e3

if __name__ == "__main__":
    p = make(); ks, kox, krd = k_switch_geo(p)
    print("="*76); print("TauD NPSV four-state model — v4 (exact periodic steady state)")
    print("="*76)
    print(f"RT/F {RTF*1e3:.3f} mV | E_A {E_A*1e3:.0f} | E_A' {E_AP*1e3:.0f} mV")
    print(f"K_rd {p['K_rd']:.0f} | K_ox {p['K_ox']:.4e}  (detailed balance)")
    print(f"k_switch(ox) = kf_ox+kb_ox = {kox:.4e} s^-1")
    print(f"k_switch(rd) = kf_rd+kb_rd = {krd:.4e} s^-1")
    print(f"geometric mean k_sw = {ks:.4e} s^-1   <- used for Theta")
    print("NOTE: the geometric mean is a choice made for this model;")
    print("      it is not part of the original Lambda definition.")

    print("\n(A) EXACT STEADY STATE vs CYCLE COUNT")
    print("   t_hold     cycle1     cycle8    cycle32      EXACT    resid")
    for t in (10, 30, 100, 300, 418, 1000):
        ys, r, props, up, dn = steady(p, t)
        a_ex = area(branches(p, t, ys))
        y = y_fresh(p); a = {}
        for c in range(1, 33):
            o = branches(p, t, y)
            for _, P in props: y = P @ y; y = np.clip(y,0,None); y = y/y.sum()
            if c in (1, 8, 32): a[c] = area(o)
        print(f"   {t:6d}  {a[1]:9.5f}  {a[8]:9.5f}  {a[32]:9.5f}  "
              f"{a_ex:9.5f}  {r:.1e}")

    print("\n(B) FINE GRID — exact steady state, and first cycle")
    print("     t_hold    Theta      A_ss   A_ss/max      A_c1   dE_ss(mV)")
    ths = np.unique(np.round(np.logspace(1, 5, 33)).astype(int))
    ths = np.unique(np.concatenate([ths, [300, 1000]]))
    rows = []
    for t in ths:
        ys, _, props, up, dn = steady(p, t)
        oss = branches(p, t, ys); oc1 = branches(p, t, y_fresh(p))
        rows.append((t, ks*t, area(oss), area(oc1), dEh(oss)))
    am = max(r[2] for r in rows)
    for t, th, a, a1, d in rows:
        dd = f"{d:9.1f}" if np.isfinite(d) else "      n/a"
        print(f"   {t:8d}  {th:7.3f}  {a:8.5f}  {a/am:9.4f}  {a1:8.5f} {dd}"
              + ("  <== max" if a == am else ""))
```
