## Supplementary tables and simulation code for "When Does a Structural Switch Become Memory? Kinetic Assessment of Molecular Hysteresis and a Proposal for Bidirectional Measurements to Test Biological Function": taud_observable.py

```
#!/usr/bin/env python3
"""
TauD NPSV — v6.  Adds the two corrections asked for in review:
  (1) the observable is the TIME-AVERAGED oxidised fraction over the final
      Dt seconds of each applied pulse (the FTIR integration window),
      not the end-point occupancy.  Thesis: 120 s of a 300 s pulse,
      90 s of a 150 s pulse.
  (2) inter-pulse structural memory is MEASURED, not assumed away: the
      pulse train is compared with a hypothetical experiment in which the
      conformer is fully re-equilibrated at E_r before every pulse.
Waveform as in v5 (pulse train from a fixed reference potential).
"""
import numpy as np
from scipy.linalg import expm
from taud_core import make, Mmat, RTF, k_switch_geo, ehalf
from taud_waveform import E_R_RED, E_R_OX, eq_at, DE

def phi_avg(y0, Ea, t_a, p, Dt, n=240):
    """Propagate through the pulse; return (end-point phi, mean phi over the
    final Dt s), and the final state."""
    Dt = min(Dt, t_a)
    t0 = t_a - Dt
    y = expm(Mmat(Ea, p)*t0) @ y0 if t0 > 0 else y0.copy()
    y = np.clip(y, 0, None); y /= y.sum()
    P = expm(Mmat(Ea, p)*(Dt/n))
    acc = 0.0
    for i in range(n):                       # trapezoid over the window
        w = 0.5 if i in (0,) else 1.0
        acc += w*(y[0]+y[2])
        y = P @ y; y = np.clip(y, 0, None); y /= y.sum()
    acc += 0.5*(y[0]+y[2])
    return float(y[0]+y[2]), float(acc/n), y

def train(p, Er, Eas, t_a, t_r, Dt, reset=False):
    """reset=True: force full conformational equilibrium at Er before each
    pulse (the hypothetical 'perfect reset' experiment)."""
    y = eq_at(Er, p); Pr = expm(Mmat(Er, p)*t_r)
    end, avg = [], []
    for Ea in Eas:
        if reset: y = eq_at(Er, p)
        else:
            y = Pr @ y; y = np.clip(y, 0, None); y /= y.sum()
        e, a, y = phi_avg(y, Ea, t_a, p, Dt)
        end.append(e); avg.append(a)
    return np.array(end), np.array(avg)

def npsv6(p, t_a=300., t_r=300., Dt=120., Elo=-0.40, Ehi=0.40, dE=DE, reset=False):
    Eup = np.arange(Elo, Ehi+1e-9, dE); Edn = Eup[::-1]
    eo, ao = train(p, E_R_OX,  Eup, t_a, t_r, Dt, reset)
    er, ar = train(p, E_R_RED, Edn, t_a, t_r, Dt, reset)
    return {"end": {"up": (Eup, eo), "down": (Edn, er)},
            "avg": {"up": (Eup, ao), "down": (Edn, ar)}}

def dEh(o):
    Eu,pu = o["up"]; Ed,pd = o["down"]
    return (ehalf(Eu,pu)-ehalf(Ed,pd))*1e3
def area(o):
    Eu,pu = o["up"]; Ed,pd = o["down"]
    return float(np.trapezoid(np.abs(pu-np.interp(Eu,Ed[::-1],pd[::-1])),Eu))

if __name__ == "__main__":
    p = make(); ks,_,_ = k_switch_geo(p)
    print("="*78); print("v6 — FTIR integration window, and inter-pulse memory measured")
    print("="*78)
    print(f"k_sw = {ks:.3e} /s   thermodynamic separation E_A'-E_A = 310 mV\n")

    print("(1) END-POINT vs FINAL-120 s AVERAGE   (t_r = 300 s)")
    print("      t_a   Dt      dE_end   dE_avg    diff     A_end    A_avg")
    for ta in (30,60,150,300,600,1000,3000,10000):
        Dt = 90. if ta <= 150 else 120.
        o = npsv6(p, t_a=ta, Dt=Dt)
        de, da = dEh(o["end"]), dEh(o["avg"])
        print(f"   {ta:6d} {Dt:4.0f}    {de:7.1f}  {da:7.1f}  {da-de:+6.1f}   "
              f"{area(o['end']):7.4f}  {area(o['avg']):7.4f}")
    print("\n   published protocol t_a=300 s, Dt=120 s:")
    o = npsv6(p, t_a=300., Dt=120.)
    print(f"     end-point  dE_half = {dEh(o['end']):.1f} mV")
    print(f"     120 s mean dE_half = {dEh(o['avg']):.1f} mV   <- compare with 298 mV")

    print("\n(2) INTER-PULSE STRUCTURAL MEMORY")
    print("   'train'  = the real sequence (finite t_r)")
    print("   'reset'  = conformer forced to equilibrium at Er before each pulse")
    print("      t_r   Theta_r   dE(train)  dE(reset)    diff")
    for tr in (10,30,100,300,1000,3000,10000):
        a = dEh(npsv6(p, t_a=300., t_r=tr, Dt=120.)["avg"])
        b = dEh(npsv6(p, t_a=300., t_r=tr, Dt=120., reset=True)["avg"])
        print(f"   {tr:6d}   {ks*tr:7.3f}   {a:9.1f}  {b:9.1f}  {a-b:+6.1f}")
    print("\n   -> the gap is the inter-pulse memory. It is NOT zero.")

    print("\n(3) SATURATION, stated with its condition")
    print("   tau_ET = 1/k_et = 1.0 s ;  tau_conf = 1/k_sw = 1105 s")
    print("   the plateau is approached only where  tau_ET << t_a << tau_conf")
    print("      t_a    t_a/tau_ET  t_a/tau_conf   dE_avg")
    for ta in (3,10,30,100,300,1000):
        Dt = min(120., ta)
        o = npsv6(p, t_a=ta, Dt=Dt)
        print(f"   {ta:6d}   {ta/1.0:10.0f}  {ta/1105:12.3f}  {dEh(o['avg']):7.1f}")
```
