## Supplementary tables and simulation code for "When Does a Structural Switch Become Memory? Kinetic Assessment of Molecular Hysteresis and a Proposal for Bidirectional Measurements to Test Biological Function": taud_waveform.py

```
#!/usr/bin/env python3
"""
TauD NPSV — v5.  THE INPUT WAVEFORM WAS WRONG IN v1-v4.
=========================================================
The thesis (Ch.2 Methods, Fig 2.2; Ch.3 Methods) states that NPSV is NOT a
staircase sweep.  It is a PULSE TRAIN from a fixed reference potential:

      E_r -> E_a,1 -> E_r -> E_a,2 -> E_r -> E_a,3 -> ...

  reduction mode:  E_r = +0.5 V (fully oxidised baseline), E_a stepped DOWN
  oxidation  mode:  E_r = -0.6 V (fully reduced  baseline), E_a stepped UP
  pulse duration 300 s; FTIR integrated over the final 120 s
  "Ea alternates between a constant reference, Er, and variable applied,
   Ea,i, potentials over successive cycles."           (Fig 2.2 caption)

Consequence: the oxidation/reduction difference is NOT a sweep lag.  The
baseline PREPARES a conformer (A at +0.5 V, A' at -0.6 V) and the pulse
interrogates it.  Two independent dimensionless times now matter:

      Theta_a = k * t_a    how much the conformer converts DURING the pulse
      Theta_r = k * t_r    how much it RESETS at the baseline

A large loop wants Theta_a small AND Theta_r large.  The published protocol
has t_a = t_r = 300 s, so both are 0.27 - a compromise, which is why the
authors note that 300 s gives "approximately half of the overall
reorganization amplitude".
"""
import numpy as np
from scipy.linalg import expm
from taud_core import make, Mmat, RTF, k_switch_geo, ehalf

E_R_RED, E_R_OX = +0.5, -0.6          # thesis Ch.3 Methods
DE = 0.040

def eq_at(E, p):
    rA, rP = np.exp((E-p['E_A'])/RTF), np.exp((E-p['E_Ap'])/RTF)
    w = np.array([rA, 1.0, p['K_rd']*rP, p['K_rd']]); return w/w.sum()

def pulse_train(p, Er, Eas, t_a, t_r):
    """Start at equilibrium at Er, then Er/Ea alternation. Return phi at the
    end of each Ea pulse."""
    y = eq_at(Er, p)
    Pr = expm(Mmat(Er, p)*t_r)
    phi = []
    for Ea in Eas:
        y = Pr @ y; y = np.clip(y,0,None); y/=y.sum()           # reset at Er
        y = expm(Mmat(Ea,p)*t_a) @ y; y = np.clip(y,0,None); y/=y.sum()
        phi.append(y[0]+y[2])
    return np.array(phi)

def npsv(p, t_a=300., t_r=300., Elo=-0.40, Ehi=0.40, dE=DE):
    Eup = np.arange(Elo, Ehi+1e-9, dE)          # oxidation mode: Ea upward
    Edn = Eup[::-1]                             # reduction mode: Ea downward
    phi_ox = pulse_train(p, E_R_OX,  Eup, t_a, t_r)
    phi_rd = pulse_train(p, E_R_RED, Edn, t_a, t_r)
    return {"up": (Eup, phi_ox), "down": (Edn, phi_rd)}

def area(o):
    Eu,pu = o["up"]; Ed,pd = o["down"]
    return float(np.trapezoid(np.abs(pu-np.interp(Eu,Ed[::-1],pd[::-1])),Eu))
def dEh(o):
    Eu,pu = o["up"]; Ed,pd = o["down"]
    return (ehalf(Eu,pu)-ehalf(Ed,pd))*1e3

if __name__ == "__main__":
    p = make(); ks,_,_ = k_switch_geo(p)
    print("="*74); print("v5 — correct NPSV waveform (pulse train from a fixed Er)"); print("="*74)
    print(f"Er(red) = +0.5 V, Er(ox) = -0.6 V, step 40 mV, k_sw = {ks:.3e} /s")
    print(f"thermodynamic limit  E_A' - E_A = {(p['E_Ap']-p['E_A'])*1e3:.0f} mV\n")

    o = npsv(p); print(f"published protocol  t_a = t_r = 300 s :"
                       f"  dE_half = {dEh(o):.1f} mV,  area = {area(o):.4f}")
    print(f"   observed (Table 3.1, 2OG-Fe-TauD)      :  dE_half = 298 mV\n")

    print("(A) vary the PULSE t_a, hold the reset t_r = 300 s (as published)")
    print("      t_a   Theta_a   dE_half    area")
    for ta in (10,30,60,100,300,600,1000,3000,10000):
        o = npsv(p, t_a=ta, t_r=300.)
        print(f"   {ta:6d}   {ks*ta:7.3f}  {dEh(o):8.1f}  {area(o):6.4f}")

    print("\n(B) vary the RESET t_r, hold the pulse t_a = 300 s")
    print("      t_r   Theta_r   dE_half    area")
    for tr in (10,30,100,300,600,1800,3600,10000,100000):
        o = npsv(p, t_a=300., t_r=tr)
        print(f"   {tr:6d}   {ks*tr:7.3f}  {dEh(o):8.1f}  {area(o):6.4f}")

    print("\n(C) the optimum: long reset, short pulse")
    print("        t_r      t_a   dE_half    area")
    for tr,ta in ((300,300),(1800,300),(1800,60),(1800,30),(3600,30),(10000,10)):
        o = npsv(p, t_a=ta, t_r=tr)
        print(f"   {tr:8d} {ta:8d}  {dEh(o):8.1f}  {area(o):6.4f}")
```
