## Supplementary tables and simulation code for "When Does a Structural Switch Become Memory? Kinetic Assessment of Molecular Hysteresis and a Proposal for Bidirectional Measurements to Test Biological Function": fig_waveform.py

```
#!/usr/bin/env python3
"""Waveform and observable both change the picture. Not a figure in the current manuscript."""
import numpy as np, matplotlib; matplotlib.use("Agg")
import matplotlib.pyplot as plt
from waveform_compare import sweep_loop, pulse_loop

g = np.logspace(-3, 2, 61)
A = np.array([abs(sweep_loop(x)) for x in g]); A /= A.max()
P = {}
for lab, kw in [("end", dict(obs="end")),
                ("f=1.0", dict(obs="avg", f=1.0)),
                ("f=0.4", dict(obs="avg", f=0.4))]:
    v = np.array([abs(pulse_loop(x, **kw)) for x in g]); P[lab] = v / v.max()

fig, ax = plt.subplots(figsize=(6.6, 4.6))
ax.loglog(g, A, "-", lw=2.4, color="#1f4e79", label=r"continuous sweep ($\Lambda$)")
ax.loglog(g, P["end"], "-", lw=2.0, color="#c0392b", label="pulse, end-point")
ax.loglog(g, P["f=0.4"], "--", lw=1.9, color="#e67e22", label="pulse, mean of final 40%")
ax.loglog(g, P["f=1.0"], ":", lw=2.2, color="#7d3c98", label="pulse, mean of whole pulse")
ax.axhline(0.5, ls=":", c="0.75", lw=.9)
ax.axvspan(0.9, 3.9, color="0.85", alpha=.5, zorder=0)
ax.text(1.75, 2e-3, "half-points\n0.9 - 3.9", ha="center", fontsize=8.5, color="0.35")
ax.annotate(r"$\propto 1/x$ (both)", (26, 0.030), fontsize=9, color="0.3")
ax.set_xlabel(r"dimensionless group   $\Lambda$  or  $\Theta_a$", fontsize=11)
ax.set_ylabel("normalised loop area", fontsize=11)
ax.set_title("One molecule, one rate constant: waveform AND observable both matter",
             fontsize=10)
ax.set_xlim(1e-3, 1e2); ax.set_ylim(1e-3, 1.6)
ax.legend(frameon=False, fontsize=9, loc="lower left")
ax.grid(alpha=.25, lw=.6, which="both")
fig.tight_layout(); fig.savefig("fig6_waveform.png", dpi=300)
print("wrote fig6_waveform.png")
```
