## Supplementary tables and simulation code for "When Does a Structural Switch Become Memory? Kinetic Assessment of Molecular Hysteresis and a Proposal for Bidirectional Measurements to Test Biological Function": initialisation.py

```
#!/usr/bin/env python3
"""
Section 6.4: does the fast-limit result depend on how the two
series are prepared?

The question raised in review: initial-condition independence of a stable
periodic steady state is not the same statement as "the difference between
two series prepared at different reference potentials is maintained".

The test performed here starts BOTH series from the SAME occupancy,
p_eq(0) = 0.5.  The only difference between the series is the reference
potential, X_r = -W or +W, to which the state returns after every pulse.
"""
import numpy as np
from waveform_compare import pulse_loop, peq, W

print("Theta_a = 0.001, t_r = t_a.  Absolute loop area (full separation = 12.0)")
print(f"{'cycles':>8} {'both from p_eq(0)':>19} {'each from own ref':>19} {'difference':>12}")
for nc in (1, 2, 5, 10, 20, 100, 400, 2000):
    b = abs(pulse_loop(0.001, obs="end", init="mid", tr_fac=1.0, ncyc=nc))
    r = abs(pulse_loop(0.001, obs="end", init="ref", tr_fac=1.0, ncyc=nc))
    print(f"{nc:8d} {b:19.10f} {r:19.10f} {abs(b-r):12.2e}")

print()
print("  The two series separate even when identically prepared.  What")
print("  maintains the difference is the repeated application of different")
print("  reference potentials, not the initial preparation: over N pulses the")
print("  total reference time is N*t_r, so N*Theta_r >> 1 even for Theta_r << 1.")

print()
print("But the fast-limit area DOES depend on the reference hold time.")
print(f"{'Theta_r':>9} {'area':>9} {'% of full separation':>22}")
for Tr in (0.001, 0.01, 0.1, 0.3, 1.0, 3.0, 10.0, 100.0):
    v = abs(pulse_loop(0.001, obs="end", init="ref", tr_fixed=Tr, ncyc=400))
    print(f"{Tr:9.3f} {v:9.4f} {100*v/(2*W):22.1f}")
print()
print("  With t_r scaled to t_a (Theta_r = Theta_a -> 0) the fast limit")
print("  saturates at half the full separation.  Full separation needs")
print("  Theta_r >~ 0.1.")
```
