## Supplementary tables and simulation code for "When Does a Structural Switch Become Memory? Kinetic Assessment of Molecular Hysteresis and a Proposal for Bidirectional Measurements to Test Biological Function": waveform_compare.py

```
#!/usr/bin/env python3
"""
Sections 6.1-6.5: one molecule, one rate constant, two input waveforms.

A reversible single-relaxation two-state system with NO bistability:

    dp/dt = -k [ p - p_eq(X) ],   p_eq(X) = 1/(1 + exp(-(X-X0)/Xc))

is driven in two ways and the normalised loop area is compared.

  (a) continuous triangular sweep      Lambda = k Xc / v
  (b) reference-state pulse protocol   Theta_a = k t_a
      two series started from X_r = -W and X_r = +W; after every applied
      pulse the state returns to that series' own reference potential.
      Three observables: the end-point value, and the mean over the final
      fraction f of the pulse (f = 1 is the whole pulse).

Sweep range and integration range: X in [-6 Xc, +6 Xc].
The loop area is the area between the two series' p(X_a) curves; the
return path to the reference potential is not part of the integral.

NOTE: the loop area here is NOT the half-wave potential difference of the
TauD four-state model.  The monotonicity and asymptotics found here must
not be transferred to that observable.
"""
import numpy as np

Xc, X0, W, k = 1.0, 0.0, 6.0, 1.0
peq = lambda X: 1.0 / (1.0 + np.exp(-(X - X0) / Xc))


def sweep_loop(Lam, n=4001, ncyc=400, tol=1e-13):
    """Triangular sweep at Lambda = k Xc / v, periodic steady state."""
    v = k * Xc / Lam
    Xf = np.linspace(-W, W, n)
    dt = (Xf[1] - Xf[0]) / v
    e = np.exp(-k * dt)
    pf = peq(0.5 * (Xf[:-1] + Xf[1:]))
    pb = pf[::-1]

    def leg(pe, p):
        out = np.empty(len(pe) + 1)
        out[0] = p
        for i in range(len(pe)):
            p = pe[i] + (p - pe[i]) * e
            out[i + 1] = p
        return out, p

    p, prev = peq(-W), None
    for _ in range(ncyc):
        f, p = leg(pf, p)
        b, p = leg(pb, p)
        if prev is not None and abs(p - prev) < tol:
            break
        prev = p
    return np.trapezoid(f, Xf) - np.trapezoid(b[::-1], Xf)


def pulse_loop(Th, obs="end", f=1.0, nstep=121, tr_fac=1.0,
               tr_fixed=None, init="ref", ncyc=400):
    """Reference-state pulse protocol.  init='ref' starts each series at its
    own reference equilibrium; init='mid' starts BOTH series at p_eq(0)."""
    ta = Th / k
    tr = tr_fixed if tr_fixed is not None else tr_fac * ta
    Xa = np.linspace(-W, W, nstep)
    ea, er = np.exp(-k * ta), np.exp(-k * tr)
    out = []
    for Xr in (-W, +W):
        pr = peq(Xr)
        p = pr if init == "ref" else peq(0.0)
        for _ in range(ncyc):
            br = []
            for X in Xa:
                pe = peq(X)
                d0 = p - pe
                pend = pe + d0 * ea
                if obs == "end" or Th * f < 1e-12:
                    br.append(pend)
                else:
                    g = (np.exp(-(1 - f) * Th) - np.exp(-Th)) / (f * Th)
                    br.append(pe + d0 * g)
                p = pr + (pend - pr) * er     # the STATE always evolves from the end value
            br = np.array(br)
        out.append(br)
    return np.trapezoid(out[0], Xa) - np.trapezoid(out[1], Xa)


def half_point(x, y, start=0):
    y = np.asarray(y)
    i = [j for j in range(start, len(y)) if y[j] < 0.5][0]
    x1, x2, y1, y2 = x[i - 1], x[i], y[i - 1], y[i]
    return 10 ** (np.log10(x1) + (0.5 - y1) / (y2 - y1)
                  * (np.log10(x2) - np.log10(x1)))


if __name__ == "__main__":
    g = np.logspace(-3, 2, 26)
    A = np.array([abs(sweep_loop(x)) for x in g]); A /= A.max()
    cols = {"end": dict(obs="end"),
            "mean f=1.0": dict(obs="avg", f=1.0),
            "mean f=0.4": dict(obs="avg", f=0.4)}
    P = {}
    for lab, kw in cols.items():
        v = np.array([abs(pulse_loop(x, **kw)) for x in g]); P[lab] = v / v.max()

    print("normalised loop area")
    print(f"{'x':>9} {'sweep':>9}" + "".join(f"{c:>12}" for c in P))
    for i, x in enumerate(g):
        print(f"{x:9.4f} {A[i]:9.5f}" + "".join(f"{P[c][i]:12.5f}" for c in P))

    ip = int(np.argmax(A))
    print(f"\nsweep: peak at Lambda = {g[ip]:.3f}; "
          f"half-point (slow side) = {half_point(g, A, ip):.3f}")
    for c in P:
        print(f"pulse, {c:11s}: half-point Theta_a = {half_point(g, P[c]):.3f}")

    print("\nslow-limit decay law (one decade in x, 3.98 -> 39.8):")
    i1, i2 = int(np.argmin(abs(g - 3.98))), int(np.argmin(abs(g - 39.8)))
    print(f"  sweep        {A[i1]:.3e} -> {A[i2]:.3e}   ratio {A[i1]/A[i2]:.3g}")
    for c in P:
        r = P[c][i1] / max(P[c][i2], 1e-300)
        print(f"  {c:12s} {P[c][i1]:.3e} -> {P[c][i2]:.3e}   ratio {r:.3g}")
    print("  (algebraic 1/x -> ratio 10;  exponential e^-x -> ratio ~e^35.8)")

    print("\nfast limit (x = 0.001):")
    print(f"  sweep {A[0]:.4f}" + "".join(f"   {c} {P[c][0]:.4f}" for c in P))
```
