## Supplementary tables and simulation code for "When Does a Structural Switch Become Memory? Kinetic Assessment of Molecular Hysteresis and a Proposal for Bidirectional Measurements to Test Biological Function": window_factorisation.py

```
#!/usr/bin/env python3
r"""
Sections 6.3 and 8.5: the fixed integration window.

For a single relaxation mode the deviation decays as exp(-k t).  The mean
deviation over the final Dt seconds of a pulse of length t_a is the initial
deviation times

    G = [ exp(-k(t_a - Dt)) - exp(-k t_a) ] / (k Dt)
      = exp(-k(t_a - Dt)) * [ 1 - exp(-k Dt) ] / (k Dt)
         \_ depends on t_a _/   |____ depends on Dt only ____/

so with Dt held fixed, G decays EXACTLY exponentially in t_a; averaging the
whole pulse (Dt = t_a) gives (1 - exp(-k t_a))/(k t_a) -> 1/(k t_a), algebraic.

This is a property of one relaxation mode.  It must NOT be applied directly
to the half-wave potential difference of the four-state model, which has
several relaxation processes and is a non-linear function of the occupancies.
"""
import numpy as np

k = 9.046e-4      # geometric-mean relaxation rate of the TauD model, s^-1

G1 = lambda ta, dt: (np.exp(-k * (ta - dt)) - np.exp(-k * ta)) / (k * dt)
G2 = lambda ta, dt: np.exp(-k * (ta - dt)) * (1 - np.exp(-k * dt)) / (k * dt)

print(f"k = {k:.4e} s^-1   (TauD model)")
print()
print(f"{'t_a / s':>9} {'Dt / s':>8} {'G (difference form)':>22} {'G (factorised)':>18} {'|diff|':>10}")
for ta in (120., 300., 1000., 3000., 10000.):
    dt = min(120., ta)
    a, b = G1(ta, dt), G2(ta, dt)
    print(f"{ta:9.0f} {dt:8.0f} {a:22.6e} {b:18.6e} {abs(a-b):10.1e}")

print()
print("exponential decay with Dt fixed at 120 s:")
r = np.exp(-k * (3000 - 120)) / np.exp(-k * (10000 - 120))
print(f"  G(3000)/G(10000) = {G2(3000.,120.)/G2(10000.,120.):.4f}")
print(f"  exp(k * 7000 s)  = {np.exp(k*7000):.4f}")
print(f"  difference       = {abs(G2(3000.,120.)/G2(10000.,120.) - np.exp(k*7000)):.2e}")

print()
print("whole-pulse average is algebraic:")
print(f"{'t_a / s':>9} {'G(t_a, t_a)':>14} {'1/(k t_a)':>12}")
for ta in (1000., 3000., 10000., 30000.):
    print(f"{ta:9.0f} {G1(ta,ta):14.6e} {1.0/(k*ta):12.6e}")

print()
print("effective exponent as a function of the fraction f = Dt / t_a:")
print(f"{'t_a / s':>9} {'f':>7}   decay in t_a")
for ta in (120., 300., 3000.):
    f = min(120., ta) / ta
    print(f"{ta:9.0f} {f:7.3f}   exp(-{1-f:.2f} * k t_a) / (f k t_a)")
```
