## Supplementary tables and simulation code for "When Does a Structural Switch Become Memory? Kinetic Assessment of Molecular Hysteresis and a Proposal for Bidirectional Measurements to Test Biological Function": verify.py

```
from reproduce import *
for T in (25,30,35):
 a,b=2.1**((T-20)/10),5.7**((T-20)/10)
 p=m.base_params(kgfF=.09*a,kgfB=.09*a,kfgF=.36*b,kfgB=.009*b)
 t,y=m.simulate(p,600,60001)
 print(T,'500 < t <= 600',np.mean((8*y[4]*y[2]>=1.4008)[-10000:])*100)
m.NSEQ=6
p=m.base_params(KaiA=1.1717653134752777,kgfF=.189,kgfB=.189,kfgF=2.052,kfgB=.0513)
t,y=m.simulate(p,1100,110001)
z=m.phospho(y,p)
print('n=6 at 1100 h: period and amplitude',m.period_amp(t,z,t_skip=825))
```
